# A Clostripain-Like Transpeptidase Enables Lasso Peptide Diversification and Peptide Macrocyclization

**DOI:** 10.64898/2026.12.09.772486

**Authors:** Fang Wang, Paola Andrea Palacios, Aske Merrild, Tiziana Svenningsen, Thomas Tørring

## Abstract

Post-translational modifications (PTMs) involved in biosynthesis of ribosomally synthesized and post-translationally modified peptides (RiPPs) have provided promising biocatalytic tools for peptide engineering. Herein, we characterize GelP, a clostripain-like transpeptidase from the biosynthetic gene cluster (BGC) of gelatinamin, a newly described lasso peptide, and demonstrate its catalytic versatility in lasso peptide modification, as well as peptide macrocyclization. Biochemical and activity analyses revealed that GelP exhibits good thermal stability and catalyzes both intermolecular and intramolecular transpeptidation reactions with high efficiency. These activities are enabled by a distinct substrate-binding pocket that specifically recognizes gelatinamin substrates. Notably, the substrate-binding residues are conserved in clostripain-like transpeptidases encoded within lasso peptide BGCs from diverse bacterial species, indicating that GelP may represent a broader family of lasso peptide-modifying enzymes. Leveraging its intermolecular transpeptidation activity, we demonstrated that GelP can incorporate a variety of amino acids, including non-proteinogenic amino acids, into gelatinamin, thereby expanding its structural diversity. Furthermore, GelP catalyzes both side-chain-to-tail and head-to-tail macrocyclization of linear peptides through intramolecular transpeptidation. It exhibits tolerance toward diverse linear peptide substrates containing a C-terminal Lys/Arg-Gly recognition motif, enabling the generation of macrocycles with different ring sizes. These findings establish GelP as an enzymatic platform for the generation of not only structurally diverse lasso peptide derivatives, but also macrocyclic peptides in general.

## Introduction

Ribosomally synthesized and post-translationally modified peptides (RiPPs) represent a large developing family of natural products that are synthesized through enzyme-catalyzed post-translational modifications (PTMs) of precursor peptides to produce biologically active peptides ^[1-2]^. The wide variety of PTMs endows RiPPs with remarkable structural complexity and functional diversity. This also represents an opportunity for developing new biocatalysts to support the development and production of the increasing number of peptide therapeutics entering clinical trials and, eventually, the market. This increase has largely been driven by peptide macrocycles and GLP-1-inspired compounds. The shared features of these compounds include extensive chemical modification and the incorporation of non-proteinogenic amino acids, which enhance proteolytic stability and increase binding affinity by rigidifying the peptide conformational flexibility. This directly mirrors the strategies employed by nature in the biosynthesis of RiPPs and therefore points to an untapped potential for biocatalysts encoded within RiPP biosynthetic gene clusters (BGCs). This potential has already been exemplified in recent publications, including the identification of enzyme PesC from the nitrilobacillins BGC, which converts the C-terminal carboxyl group to a nitrile ^[3]^, and the geranylation enzyme NdnP ^[4]^.

We previously reported a triculamin-like lasso peptide, gelatinamin A, which exhibits a similar chemical structure and bioactivity to lariocidin, a ribosome-targeting antibiotic^[5-8]^. The gelatinamin biosynthetic gene cluster (BGC) from *Brevibacillus gelatini* contains all the essential elements required for the biosynthesis of the mature lasso peptide (Figure 1a). Interestingly, gelatinamin is characterized by an additional isopeptide bond formed between the C-terminal carboxyl group of Lys/Arg and the side chain of Lys2, resulting in a double-cyclized structure completely lacking termini. The second isopeptide bond is attributed to a clostripain-like transpeptidase, GelP, which catalyzes an intramolecular transpeptidation reaction that converts gelatinamin B into gelatinamin A (Figure 1b).

**Figure 1.**
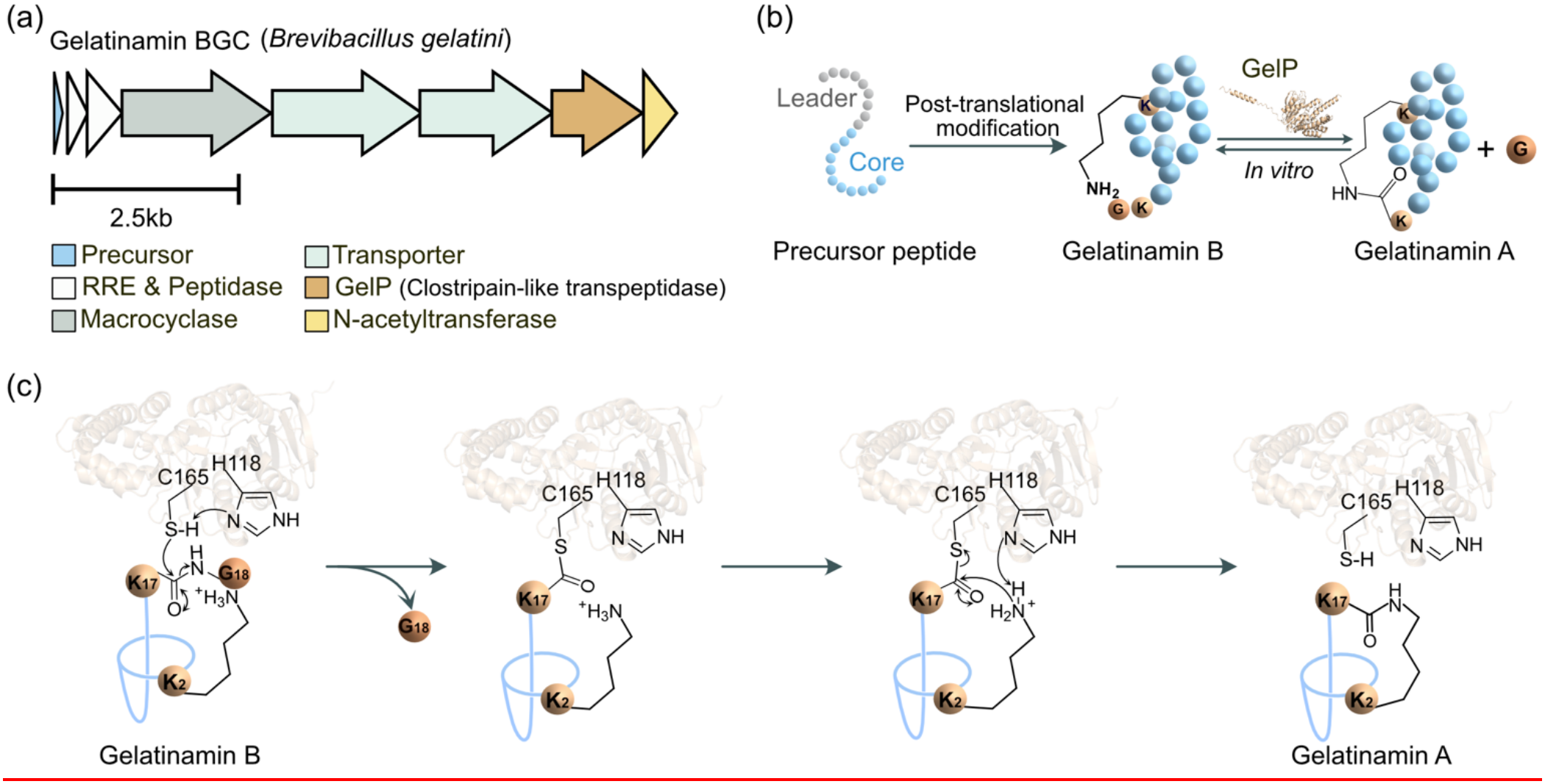
(a) Gelatinamin biosynthetic gene cluster (BGC). (b) Biosynthesis process of gelatinamin A through post-translational modification and GelP-catalyzed formation of an isopeptide bond.

In addition, in the presence of a high concentration of glycine, gelatinamin A can be reversibly converted back to gelatinamin B by GelP, as confirmed by *in vitro* enzymatic assays ^[8]^. Clostripain from *Hathewaya histolytica* belongs to the C11 family of clan CD cysteine peptidases and functions primarily as a hydrolase with specificity for Arg/Lys peptide bonds ^[9-10]^. It can also function as a transpeptidase in peptide synthesis, but has not been reported to have native transpeptidase activity ^[11-12]^. Moreover, to our knowledge, no previous studies have demonstrated that clostripain can form the macrocyclized peptide by intramolecular transpeptidation. Therefore, as a newly identified clostripain-like transpeptidase with distinct catalytic properties, GelP represents a promising biocatalyst for peptide macrocyclization and engineering.

Cyclic peptides function as versatile scaffolds for natural product biosynthesis, antibiotic development, and drug discovery due to their enhanced structural stability, cell penetration, and high target-binding affinity ^[13]^. A variety of enzymatic strategies have been developed for peptide macrocyclization, including radical-mediated cyclization, macrocyclases, transpeptidases and ligases ^[14-16]^. Many enzymes rely on specialized cofactors, recognition motifs, or complex reaction conditions and often exhibit limited substrate tolerance, restricting their application *in vitro* and in peptide engineering ^[17]^. Thus, the identification of efficient and versatile macrocyclization enzymes can facilitate the generation of cyclic peptide libraries and the identification of structurally diverse bioactive cyclic peptides.

Herein, we characterized a clostripain-like transpeptidase, GelP, encoded within the gelatinamin BGC, and investigated its role in lasso peptide modification and more general peptide macrocyclization. Through biochemical characterization and structural analysis, we identified a specific substrate-binding pocket that accommodates the lasso peptide substrate and contributes to efficient catalysis. We further explored the intermolecular transpeptidation activity of GelP, demonstrating its ability to open the macrolactam ring of gelatinamin A by incorporating a range of amino acids onto its C-terminus. In addition, investigation of GelP-catalyzed peptide macrocyclization revealed its ability to form isopeptide bonds between a C-terminal lysine’s carboxylate and an internal lysine, generating side chain-to-tail macrocyclic peptides with varying ring sizes and peptide sequences. Notably, GelP also catalyzed head-to-tail macrocyclization of linear peptides, further expanding the variety of macrocyclic structures. Our results highlight the catalytic versatility of GelP and expand the enzymatic toolbox for generating macrocyclic peptides.

## Results and Discussion

### GelP exhibits a clostripain-like catalytic structure without requiring auto-maturation

To initiate our analysis of GelP, we used AlphaFold 3 to predict GelP structure and compare it with the clostripain crystal structure by TM-align analysis (Figure 2a, Figure S1a) ^[18-19]^. Clostripain is a relatively well-understood member of the Clan CD cysteine peptidases, a classification based on structural and functional similarity, rather than sequence homology ^[20]^. While GelP only shares 27% sequence identity with clostripain, it exhibits high structural similarity, with an RMSD of 1.8 Å and a TM-score of 0.73 (Figure 2a). Furthermore, GelP contains the highly conserved cysteine/histidine catalytic dyad and Asp for Arg/Lys-specific substrate binding, consolidating the prediction that GelP is a clostripain-like transpeptidase. Canonical clostripain undergoes a calcium-activated auto-maturation through the cleavage of the linker peptide between Arg181 and Arg190 to generate the active enzyme consisting of a light chain and a heavy chain ^[21-22]^. In contrast, GelP contains a β-strand in the corresponding region instead of a cleavable linker, suggesting that GelP is active without requiring the auto-maturation step. This is further supported by an SDS-PAGE analysis, where it migrates as a single polypeptide chain (Figure S1c-d).

**Figure 2.**
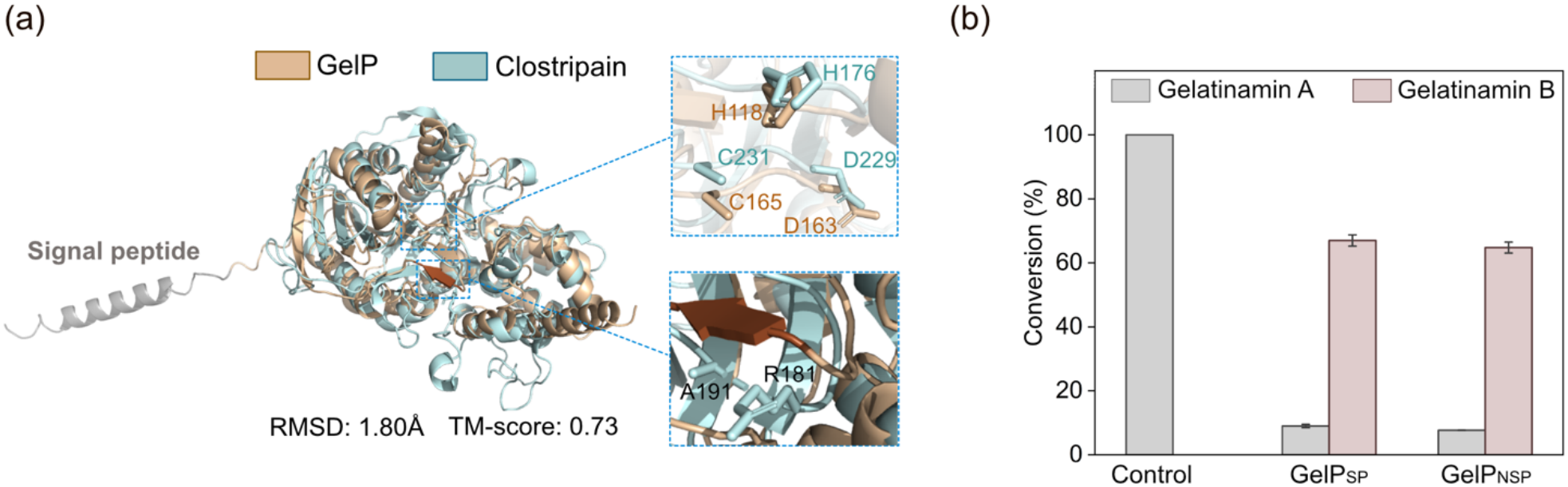
Structure comparison of GelP and clostripain. (a) Superposition of the crystal structure of clostripain (PDB:9CIP) from *Hathewaya histolytica* and AlphaFold 3 prediction of GelP structure, highlighting the catalytic site and the β-strand in red in the GelP structure. The numbering of amino acids in GelP is based on the sequence without the signal peptide. Root Mean Square Deviation (RMSD) refers to the average distance between aligned backbone atoms in superposed structures. Template Modeling Score (TM-score) refers to the global topological similarity scaling from 0-1. (b) The effect of the signal peptide on transpeptidase activity of GelP-catalyzed gelatinamin A transpeptidation with glycine.

## Results and Discussion

### GelP exhibits a clostripain-like catalytic structure without requiring auto-maturation

To initiate our analysis of GelP, we used AlphaFold 3 to predict GelP structure and compare it with the clostripain crystal structure by TM-align analysis (Figure 2a, Figure S1a) ^[18-19]^. Clostripain is a relatively well-understood member of the Clan CD cysteine peptidases, a classification based on structural and functional similarity, rather than sequence homology ^[20]^. While GelP only shares 27% sequence identity with clostripain, it exhibits high structural similarity, with an RMSD of 1.8 Å and a TM-score of 0.73 (Figure 2a). Furthermore, GelP contains the highly conserved cysteine/histidine catalytic dyad and Asp for Arg/Lys-specific substrate binding, consolidating the prediction that GelP is a clostripain-like transpeptidase. Canonical clostripain undergoes a calcium-activated auto-maturation through the cleavage of the linker peptide between Arg181 and Arg190 to generate the active enzyme consisting of a light chain and a heavy chain ^[21-22]^. In contrast, GelP contains a β-strand in the corresponding region instead of a cleavable linker, suggesting that GelP is active without requiring the auto-maturation step. This is further supported by an SDS-PAGE analysis, where it migrates as a single polypeptide chain (Figure S1c-d).

In an earlier study, we also noticed that GelP contains an N-terminal signal peptide with 29 amino acids (Figure S1a) ^[8]^. This signal peptide was predicted by SignalP 6.0 to belong to the lipoprotein signal peptide (Sec/SPII) family, suggesting that it is recognized by the Sec-dependent secretion pathway in *Brevibacillus gelatini* (Figure S1b) ^[23]^. Through this pathway, the precursor protein is translocated across the cytoplasmic membrane, where the conserved cysteine residue undergoes lipid modification, likely anchoring the mature lipoprotein to the membrane. The signal peptide is subsequently cleaved by signal peptidase II ^[24]^. To characterize GelP and evaluate the role of the signal peptide, two enzyme variants with and without the signal peptide (GelP_SP_ and GelP_NSP_) were heterologously expressed and purified with an N-terminal His-tag in *E. coli* BL21(DE3). Both variants were overexpressed intracellularly in soluble form, suggesting that the signal peptide could not effectively direct GelP secretion in *E. coli* (Figure S1c-1d). After purification, GelP_SP_ and GelP_NSP_ exhibited comparable expression levels and transpeptidase activity toward gelatinamin A (Figure 2b and S1c-d), indicating that the signal peptide does not significantly affect enzyme expression or catalytic activity. Therefore, we used GelP_NSP_ for subsequent studies, and to ensure sufficient amounts of substrate, we initiated an optimization gelatinamin A and B production by cultivating the producing strain, *B. gelatini*, in controlled bioreactor systems.

### Optimization of Bioreactor Fermentation for Enhanced Gelatinamin A Production

Low lasso peptide production titers in native hosts remain a major challenge, limiting both biochemical characterization and therapeutic development ^[25]^. Gelatinamin A was produced by *B. gelatini* at a titer of 16.2 mg/L in shake-flask cultures (Figure 3a). To increase gelatinamin A production for subsequent studies, fermentation of *B. gelatini* was optimized in bioreactors under various cultivation conditions. Medium screening revealed improved growth in tryptic soy broth (TSB) supplemented with either yeast extract or soybean peptone. Accordingly, these media were selected for batch (B1-B2) and fed-batch fermentations (B3-B4) under controlled conditions, with cell growth and gelatinamin A production monitored over an 8-day cultivation period. Gelatinamin A was isolated by solid-phase extraction using a weak cation-exchange (WCX) resin and quantified by UHPLC using a standard curve. In the initial batch fermentations, B1 (TSB medium) and B2 (TSB supplemented with yeast extract) produced gelatinamin A at titers of 32.8 and 47.8 mg/L, respectively, representing a 2- to 3-fold increase relative to shake-flask cultivation. Growth profiles from both fermentations showed that *B. gelatini* reached its maximum cell density (OD_600_) after approximately 8 h of cultivation (Figure S2a and 3b).

**Figure 3.**
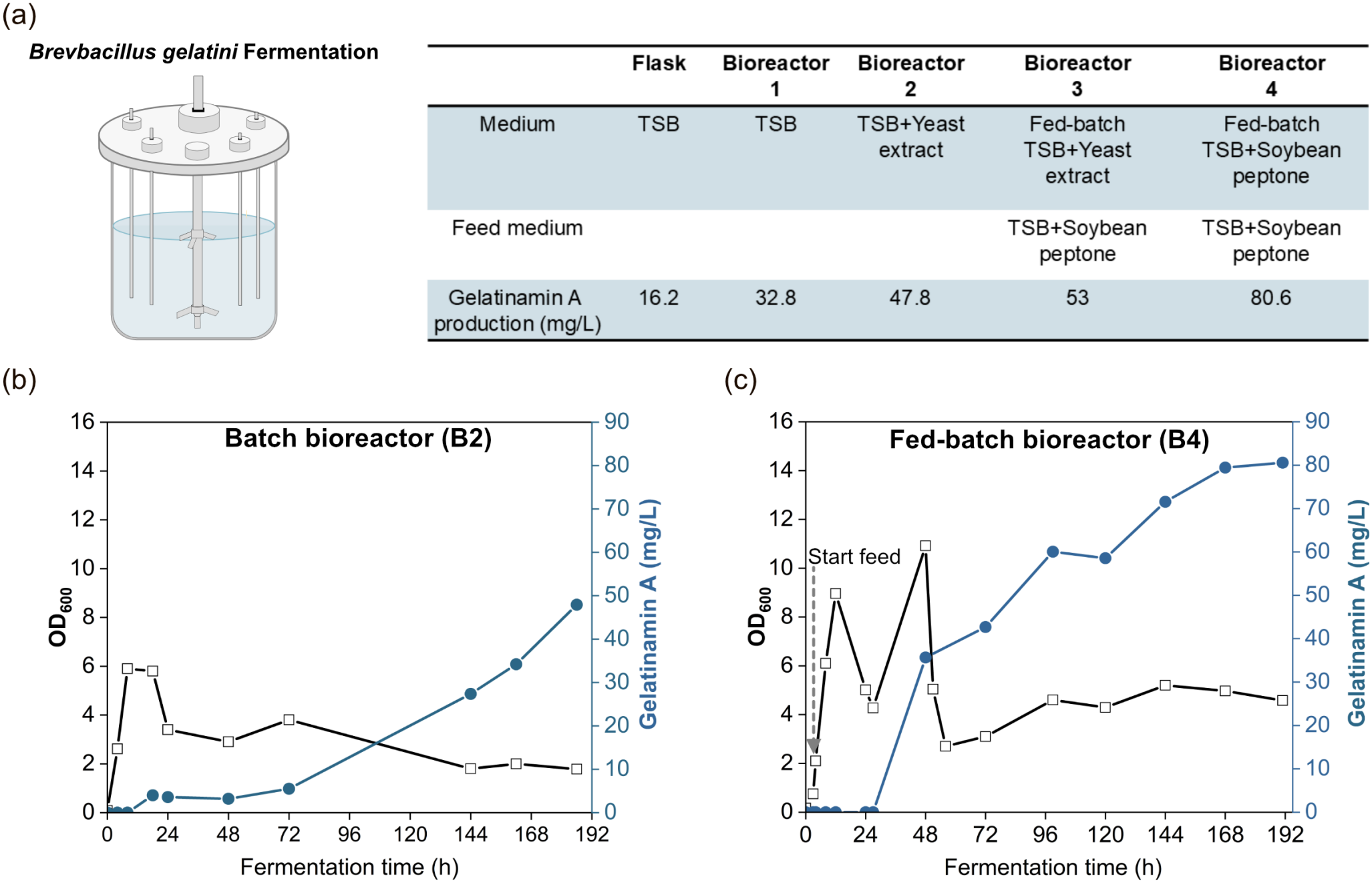
Biofermentation of *Brevibacillus gelatini* for producing gelatinamin A. (a) Production of gelatinamin A in different bioreactors. Growth curves and time course of gelatinamin A production in (b) batch bioreactor B2 with TSB medium and yeast extract medium (2 L cultivation volume), and (c) fed-batch bioreactor B4 with TSB medium and soybean peptone (2 L cultivation volume), fed with 2 L of TSB and soybean peptone medium.

To further increase cell density and gelatinamin A production, fed-batch fermentations were performed using two fermenters. Fermentation B3 was initiated with TSB supplemented with yeast extract, whereas B4 was initiated with TSB supplemented with soybean peptone. In both cases, feeding was performed using TSB supplemented with soybean peptone whenever the dissolved oxygen concentration (pO_2_) decreased below 30%, indicating increased metabolic activity and nutrient consumption. Under these conditions, gelatinamin A titers reached 53.0 and 80.6 mg/L in B3 and B4, respectively, representing a substantial improvement over batch cultivation (Figure S2b and 3c).

Analysis of the growth curves and pO_2_ profiles revealed multiple recurring oxygen depletion and recovery throughout the 8-day fermentation period, suggesting that *B. gelatini* underwent several successive growth cycles in the bioreactor (Figure 3b,3c and S3a). Notably, the frequency and timing of these cycles differed between fermentations, indicating dynamic physiological responses to nutrient availability and feeding conditions. Time-course analysis of gelatinamin A production further showed that lasso peptide accumulation primarily occurred after the onset of sporulation, as confirmed by microsocpe (Figure S2d). Because sporulation is typically induced by nutrient limitation, these results suggest a close relationship between gelatinamin biosynthesis and the sporulation process in *B. gelatini*. Similar observations have been reported for the lasso peptide microcin J25, whose precursor peptide gene (mcjA) is activated under nutrient-starvation conditions in the stationary phase ^[26-27]^.

To further investigate the relationship between growth dynamics and lasso peptide production, three additional fed-batch fermentations (B5-B7) were conducted under conditions identical to those of B4. Gelatinamin A titers ranged from 47.7 to 66.4 mg/L (Figure S2c). All three fermentations exhibited similar oscillatory pO_2_ profiles, supporting the presence of repeated growth cycles during cultivation (Figure S3b-d). Variations in gelatinamin production among the fermentations may be attributable to differences in the timing and duration of these growth cycles, which could influence the onset and extent of sporulation-associated peptide biosynthesis.

### Biochemical characterization reveals the catalytic performance and thermal robustness of GelP

With ample substrate and an active enzyme available, we initiated the evaluation of the catalytic performance of GelP in the transpeptidation of gelatinamin A using saturated glycine (3.3 M), where the isopeptide bond between the carbonyl of K17 and the ε-amine of K2 is cleaved and a new peptide bond is formed between K17 and the incoming glycine. We monitored the time course of substrate conversion and product formation during the reaction. As shown in Figure 4a, within the first 5 min, the concentration of gelatinamin A decreased rapidly, while gelatinamin B was formed simultaneously, reaching a maximum conversion of 85%. After 5 min, accumulation of gelatinamin C was observed, accompanied by a decrease in gelatinamin B, which was attributed to GelP-catalyzed hydrolysis of gelatinamin B. Furthermore, using 50 mM glycine resulted in greater accumulation of gelatinamin C with a yield of 59% compared with 3.3 M glycine (Figure S4a). Therefore, if aiming to maximize gelatinamin B production and reduce byproduct formation, controlling high glycine concentration and shortened reaction time is crucial.

**Figure 4.**
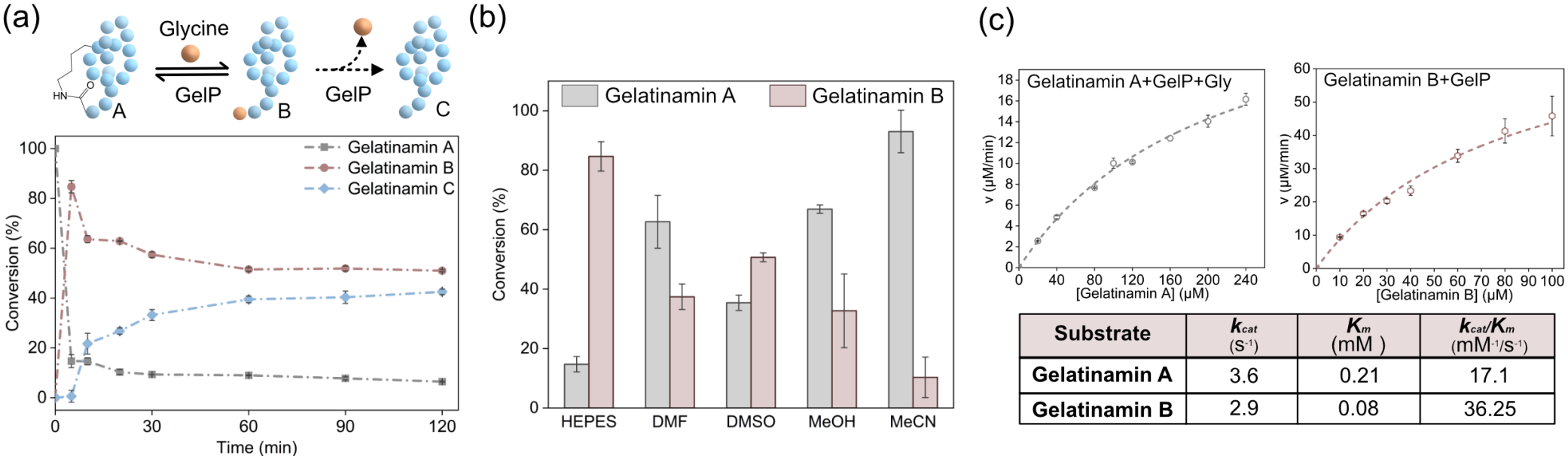
Characterization of GelP. (a) Time course of gelatinamin A transpeptidation catalyzed by GelP. (b) The effect of organic solvents including dimethylformamide (DMF), dimethyl sulfoxide (DMSO), acetonitrile (MeCN), and methanol (MeOH) on the transpeptidase activity of GelP. (c) Steady-state kinetic parameters of the transpeptidation of gelatinamin A and gelatinamin B catalyzed by GelP based on the Michaelis-Menten model.

To investigate the robustness of GelP in the reaction between gelatinamin A transpeptidation with glycine, we evaluated the effect of different solvents and temperatures. GelP showed the maximum transpeptidase activity in aqueous solution compared to the organic solvents, which could at least partially be caused by the limited solubility of glycine in organic solvents (Figure 4b). Notably, the enzyme retained approximately 40% activity in DMSO. In addition, GelP exhibited high transpeptidase activity across a broader temperature range from 40°C to 70°C (Figure S4b). Thermal stability assays showed no detectable loss of activity after 4 h of incubation at either 50°C or 60°C, highlighting the thermal robustness of GelP (Figure S4c).

In addition to the transpeptidase activity of GelP observed in the reaction between gelatinamin A and glycine, GelP can also catalyze the formation of gelatinamin A from gelatinamin B as proposed during the biosynthesis of gelatinamin A in *B. gelatini* ^[8]^. This intramolecular transpeptidase reaction between the carbonyl of K17 and the ε-amine of K2 is likely the most favorable *in vivo*. To determine the kinetic performance of both GelP-catalyzed transpeptidation reactions, we conducted steady-state kinetic analysis using gelatinamin A (with glycine) and gelatinamin B as substrates (Figure 4c). The turnover numbers (*k*_*cat*_) for the two substrates were comparable, whereas the *K*_*m*_ value for gelatinamin B was 2.6-fold lower than that of gelatinamin A, indicating strong substrate binding. Accordingly, the catalytic efficiency (*k*_*cat*_*/K*_*m*_) for gelatinamin B was 2.1-fold higher than that for gelatinamin A, demonstrating a preference of GelP for gelatinamin B. This supports the observation that gelatinamin A is by far the main product observed when cultivating *B. gelatini* ^[8]^.

### Broad amino acid tolerance of GelP enables lasso peptide diversification

Building on the observation that GelP catalyzes the intermolecular transpeptidation of gelatinamin A with glycine, we investigated its substrate scope toward a broader range of amino acids. This reaction effectively ring-opened gelatinamin by incorporating an amino acid at the C-terminal peptide tail, and could expand the structural diversity of gelatinamin lasso peptides if GelP accepts amino acids other than glycine (Figure 5a). To evaluate the amino acid tolerance of GelP, all 20 proteinogenic amino acids were individually incubated with gelatinamin A and GelP at 37 °C for 2 h, and the reaction products were analyzed by HPLC-MS (Figure 5b). The concentration of each amino acid was adjusted according to its maximum solubility in aqueous solution. Transpeptidation products were detected for 13 of the 20 amino acids and were confirmed by MS/MS analysis (Figure S8-S20). Accepted substrates included several aliphatic amino acids (Ala, Val, Ile, and Met), polar amino acids (Ser, Thr, Cys, Lys, His, and Asp), and aromatic amino acids (Phe and Trp), suggesting that GelP exhibits broad amino acid substrate tolerance, albeit at lower efficiency than the natural glycine substrate.

**Figure 5.**
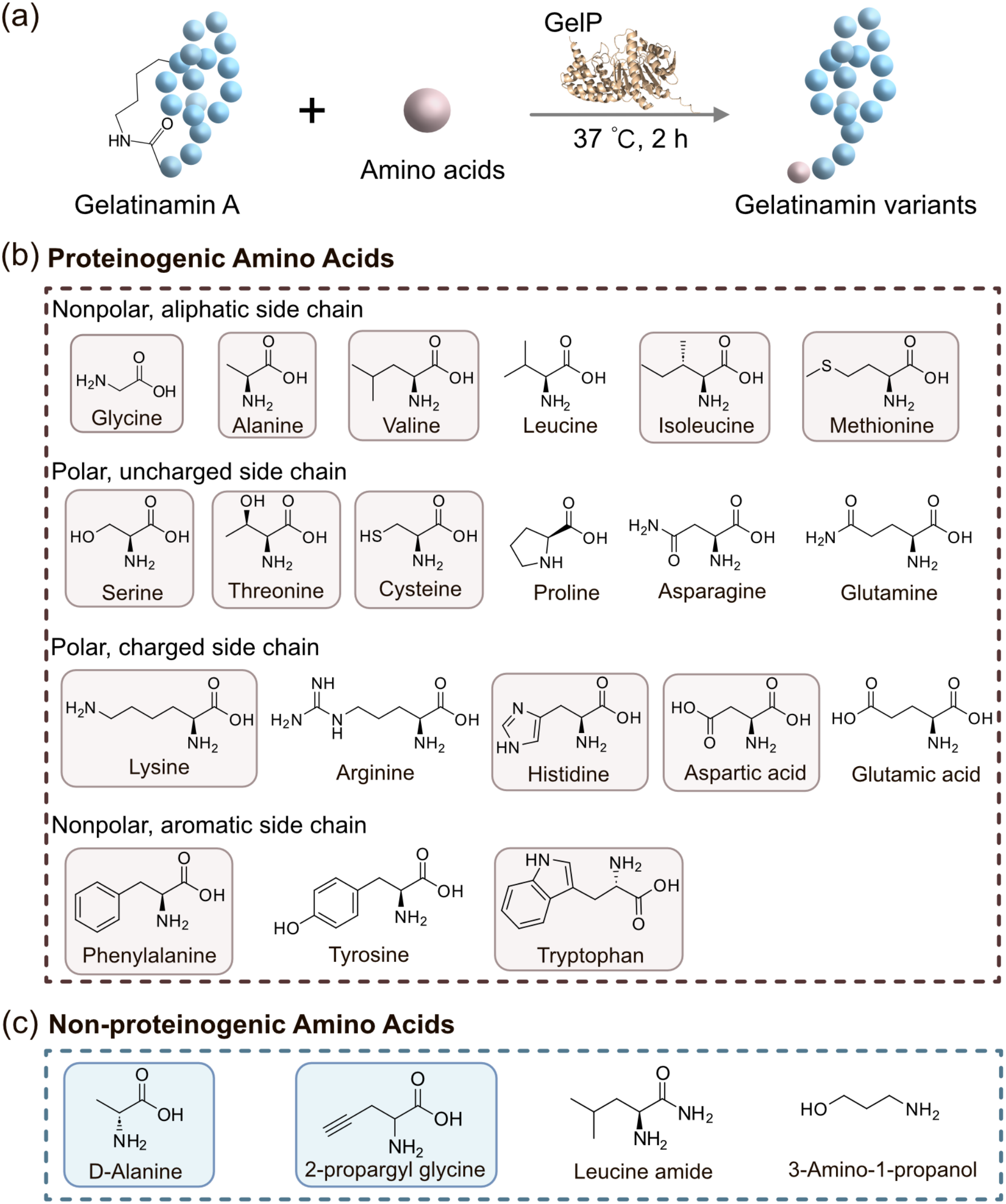
GelP-catalyzed gelatinamin A transpeptidation with different amino acids. (a) GelP opened the ring of gelatinamin A by incorporating an amino acid at the C-terminal peptide tail. (b) 20 proteinogenic amino acids, and (c) 4 non-proteinogenic amino acids were selected for gelatinamin A intermolecular transpeptidation, with pink and blue frameworks highlighting the successful incorporation of amino acids into gelatinamin A.

To further expand the functional diversity of gelatinamin, we evaluated the ability of GelP to incorporate non-proteinogenic amino acids. Four substrates were selected: D-alanine, 2-propargylglycine, leucine amide (Leu-NH_2_), and 3-amino-1-propanol (Figure 5c). Incorporation of D-amino acids into peptides can improve the proteolytic stability of peptide therapeutics ^[28-29]^, whereas amino acids bearing functional handles could be used for downstream chemical modification, including click chemistry and conjugation strategies for lasso peptide engineering ^[30-32]^. HPLC-MS and MS/MS analyses confirmed successful incorporation of D-Ala and 2-propargylglycine into gelatinamin A (Figure S21-S22), demonstrating that GelP tolerates both D-amino acids and noncanonical amino acids bearing functionalized side chains. Neither Leu-NH_2_ nor 3-aminopropanol yielded any product, while only based on two tested substrates, this indicates a requirement for a carboxylate. This is in contrast to previous reports on clostripain, where aliphatic amines have been shown to work ^[33]^. These results demonstrate that GelP possesses sufficient substrate promiscuity to enable the incorporation of diverse amino acids into lasso peptides, providing a versatile platform for lasso peptide structural and functional modification as well as a starting point for enzyme engineering endeavors. Despite this broad substrate acceptance, product yields were generally low and varied considerably among amino acids. Targeted optimization of the reaction conditions or active site remodeling focused on specific amino acids will likely be required to obtain amounts equal to the native substrates.

### GelP contains a specific substrate binding pocket for triculamin-like lasso peptides

Returning to the predicted structure of GelP, we focused on the predicted substrate binding site and the expected catalytically active sites, cysteine and histidine. Both were individually mutated to alanine and heterologously expressed in *E. coli* BL21 (DE3). The resulting GelP mutants C165A and H118A were expressed in soluble form but completely lost transpeptidase activity towards gelatinamin A or gelatinamin B (Figure 6d,6e and Figure S6), confirming their significant catalytic roles in GelP function.

**Figure 6.**
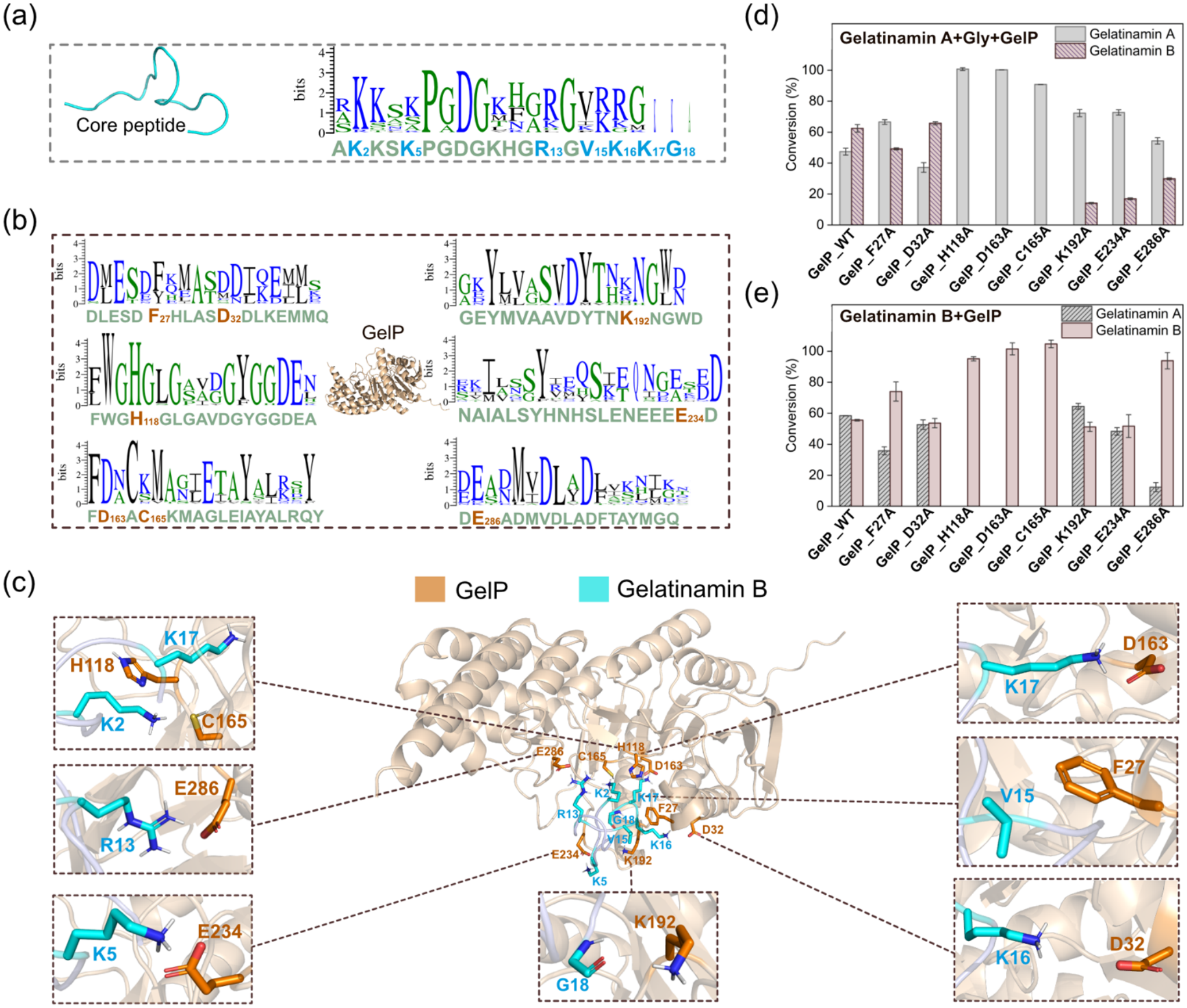
Substrate binding mechanism of GelP for gelatinamin B. (a) Conserved motif of core peptide from lasso peptide BGC containing clostripain-like enzymes. (b) Conserved substrate binding sites of clostripain-like enzymes for gelatinamin B. (c) Docking result of gelatinamin B in the catalytic site of GelP using HADDOCK ^[34]^. (d) Intermolecular transpeptidase activity of GelP variants for gelatinamin A with glycine. (e) Intramolecular transpeptidase activity of GelP variants for gelatinamin B.

To investigate the details of the enzyme-substrate interactions and specificity of GelP toward lasso peptides, we identified numerous lasso peptide biosynthetic gene clusters (BGCs) encoding clostripain-like transpeptidases across diverse bacterial species. Nineteen lasso peptide BGCs were selected for comparative sequence analysis of their precursor core peptides and their corresponding transpeptidases (Table S4 and Figure 6a-6b). In addition to the conserved PGDG motif characteristic of triculamin-like lasso peptides ^[7]^, several highly conserved residues, including K2, K5, R13, V15, K16, K17, and G18, were identified, suggesting potential roles in enzyme recognition and substrate binding (Figure 6a).

Based on the high binding affinity of GelP toward gelatinamin B (Figure 4c), a structural model of gelatinamin B, derived from the gelatinamin A NMR structure (PDB: 9Z8J), was docked into the catalytic site of the predicted GelP structure (Figure 6c) ^[34]^. Not unexpectedly, GelP possesses an open and negatively charged substrate binding pocket for recognition of the positively charged gelatinamin B (Figure S5). Notably, a specific negatively charged cavity was identified within the binding pocket that accommodates the side chain of K17 in gelatinamin B, which is recognized by D163, leading us to hypothesize that this interaction may serve as an initial recognition during substrate binding. In addition, several conserved residues of the identified core peptides also present in gelatinamin B formed multiple interactions with specific amino acids in the GelP substrate binding pocket, stabilizing the enzyme-substrate complex through a network of mainly polar and hydrophobic contacts. These GelP residues include F27, D32, D163, K192, E234, and E286, which individually interact with V15, K16, K17, G18, K5 and R13 of gelatinamin B. Sequence alignment of the corresponding 19 clostripain-like transpeptidases revealed that these substrate-binding residues involved in lasso peptide recognition and binding are highly conserved (Figure 6b). In contrast, these residues are not conserved in clostripain, suggesting that they may contribute to the unique substrate specificity and transpeptidase activity of GelP for lasso peptide modification.

To validate the functional importance of these substrate-binding residues, site-directed mutagenesis was performed by individually introducing alanine substitutions. All variants were successfully expressed and purified (Figure S6), and the activities of the resulting GelP mutants were evaluated using both gelatinamin A with glycine and gelatinamin B as substrates (Figure 6d-6e). Notably, the D163A variant completely lost transpeptidase activity towards both substrates, highlighting the critical role of D163 in GelP catalysis through recognition and binding of the K17 side chain. The F27A, E234A, and E286A variants exhibited reduced transpeptidase activity toward both substrates, demonstrating their important roles in maintaining catalytic efficiency via substrate binding. In contrast, the D32A variant displayed activity comparable to that of wild-type GelP, indicating that this residue does not significantly contribute to substrate binding. Interestingly, the K192A variant, which interacts with G18 of gelatinamin B, showed reduced activity toward gelatinamin A in the presence of glycine but slightly increased activity toward gelatinamin B relative to wild-type GelP. These results suggest that the K192 side chain plays an important role in positioning the carboxyl group of glycine during intermolecular transpeptidation of gelatinamin A. This hypothesis is supported by the inability of GelP to catalyze transpeptidation of gelatinamin A with nucleophiles lacking a carboxyl group, such as leucine amide and aminopropanol (Figure 5c). In contrast, during intramolecular transpeptidation of gelatinamin B, removal of K192 may facilitate glycine release and subsequent macrocyclization.

### GelP as a versatile biocatalyst for peptide macrocyclization

To investigate the potential of GelP as a more general biocatalyst for side chain-to-tail peptide macrocyclization (Figure 7a), we screened the activity of GelP toward linear peptides. We first acquired the a chemically synthesized linear core peptide identical to the linear core peptide that is folded into gelatinamin, incubated it with GelP at 37 °C, and analyzed the reaction products by HPLC-MS. The major product had a deconvoluted mass of 1759.03 Da (Δppm=1.0), corresponding to a mass decrease of 75.03 Da relative to the core peptide. This mass shift is consistent with cyclization through the formation of an isopeptide bond accompanied by the loss of a C-terminal glycine residue (Figure 7b). MS/MS analysis suggested that the isopeptide bond was formed between K17 and K10, rather than between K17 and K2 as observed in the lasso peptide (Figure S23). To characterize the GelP-catalyzed core peptide macrocyclization, the time course of relative substrate conversion and crude product formation was monitored using extracted ion chromatograms of the deconvoluted masses (Figure S7a). The core peptide was completely converted to the major macrocyclic product (product A) within 5 min, demonstrating the high catalytic efficiency of GelP and its preference for peptide macrocyclization over hydrolysis. Mirroring the results for the lasso peptide substrates, upon prolonged incubation (>30 min), product A was gradually converted into a hydrolyzed product (byproduct B, 1777.04 Da) and several minor byproducts (C-H) (Table S5, Figure S24-S30), likely resulting from subsequent GelP-catalyzed hydrolysis and transpeptidation reactions. Therefore, the distribution of macrocyclization products can be controlled by regulating the reaction time. Interestingly, MS/MS analysis revealed that all transpeptidation byproducts retained an isopeptide bond between the C-terminal Lys or Arg and a lysine located near the peptide C-terminus. This conserved cyclization pattern suggests that GelP preferentially catalyzes isopeptide bond formation at lysine residues proximal to the C-terminus, likely owing to favorable substrate positioning within the active-site binding pocket. In the natural substrate, the lasso fold positions K2 in proximity to the C-terminal lysine. This likely changes in the more flexible linear substrate.

**Figure 7.**
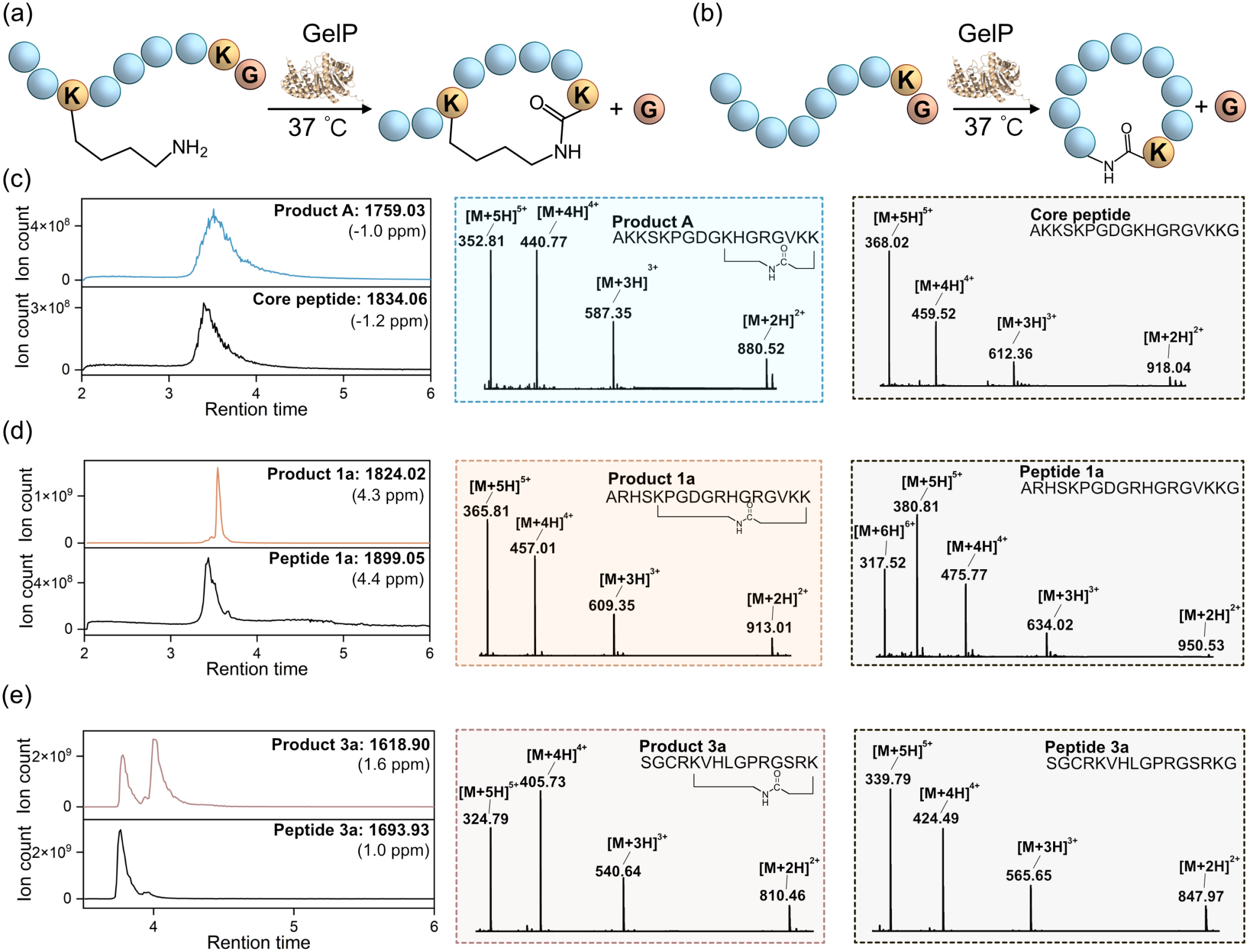
GelP-catalyzed peptide macrocyclization. (a) GelP-catalyzed isopeptide formation between C-terminal lysine and side chain of internal lysine to produce the side chain-to-tail macrocyclized peptide accompanied by removal of glycine. (b) GelP-catalyzed peptide formation between C-terminal lysine and N-termini to produce the head-to-tail macrocyclized peptide accompanied by removal of glycine. (c) HPLC-MS deconvoluted mass spectra of the core peptide of gelatinamin and macrocyclized product A obtained from core peptide macrocyclization catalyzed by GelP after 5 min. (d) HPLC-MS deconvoluted mass spectra of peptide 1a and product 1a obtained from peptide 1a macrocyclization catalyzed by GelP after 10 min. (e) HPLC-MS deconvoluted mass spectra of peptide 2a and its macrocyclized product obtained from peptide 2a macrocyclization catalyzed by GelP after 3 h.

To investigate the substrate tolerance of GelP-mediated isopeptide bond formation and its ability to create different sizes of macrocycles, we first designed a core peptide variant (peptide 1a) in which all lysine residues were substituted with arginine or histidine except K5, K16, and K17. Peptide 1a was efficiently converted into a cyclic product with a deconvoluted mass of 1824.02 Da (Δppm=4.3), consistent with isopeptide bond formation and glycine elimination (Figure 7d). MS/MS analysis confirmed that the cyclization occurred between K17 and K5 ((Figure S31)), demonstrating that GelP can catalyze the formation of macrocycles with a larger ring size than the native gelatinamin core peptide. Time-course analysis showed that GelP achieved complete conversion of peptide 1a to the macrocyclic product within 10 min (Figure S7b), indicating that GelP efficiently accommodates altered cyclization sites. Like the native core peptide, prolonged incubation resulted in the formation of additional byproducts, attributed to subsequent hydrolysis or transpeptidation reactions (Table S5, Figure S32-S33). To expand on the macrocycles’ size of products, we designed several core peptide variants (peptides 1b-1d) in which the positions of lysine residues were altered to generate macrocyclic products with variable ring sizes. Peptides 1b-1d were incubated with GelP at 37°C for 10 min and their products were analyzed by HPLC-MS. All three peptides were successfully converted by GelP into cyclic products with different ring sizes: product 1b contained a 4-residue ring, product 1c a 6-residue ring and product 1d a 16-residue ring (Figure S34-S36). These results demonstrate that macrocycle size can be modulated by repositioning the lysine residues required for isopeptide bond formation. Interestingly, MS/MS analysis of the macrocyclization reaction of peptide 1c also revealed a second minor product with a head-to-tail cyclic structure.

Following the identification of this minor cyclization product derived from peptide 1c, we further investigated the ability of GelP to catalyze head-to-tail peptide macrocyclization (Figure 7b). Two linear peptides (peptides 2a and 2b) with different sequences and lengths (6 and 9 amino acids, respectively) were designed. Both peptides contained a C-terminal Lys-Gly motif but lacked internal lysine residues to prevent side chain-to-tail macrocyclization. After incubation with GelP at 37°C for 10 min, both peptides were converted to their respective cyclic peptide products with deconvoluted masses of 549.31 Da (Δppm=-2.0) and 828.45 Da (Δppm=-1.9). MS/MS analysis revealed the formation of a new peptide bond between the N- and C-termini of both substrates (Figure S37-S38), accompanied by the removal of the glycine residue, and confirming the production of the head-to-tail cyclic peptides.

Finally, to test the boundaries of GelP substrate scope and recognition motif, we designed two peptide substrates (peptides 3a-3b). Peptide 3a was significantly different from the gelatinamin core peptide, containing only the C-terminal Lys-Gly motif and Lys5. The C-terminal lysine was retained as it is proposed to serve as a key recognition site by D163 of GelP, interacting with a negatively charged cavity that accommodates the lysine side chain (Figure 6c). Peptide 3a was incubated with GelP and analyzed by HPLC-MS, yielding a macrocyclized product with 58.6% conversion and a deconvoluted mass of 1618.90 Da (Δppm=1.6) after 3 h (Figure 7e, S7c, S39). The lower conversion observed for peptide 3a compared with the core peptide may result from reduced electrostatic interactions between the peptide with fewer positively charged residues and the negatively charged substrate-binding pocket. Peptide 3b was designed with an Arg-Gly motif instead of the Lys-Gly motif at the C-terminus. After the incubation with GelP, MS/MS analysis confirmed a macrocyclized product formation containing an isopeptide bond between R8 and K3 (Figure S40). This finding suggests that GelP can recognize both Lys-Gly and Arg-Gly C-terminal motifs and catalyze the formation of side chain-to-tail macrocyclized products.

Overall, our results demonstrate that GelP is a versatile enzyme for peptide macrocyclization, enabling the formation of both side-chain-to-tail and head-to-tail cyclic peptides. GelP tolerates both native and non-native peptide substrates and catalyzes the formation of intramolecular isopeptide or peptide bonds under mild reaction conditions. We believe that the GelP transpeptidase represents a promising enzymatic platform for the generation of diverse macrocyclic peptides.

## Conclusion

In conclusion, we have characterized a new clostripain-like transpeptidase capable of opening the lasso peptide gelatinamin A and installing a broad panel of both proteinogenic and nonproteinogenic amino acids on the C-terminal. Biochemical, structural, and kinetic analyses established GelP as the first characterized member of a broader family of lasso peptide transpeptidases that catalyze both intermolecular and intramolecular transpeptidation through a conserved substrate-binding pocket for lasso peptide recognition. Optimization of the fed-batch fermentation process substantially increased the gelatinamin production, providing sufficient amounts of substrate for the enzymatic characterization and future studies into its potential as an antibiotic. Finally, we have demonstrated that GelP efficiently catalyzes peptide macrocyclization through lysine-directed isopeptide bond formation under mild aqueous conditions and exhibits tolerance toward different peptide substrates. These findings highlight GelP as a multi-functional biocatalyst for the generation and diversification of lasso peptides and macrocyclic peptides, expanding the enzymatic toolbox for peptide engineering and facilitating the development of bioactive peptides for chemical biology and drug discovery.

## Supporting Information Acknowledgements

We gratefully acknowledge funding from the Carlsberg Foundation (CF22-1239) in the form of a Semper Ardens Accelerate grant [TT].

