## Supporting Information for "A Clostripain-Like Transpeptidase Enables Lasso Peptide Diversification and Peptide Macrocyclization"

---

[1] F. Wang, P.A. Palacios, A. Merrild, T. Svenningsen, T. Tørring
Department of Biological & Chemical Engineering
Aarhus University
Gustav Wieds vej 10D, 8000, Aarhus, Denmark
E-mail: thomast@bce.au.dk

### Table of Contents



| | | |
|---|---|---|
| 1. | Methods | 3 |
| 1.1 | General materials | 3 |
| 1.2 | UHPLC-DAD and HPLC-MS/MS | 3 |
| 1.3 | Molecular cloning | 3 |
| 1.4 | Heterologous expression and purification of GelP and mutants | 4 |
| 1.5 | Enzymatic assays | 5 |
| 1.6 | Kinetic analysis of GelP | 6 |
| 1.7 | Bioreactor fermentation | 6 |
| 1.8 | SPE purification | 7 |
| 1.9 | Substrate specificity of GelP-catalyzed intermolecular transpeptidation | 7 |
| 1.10 | Transpeptidase activity of GelP variants | 8 |
| 1.11 | Peptide macrocyclization reaction catalyzed by GelP | 8 |
| 2. | Supporting Results | 9 |
| 2.1 | Predicted structure and expression of GelP | 9 |
| 2.2 | Biofermentation of *Brevibacillus gelatini* | 10 |
| 2.3 | Characterization of GelP-catalyzed gelatinamin A transpeptidation | 11 |
| 2.4 | Elucidation of the GelP substrate-binding mechanism | 12 |
| 2.5 | GelP-catalyzed macrocyclization of diverse linear peptide substrates | 14 |
| 2.6 | MS/MS of gelatinamin variants | 16 |
| 2.7 | MS/MS of products from GelP-catalyzed peptide macrocyclization | 31 |
| | References | 52 |

### 1. Methods

#### 1.1 General materials

Phusion Plus polymerase and dNTPs were purchased from Thermo Scientific. Enzymes used for Golden Gate cloning, including BsaI-HF®v2, T4 DNA Ligase, and NEBuilder® HiFi DNA Assembly Master Mix, were supplied by New England Biolabs. All primers in this study were purchased from Integrated DNA Technologies. All peptides were synthesized by GenScript. All plasmid sequencing was conducted by Eurofins. The GeneJET Plasmid Miniprep Kit for plasmid purification was purchased from Thermo Fisher, and the Monarch® DNA Gel Extraction Kit for DNA purification was obtained from New England Biolabs. All other chemicals were purchased from Sigma-Aldrich, VWR, or Thermo Fisher Scientific unless otherwise stated.

#### 1.2 UHPLC-DAD and HPLC-MS/MS

UHPLC analyses were performed using an Agilent Technologies 1260 Infinity equipped with a UV-vis detector, and a C18 column (Luna Omega Polar, 4.6×250 mm, 5 µm) for the analysis of gelatinamin products. The mobile phase consisted of water and acetonitrile (MeCN) containing trifluoroacetic acid (TFA, 0.1%). The gradient was as follows: 0-3.6 min (100% water); 3.6-14 min (0-30% MeCN); 14-17.5 min (95% MeCN); followed by re-equilibration with water (100%). The gelatinamin compounds were detected at 210 nm. Quantification of gelatinamin A was performed by UHPLC using a standard calibration curve. Purified gelatinamin A standards at concentrations of 10, 20, 50, 100, 200, 400, 800 and 1000 µg/mL were analyzed by UHPLC, and a standard curve was generated by plotting peak area versus concentration.

An Orbitrap Exploris 120 mass spectrometer (Thermo Fisher) coupled with a Thermo Scientific SII UHPLC system was used for HPLC-MS and HPLC-MS/MS analysis with a C18 column (Luna Omega Polar, 2.1×100 mm, 1.6 µm). The mobile phase was water and MeCN with formic acid (FA, 0.1%). The flow rate was 0.5 mL/min, and the column temperature was maintained at 30°C. The gradient was as follows: 0-1 min at water (100%); 1-1.5 min, a gradient of acetonitrile (0->10%); 1.5-7 min, a gradient of MeCN (10->30%); 7-7.5 min, a gradient of MeCN (30-45%), MeCN (95%) was used to wash the column, and the column was re-equilibrated by water (100%).

The instrument was operated in positive electrospray ionization mode with a spray voltage of 3.5 kV. The sheath, auxiliary, and sweep gas flow rates were set to 60, 12, and 2 arbitrary units, respectively. The ion transfer tube and vaporizer temperatures were maintained at 400°C. Full MS spectra were acquired over an m/z range of 200-1500 at a resolving power of 120,000. Data-dependent MS/MS spectra were acquired at a resolving power of 30,000 using a minimum precursor intensity threshold of 5000. Collision-induced dissociation (CID) was performed with a collision gas pressure of 1 mTorr, and higher-energy collisional dissociation (HCD) was carried out using a normalized collision energy of 30%. MS/MS spectra were annotated using the Interactive Peptide Spectral Annotator (IPSA) developed by the Coon Laboratory.

#### 1.3 Molecular cloning

To construct recombinant plasmids gelPSP-pETM-11 and gelPNSP-pETM-11, Golden Gate Cloning was used for assembling gelP gene and pETM-11 plasmid with 6xHis tag. All primers with BsaI site were designed by the online tool NEBridge Golden Gate (Table S1). Primer 1-2 and primer 3-4 were used for amplification of gelPSP from the gelatinamin biosynthetic gene cluster (BGC) and pETM-11, respectively. For gelPNSP cloning, the sequence encoding the N-terminal signal peptide of GelP was removed using primers 5-6. The corresponding pETM-11 plasmid for assembling with gelP_NSP was cloned using primers 7-8. The Golden Gate Assembly was performed by adding inserts and plasmid at a 2:1 molar ratio, BsaI-HF®v2 and T4 DNA Ligase. The recombinant plasmids were transformed into chemically competent E. coli DH5α and selected by LB agar with kanamycin (50 µg/mL). Positive clones were verified by whole-plasmid sequencing.

The plasmids of GelP mutants were cloned using primers designed for Gibson Assembly with $gelP_{NSP}$-pETM11 as the template (Table S1). After amplification of plasmids, the Gibson Assembly was performed by mixing PCR products and NEBuilder HiFi DNA Assembly Master Mix and incubating (50°C, 1 h). The plasmids were transformed into chemically competent *E. coli* DH5α and selected on LB agar plates with kanamycin (50 µg/mL). The plasmids with mutations were purified and verified by whole-plasmid sequencing.

**Table S1.** All the primers used in this study

| | Primer | Sequence (5’-3’) |
|---|---|---|
| 1 | gelP_SP_F | ggctacggtctcaatgcggaactataccagatg |
| 2 | gelP_SP_R | ggctacggtctctcattcgtttgttgtgacg |
| 3 | pETM-11_SP_F | ggctacggtctctaatgacaccaccaccaccaccactga |
| 4 | pETM-11_SP_R | ggctacggtctcagcatgtgatggtgatggtgatgtttcatg |
| 5 | gelP_NSP_F | ggctacggtctcacggagcgcccggacaagg |
| 6 | gelP_NSP_R | ggctacggtctcagtggtgtcattcgtttgttgtgacgctgcc |
| 7 | pETM-11_NSP_F | ggctacggtctcaccaccaccaccaccactg |
| 8 | pETM-11_NSP_R | ggctacggtctcatccggggcagcgcagtgatggtgatggtgatgtttcatg |
| 9 | gelP_F27A_F | gaaagcgatgctcacctggcttctgacgatc |
| 10 | gelP_F27A_R | gccaggtgagcatcgctttccagatcggagc |
| 11 | gelP_D32A_F | tggcttctgccgatctcaaggaaatgatg |
| 12 | gelP_D32A_R | cttgagatcggcagaagccaggtgaaaatc |
| 13 | gelP_H118A_F | tttggggagctggactcggggcagtcgatg |
| 14 | gelP_H118A_R | cccgagtccagctccccaaaagaccaggacgt |
| 15 | gelP_D163A_F | tcggttttgctgcctgcaaaatggccgga |
| 16 | gelP_D163A_R | tttgcaggcagcaaaaccgatgagatcaaacttcacg |
| 17 | gelP_C165A_F | ttgatgccgccaaaatggccggactggaaatc |
| 18 | gelP_C165A_R | ggccattttggcggcatcaaaaccgatgagat |
| 19 | gelP_K192A_F | ataccaacgcaaacggatgggattaccaga |
| 20 | gelP_K192A_R | ccatccgtttgcgttggtataatcgaccgccg |
| 21 | gelP_E234A_F | aggaggaagcagatttgcagcaatcggtaatc |
| 22 | gelP_E234A_R | ctgcaaatctgcttcctcctcgttttccagc |
| 23 | gelP_E286A_F | atgcggacgcggcagacatggtcgatcttg |
| 24 | gelP_E286A_R | catgtctgccgcgtccgcatagttttcggc |

#### 1.4 Heterologous expression and purification of GelP and mutants

For heterologous expression of GelP and its mutants, chemically competent *E. coli* BL21(DE3) cells were transformed with different plasmids. A single colony was picked and transferred to the LB medium with kanamycin (50 µg/mL) for overnight growth (37°C, 180 rpm). The overnight culture was used to inoculate

LB medium (2 L) with kanamycin (50 µg/mL) in a baffled flask (1:100 (v/v) inoculation ratio). The culture was incubated with shaking (37°C, 180 rpm) until $OD_{600}$ reached 0.8. The expression of enzymes was induced with isopropyl β-D-thiogalactoside (IPTG, 0.5 mM) and incubated (18°C, 120 rpm, 12 h). The cells were collected by centrifugation (4°C, 4000 rpm, 30 min). The cell pellets were resuspended in HEPES buffer (50 mM, pH 7.5) and sonicated an MS73 probe (50% amplitude, 10 min total, 2 s on /2 s off). Then the cell lysates were centrifuged (4°C, 12000 rpm, 30 min) and the supernatant collected for purification.

The purification of GelP and mutants was conducted on an ÄKTA™ system equipped with a HisTrap FF Crude column (5 mL) at a flow rate of 5 mL/min. The complete chromatographic method, including the washing and elution steps, is provided in Table S2. Protein-containing fractions were concentrated using Amicon® Ultra Centrifugal Filter (10 kDa MWCO, Sigma-Aldrich) by centrifugation (4°C, 4000 rpm, 20 min) until a final volume of 2.5 mL was reached. The protein was desalted using PD-10 columns (Cytiva, 8.3 mL) as describe in Table S2. The purified protein samples were stored (-80°C) until further use.

**TableS2.** ÄKTA™ program and desalting method for purification of GelP

| **ÄKTA™ program** | | |
| --- | --- | --- |
| **Column** | 5 mL HisTrap FF crude | |
| **Flow rate** | 5 mL/min | |
| **Buffer A** | 50 mM phosphate buffer ($Na_2HPO_4$, $NaH_2PO_4$), 500 mM NaCl, 20 mM imidazole (pH 7.4) | |
| **Buffer B** | 50 mM phosphate buffer ($Na_2HPO_4$, $NaH_2PO_4$), 500 mM NaCl, 500 mM imidazole (pH 7.4) | |
| **Steps** | **Action** | **Duration (CV)** |
| 1 | Equilibrating column with water | 2 |
| 2 | Equilibration of column with buffer A | 5 |
| 3 | Sample application | - |
| 4 | Column wash – wash unbound sample (buffer A) | 5 |
| 5 | Elution, gradient (0% to 10% buffer B) | 5 |
| 6 | Elution, isocratic (100% buffer B) | 8 |
| 7 | Equilibration in buffer A | 5 |
| **Desalting methods** | | |
| **Column** | 8.3 mL PD-10 column | |
| **Equilibration buffer** | HEPES buffer (50 mM, pH 7.5) | |
| **Steps** | **Action** | **Volume (mL)** |
| 1 | Equilibrating column in water<br>Equilibration buffer | 25 |
| 2 | Add sample | 2.5 |
| 3 | Place a test tube for sample collection under the column | - |
| 4 | Elute with equilibrating buffer and collect the eluate | 4 |

#### 1.5 Enzymatic assays

To compare the transpeptidase activities of $GelP_{SP}$ and $GelP_{NSP}$, reactions were performed in HEPES buffer (50 mM, pH 7.5) containing $CaCl_2$ (10 mM), gelatinamin A (1.1 mM), glycine (3.3 M), and $GelP_{SP}$ or $GelP_{NSP}$

(21.4 µM). Reactions were incubated with shaking (37°C, 180 rpm, 2 h) and quenched by heating (95°C, 10 min). After centrifugation (12000 rpm, 4 min), the supernatants were analyzed by UHPLC as described above. Control reactions containing (i) glycine alone, (ii) gelatinamin A alone, or (iii) gelatinamin A and glycine without GelP were heated (95°C, 10 min), followed by centrifugation (12000 rpm, 4 min), and the supernatants were analyzed by UHPLC.

For time-course analysis, reactions were carried out in HEPES buffer (50 mM, pH 7.5) containing $CaCl_2$ (10 mM), gelatinamin A (57 µM), glycine (3.3 M), and GelP (2.3 µM). Reactions were incubated with shaking (37°C, 180 rpm, 5, 10, 20, 30, 60, 90, or 120 min) before quenching.

To evaluate the effect of organic solvents on GelP activity, reactions were performed in HEPES buffer (50 mM, pH 7.5) containing $CaCl_2$ (10 mM), gelatinamin A (115 µM), glycine (3.3 M), GelP (4.4 µM), and an organic solvent (dimethylformamide, dimethyl sulfoxide, acetonitrile, or methanol, all 50% (v/v)). Reactions were incubated (37°C, 5 min) before quenching.

For temperature optimization, reactions containing HEPES buffer (50 mM, pH 7.5), $CaCl_2$ (10 mM), gelatinamin A (115 µM), glycine (3.3 M), and GelP (1.1 µM) were incubated (5 min) with varied temperature (25 to 90°C).

Thermal stability was evaluated by preincubating GelP at 50 or 60°C. At the indicated time points, aliquots containing GelP (0.14 µM) were withdrawn and immediately assayed for residual transpeptidase activity in HEPES buffer (50 mM, pH 7.5) containing $CaCl_2$ (10 mM), gelatinamin A (57 µM), and glycine (3.3 M).

For the effect of glycine concentration, reactions containing HEPES buffer (50 mM, pH 7.5), $CaCl_2$ (10 mM), gelatinamin A (115 µM), glycine (3.3 M and 50 mM), and GelP (1.1 µM) were incubated (37°C, 5 min) before quenching.

#### 1.6 Kinetic analysis of GelP

The kinetics of gelatinamin A transpeptidation were determined using various concentrations of gelatinamin A (20, 40, 80, 120, 160, 200, 240 µM), GelP (0.14 µM), glycine (3.3 M) in HEPES buffer (50 mM, pH 7.5), $CaCl_2$ (10 mM) and following incubation (40°C, 5 min). Product formation (gelatinamin B) was quantified by UHPLC.

The reverse transpeptidation reaction was analyzed using various concentrations of gelatinamin B (10, 20, 30, 40, 60, 80, and 100 µM) in HEPES buffer (50 mM, pH 7.5) containing $CaCl_2$ (10 mM), glycine (3.3 M), and GelP (0.45 µM). Reactions were incubated (40°C, 1 min), and formation of gelatinamin A was quantified by UHPLC.

#### 1.7 Bioreactor fermentation

Precultures were prepared by inoculating a single colony of *B. gelatini* into tryptic soy broth (TSB, 100 mL). Cultures were incubated with shaking (37°C, 180 rpm) until the optical density at 600 nm ($OD_{600}$) reached approximately 2-3. Four bioreactor fermentations were initially conducted using Infors Minifors II bioreactors (6L working volume). Two batch fermentations (B1 and B2) were performed using TSB (2 L) and TSB (2 L) supplemented with yeast extract (5 g/L), respectively. Two fed-batch fermentations (B3 and B4) were initiated with TSB (2 L) supplemented with yeast extract (5 g/L) and TSB (2 L) supplemented with peptone (12 g/L), respectively. For both fed-batch fermentations, the feed medium consisted of TSB supplemented with peptone (12 g/L). Precultures were used to inoculate each bioreactor to an initial $OD_{600}$ of 0.05. Fermentations were carried out at 37°C, and the pH was maintained at 7.0 by automatic addition of sulfuric acid (0.5 M) or sodium hydroxide (0.5 M). Dissolved oxygen (DO) in the batch fermentations was maintained above 30% by adjusting the air flow (2-4 L/min) while maintaining a fixed agitation speed (500 rpm). For fed-batch fermentations, feeding was initiated when the DO level dropped below 30%. The feed medium was supplied at 10% of the maximum pump capacity (approximately 20 mL/h). A sufficient DO level (> 30% $pO_2$) was maintained by adjusting the air flow (2-5 L/min) and using a constant agitation speed (500 rpm). Additional fed-batch fermentations (B5-B7) were conducted under the same conditions as B4. Samples were collected at various time points throughout the fermentations. Cell growth was monitored by measuring $OD_{600}$, and gelatinamin A titers were quantified using the solid-phase extraction (SPE)-based method described below.

##### 1.8 SPE purification

Gelatinamin produced by bioreactor fermentation was purified using SPE columns (Superclean LC-WCX, 100 mg) mounted on a vacuum manifold. Fermentation broth samples (3 mL) were centrifuged (12000 rpm, 2 min) to remove cells and debris. The resulting supernatant was collected, heated (95°C, 10 min), and centrifuged again (12000 rpm, 2 min). The clarified supernatant was then used for SPE purification.

Prior to sample loading, the SPE column was conditioned with a conditioning buffer (1 mL, 50 mM ammonium formate, 15% MeCN). The flow rate was controlled using the vacuum manifold. Subsequently, the pretreated sample (3 mL) was loaded onto the column to allow binding of gelatinamin. The column was sequentially washed with a wash buffer (1 mL, 50 mM ammonium formate, adjusted to pH 4 and pH 3 with HCl, respectively) to remove impurities. Gelatinamin was then eluted (1 mL, 50 mM ammonium formate adjusted to pH 1.4 with HCl). The eluted fractions were collected and analyzed by UHPLC.

##### 1.9 Substrate specificity of GelP-catalyzed intermolecular transpeptidation

The substrate scope of GelP was evaluated by performing transpeptidation reactions in HEPES buffer (50 mM, pH 7.5) containing $CaCl_2$ (10 mM), gelatinamin A (115 µM), GelP (4.4 µM), and each amino acid at its maximum solubility in water (Table S3). Reactions were incubated with shaking (37°C, 180 rpm, 2 h) and quenched by heating (95°C, 10 min). Reaction products were analyzed by UHPLC and HPLC-MS/MS as described above.

**Table S3.** The maximum soluble concentration in water of all amino acids used in this study

| Amino acid | Concentration (mg/mL, 25°C) |
| --- | --- |
| Gly | 250 |
| Ala | 164 |
| Val | 85 |
| Ile | 41.2 |
| Leu | 24.3 |
| Met | 48 |
| Cys | 280 |
| Pro | 155 |
| Ser | 420 |
| Thr | 97 |
| Asn | 29 |
| Gln | 36 |
| Asp | 7.8 |
| Glu | 8.6 |

| | |
|---|---|
| Lys | 739 |
| Arg | 182 |
| His | 43 |
| Phe | 29 |
| Try | 11.4 |
| Tyr | 0.45 |
| D-Ala | 167 |
| 2-Propargyl-Gly | 10 |
| Leu-$NH_2$ | 25 |
| 3-Amino-1-propanol | 50% (v/v) |

##### 1.10 Transpeptidase activity of GelP variants

Transpeptidation activity of GelP and its variants (F27A, D32A, H118A, D163A, C165A, K192A, E234A, and E286A) was evaluated using gelatinamin A and gelatinamin B as substrates. Reactions with gelatinamin A were carried out (40°C, 5 min) in HEPES buffer (50 mM, pH 7.5) containing $CaCl_2$ (10 mM), substrate (100 µM), enzyme (0.14 µM), and glycine (3.3 M). For gelatinamin B, reactions were performed (40°C, 1 min) under the same buffer conditions with substrate (80 µM) and enzyme (0.45 µM). Reactions were terminated by heating (95°C, 10 min), and products were analyzed by UHPLC.

##### 1.11 Peptide macrocyclization reaction catalyzed by GelP

Peptide macrocyclization reactions were performed in HEPES buffer (50 mM, pH 7.5) containing $CaCl_2$ (10 mM) and GelP (2.3 µM). Reactions were initiated by adding core peptide (117.2 µM), peptide 1a (105.2 µM), peptide 1b-1c (110 µM), peptide 2a-2b (110 µM), peptide 3a (118 µM), or peptide 3b (110 uM) respectively. Reaction mixtures were incubated with shaking (37°C, 180 rpm, for 5, 10, 20, 30, 60, 90, 120, and 180 min). Reactions were terminated by heating (95°C, 3 min), and products were analyzed by HPLC-MS/MS.

### 2. Supporting Results

#### 2.1 Predicted structure and expression of GelP

(a)

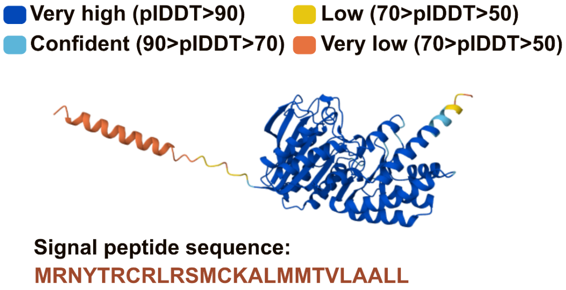


(b)

| Protein type | Other | Signal Peptide (Sec/SPI) | Lipoprotein signal peptide (Sec/SPII) |
| --- | --- | --- | --- |
| Likelihood | 0 | 0.0002 | 0.9998 |

(c)

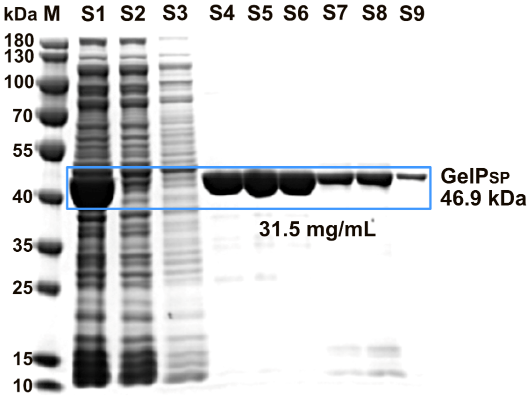


(d)

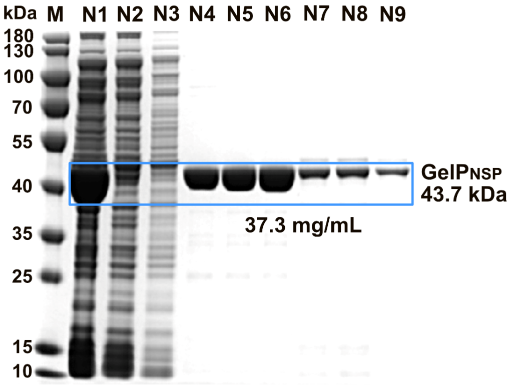


**Figure S1.** Expression of GelP with signal peptide ($GelP_{SP}$) and without signal peptide ($GelP_{NSP}$). (a) AlphaFold 3 prediction of GelP structure with signal peptide consisting of 29 amino acids [1]. (b) Possibilities of signal peptide types for GelP predicted by SignalP 6.0 [2]. (c) SDS-PAGE analysis of purification of $GelP_{SP}$ showing in the elution fractions of S4-S9. (d) SDS-PAGE analysis of purification of $GelP_{NSP}$ showing in the elution fractions of N4-N9.

#### 2.2 Biofermentation of *Brevibacillus gelatini*

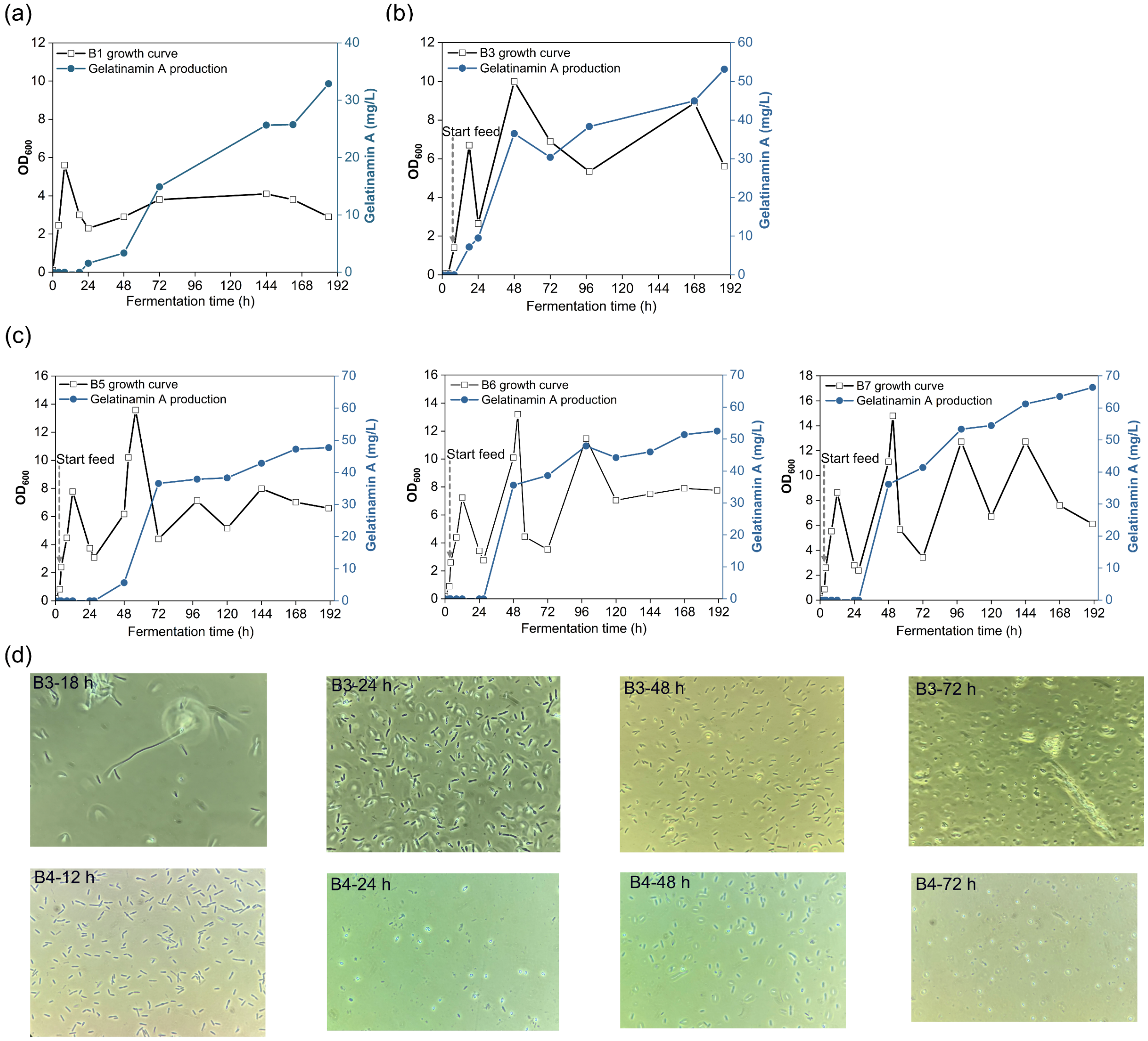


**Figure S2.** Growth curve and time course of gelatinamin A production in (a) batch bioreactor B1 with TSB medium (2 L cultivation volume); (b) fed-batch bioreactor B3 with TSB medium and yeast extract medium (2 L cultivation volume), and (c) fed-batch bioreactor B5-B7 with TSB medium and soybean peptone (2 L cultivation volume), fed with 2 L of TSB and soybean peptone medium. (d) Morphology of *B.gelatini* cells from bioreactors B3 and B4 at different time points detected by microscope at 100× magnification.

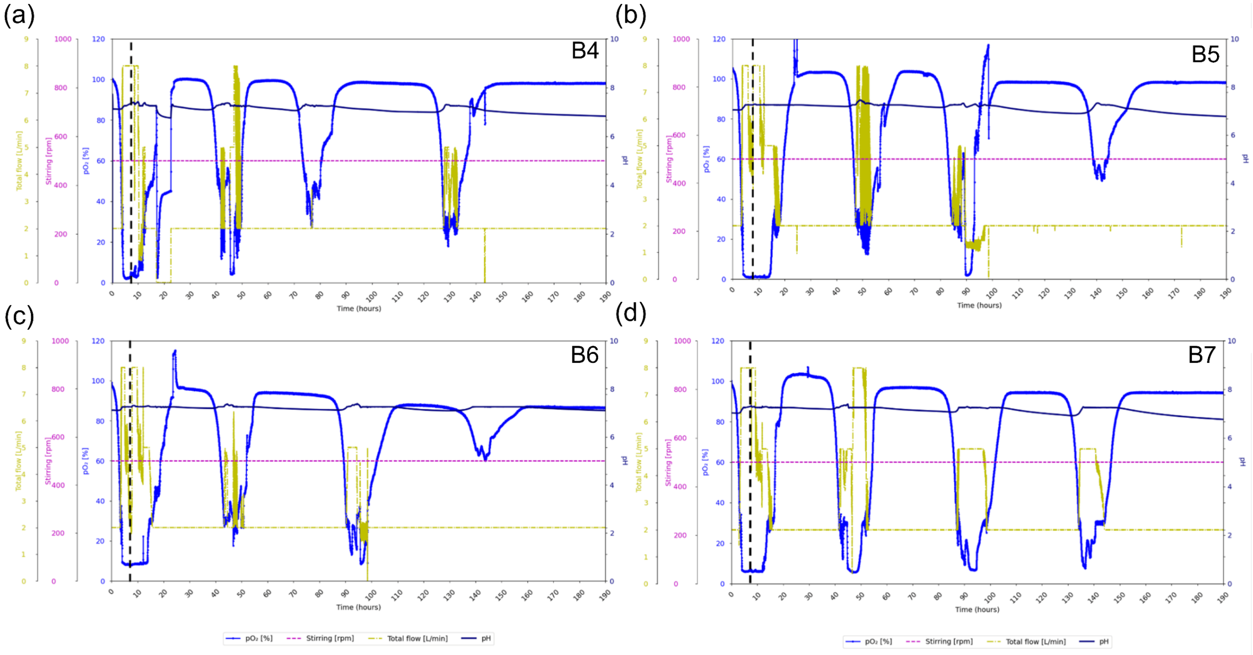


**Figure S3.** Bioreactor (B4-B7) process monitoring profiles for *B.gelatini* fermentations under the same fermentation strategies. (a-d) Time-course profiles of dissolved oxygen ($pO_2$, %), pH, total gas flow rate (L/min), and stirring speed (rpm). The blue line indicates $pO_2$ dynamics, the dark blue line represents pH, the yellow dashed line shows total flow rate, and the magenta dashed line indicates stirring speed. Vertical black dashed lines mark the initiation of feeding.

#### 2.3 Characterization of GelP-catalyzed gelatinamin A transpeptidation

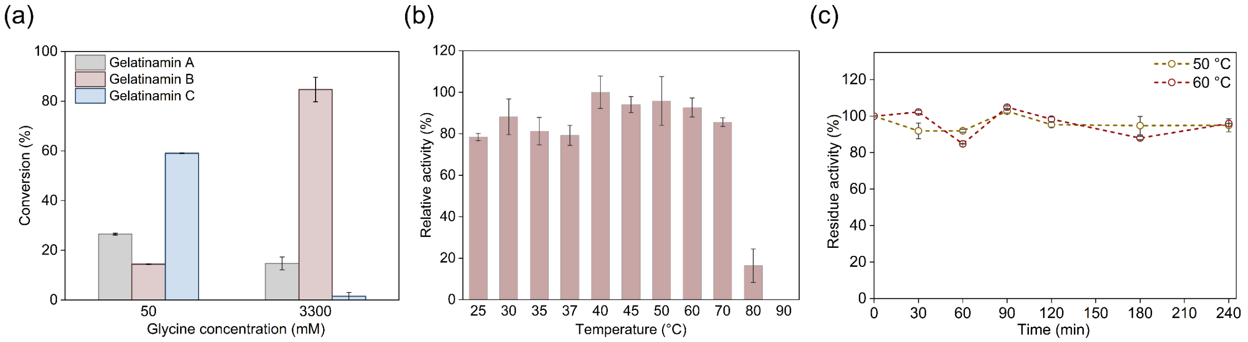


**Figure S4.** (a) The effect of glycine concentration on GelP-catalyzed gelatinamin A transpeptidation. (b) Evaluation of the transpeptidase activity of GelP at different temperatures. (c) Thermal stability of GelP at 50°C and 60°C.

#### 2.4 Elucidation of the GelP substrate-binding mechanism

**Table S4.** Lasso peptide biosynthetic gene clusters (BGCs) encoding clostripain-like transpeptidases from 19 bacterial species.

| Bacterium | NCBI RefSeq assembly | Core peptide sequence | Clostripain-like enzyme |
|---|---|---|---|
| *Brevbacillus gelatini* DSM 100115 | GCF_003710935.1 | AKKSKPGDGKHGRGVKKG | WP_122904684.1 |
| *Paenibacillus sp.* M2 | GCF_046713495.1 | SKKSKPGDGKFGRGVKRG | WP_411735501.1 |
| *Bacillus swezeyi* B-41299 | GCF_047501925.1 | SKKSKPGDGKFGRGVKRG | WP_414556837.1 |
| *Bacillus cereus* TQ-2 | GCF_029866405.1 | AKSGKPGDGKHGKGKRGMKKA | WP_176548486.1 |
| *Bacillus haynesii* EC30O1B-J5 | GCF_026795305.1 | SKKSKPGDGKFGRGVKRG | WP_268346191.1 |
| *Paenibacillus sp. FSL* R5-808 | GCF_000517885.1 | AKKNKPGDGKNGLGVKKG | WP_051449330.1 |
| *Paenibacillus alvei* | GCF_900519125.1 | AKKNSPGDGLNGHGVKKG | WP_172619402.1 |
| *Bacillus thuringiensis* DE0141 | GCF_007678925.1 | AKSGKPGDGKHGKGKRGMKKA | WP_170933808.1 |
| *Bacillus paralicheniformis* IH3 | GCF_020564665.1 | SKKSKPGDGKFGRGVKRG | WP_095291389.1 |
| *Bacillus thuringiensis* B6 | GCF_036621275.1 | AKTKKPGDGTRAKGVRRR | WP_332282164.1 |
| *Bacillus licheniformis* CCASU-B18 | CP157373 | SKKSKPGDGKFGRGVKRG | XBM34448.1 |
| *Bacillus wiedmannii* BD-427 | GCF_036216245.1 | AKTKKPGDGTRAKGVRRR | WP_327974416.1 |
| *Xenorhabdus innexi* DSM16336 | GCF_002632485.1 | RKKSSPGDGLHARGIRRG | WP_169923523.1 |
| *Xenorhabdus bovienii* MC-235-E-2016 | GCF_028863165.1 | RKKSSPGDGTHARGVRRG | WP_274719345.1 |
| *Xenorhabdus budapestensis* C-7-2 | GCF_017743015.1 | RRGLRPGDGVNGRGFRRG | WP_209027935.1 |
| *Photorhabdus laumondii* DJC | GCF_003343225.1 | RKKAAPADGMHARGVRRG | WP_158536429.1 |
| *Photorhabdus Africana* CRI-LC | GCF_035181445.1 | RKKAAPADGMHARGVRRG | WP_323838119.1 |

| | | | |
|---|---|---|---|
| *Photorhabdus sp.* RW14-16 | GCF_963887965.1 | RKKAAPADGMHARGVRRG | WP_165577331.1 |
| *Photorhabdus caribbeanensis* | GCF_018448885.1 | RKKSSPGDGTHARGIRRG | WP_214052694.1 |

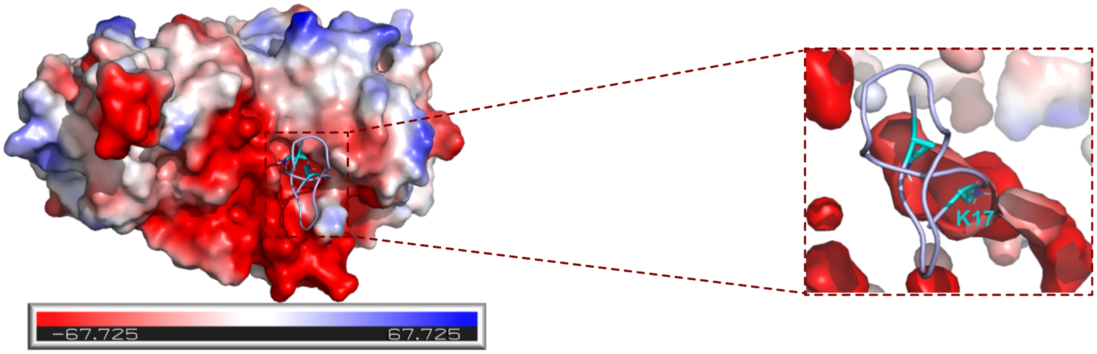


**Figure S5.** Electrostatic surface of GelP docked with gelatinamin B by HADDOCK[3], highlighting the negatively charged cavity for binding K17 of gelatinamin B.

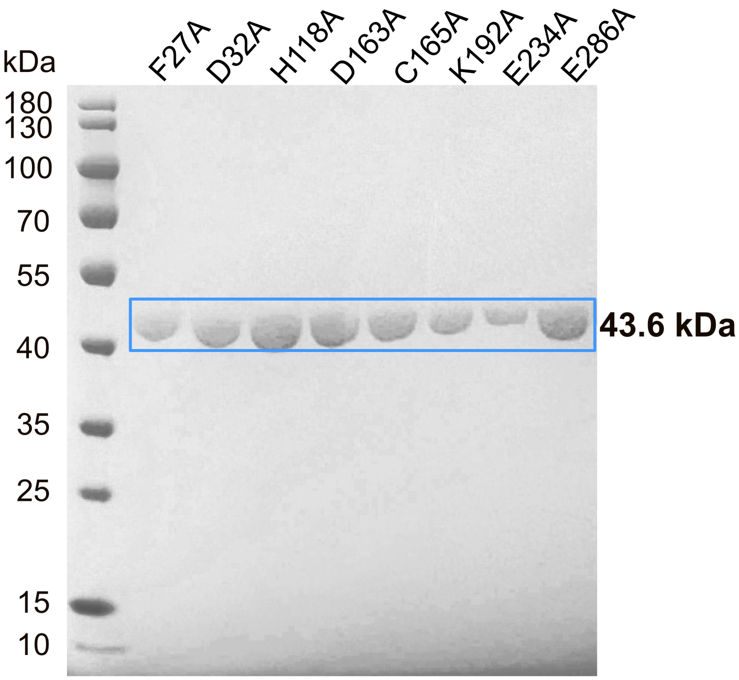


**Figure S6.** SDS-PAGE analysis of expression and purification of GelP mutants, including F27A, D32A, H118A, D163A, C165A, K192A, E234A, and E286A.

#### 2.5 GelP-catalyzed macrocyclization of diverse linear peptide substrates

**Table S5.** Products of GelP-catalyzed linear peptide macrocyclization reaction

| | **Core peptide: AKKSKPGDGKHGRGVKKG** | |
|---|---|---|
| **Product** | **Sequence** | **Deconvoluted Mass** |
| Product A | AKKSKPGDGKHGRGVKK 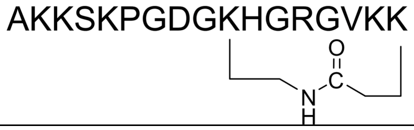 | 1759.03 (-1.0 ppm) |
| Byproduct B | AKKSKPGDGKHGRGVKK | 1777.04 (-1.0 ppm) |
| Byproduct C | AKKSKPGDGKHGRGVK 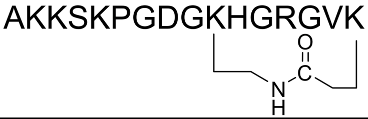 | 1630.94 (-2.0 ppm) |
| Byproduct D | AKKSKPGDGKHGRGVK | 1648.95 (-1.0 ppm) |
| Byproduct E | SKPGDGKHGRGVKK | 1449.82 (-1.8 ppm) |
| Byproduct F | KSKPGDGKHGRGVK 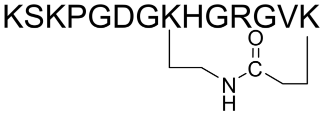 | 1431.80 (-2.0 ppm) |
| Byproduct G | AKKSKPGDGKHGR 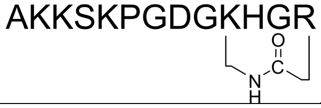 | 1346.75 (-2.1 ppm) |
| Byproduct H | SKPGDGKHGRGVK 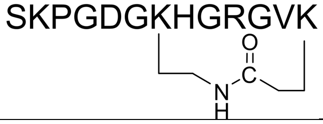 | 1303.71 (-1.7 ppm) |
| | **Peptide 1a: ARHSKPGDGRHGRGVKKG** | |
| Product 1a | ARHSKPGDGRHGRGVKK 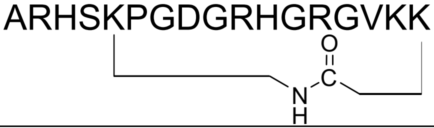 | 1824.02 (4.3 ppm) |
| Byproduct | ARHSKPGDGRHGRGVKK | 1842.03 (3.9 ppm) |
| Byproduct | ARHSKPGDGRHGR 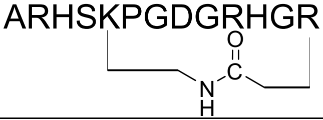 | 1411.74 (4.0 ppm) |
| | **Peptide 1b: ASRKVKKG** | |
| Product 1b | ASRKVKK 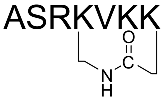 | 797.52 (-2.0 ppm) |
| | **Peptide 1c: AHKRGVKKG** | |

| | | |
|---|---|---|
| Product 1c | 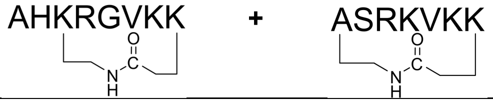  | 904.57 (-1.9 ppm) |
| | **Peptide 1d: AKHSRPGDGRHGRGVKKG** | |
| Product 1d | 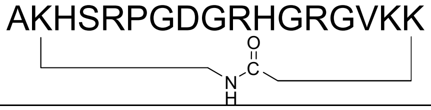  | 1824.00 (-2.4 ppm) |
| | **Peptide 2a: GARHKG** | |
| Product 2a | 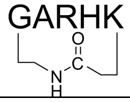  | 549.31 (-2.0 ppm) |
| | **Peptide 2b: GHGRGVHKG** | |
| Product 2b | 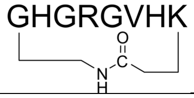  | 828.45 (-1.9 ppm) |
| | **Peptide 3a: SGCRKVHLGPRGSRKG** | |
| Product 3a | 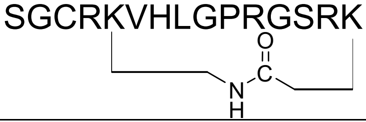  | 1618.90 (1.6 ppm) |
| | **Peptide 3b: AHKRGVARG** | |
| Product 3b | 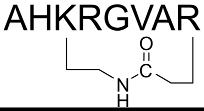  | 875.52 (-2.1 ppm) |

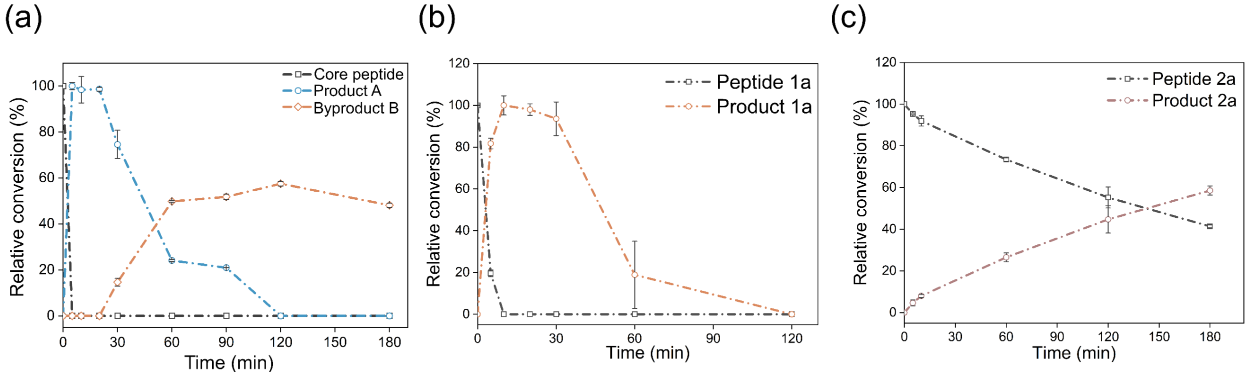


**Figure S7.** Time course of GelP-catalyzed peptide macrocyclization and product formation of (a) core peptide, (b) peptide 1a macrocyclization, and (c) peptide 2a.

#### 2.6 MS/MS of gelatinamin variants

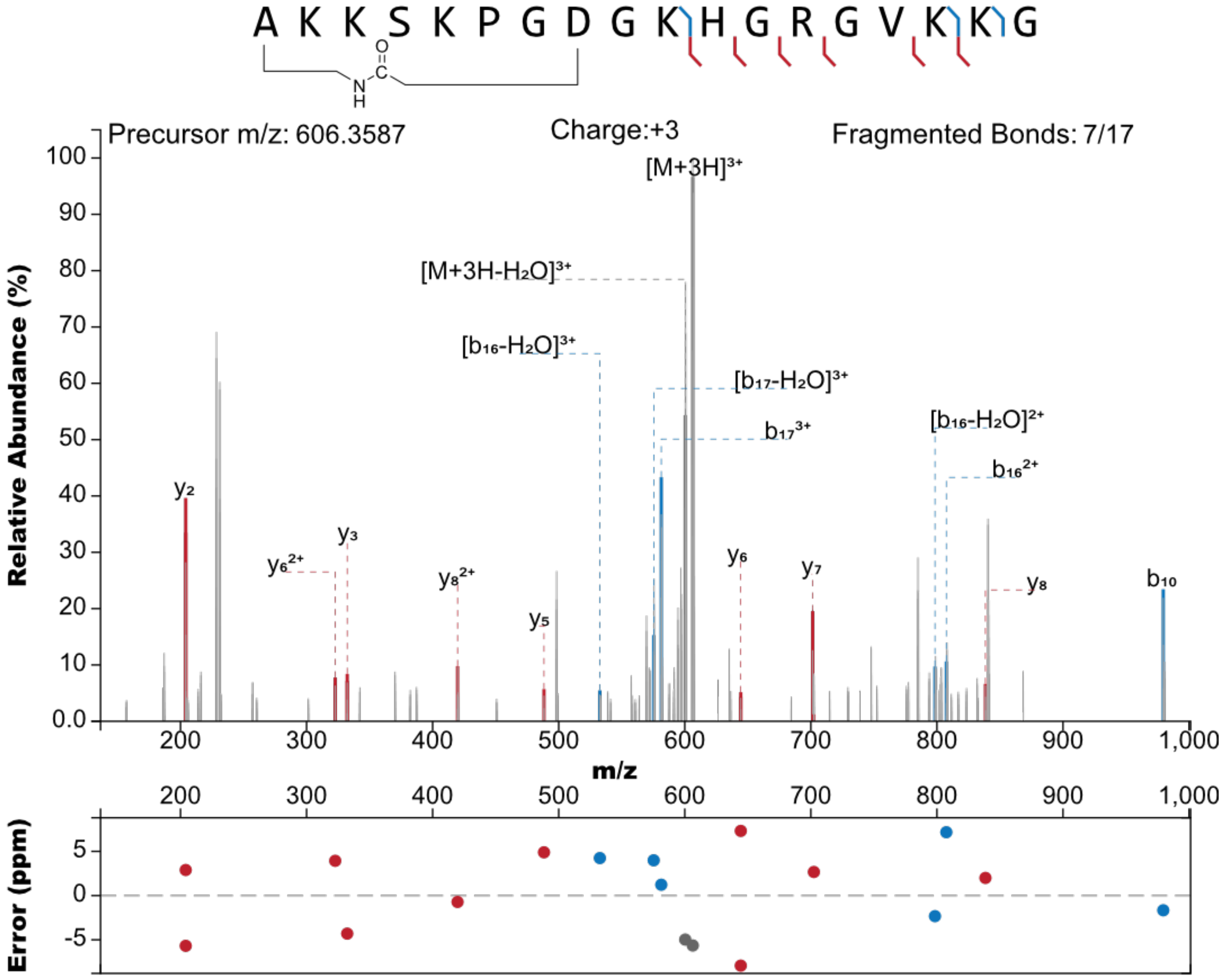


**Figure S8.** MS/MS spectra of gelatinamin B ($[M+3H]^{3+}$) obtained from gelatinamin A transpeptidation with glycine catalyzed by GelP.

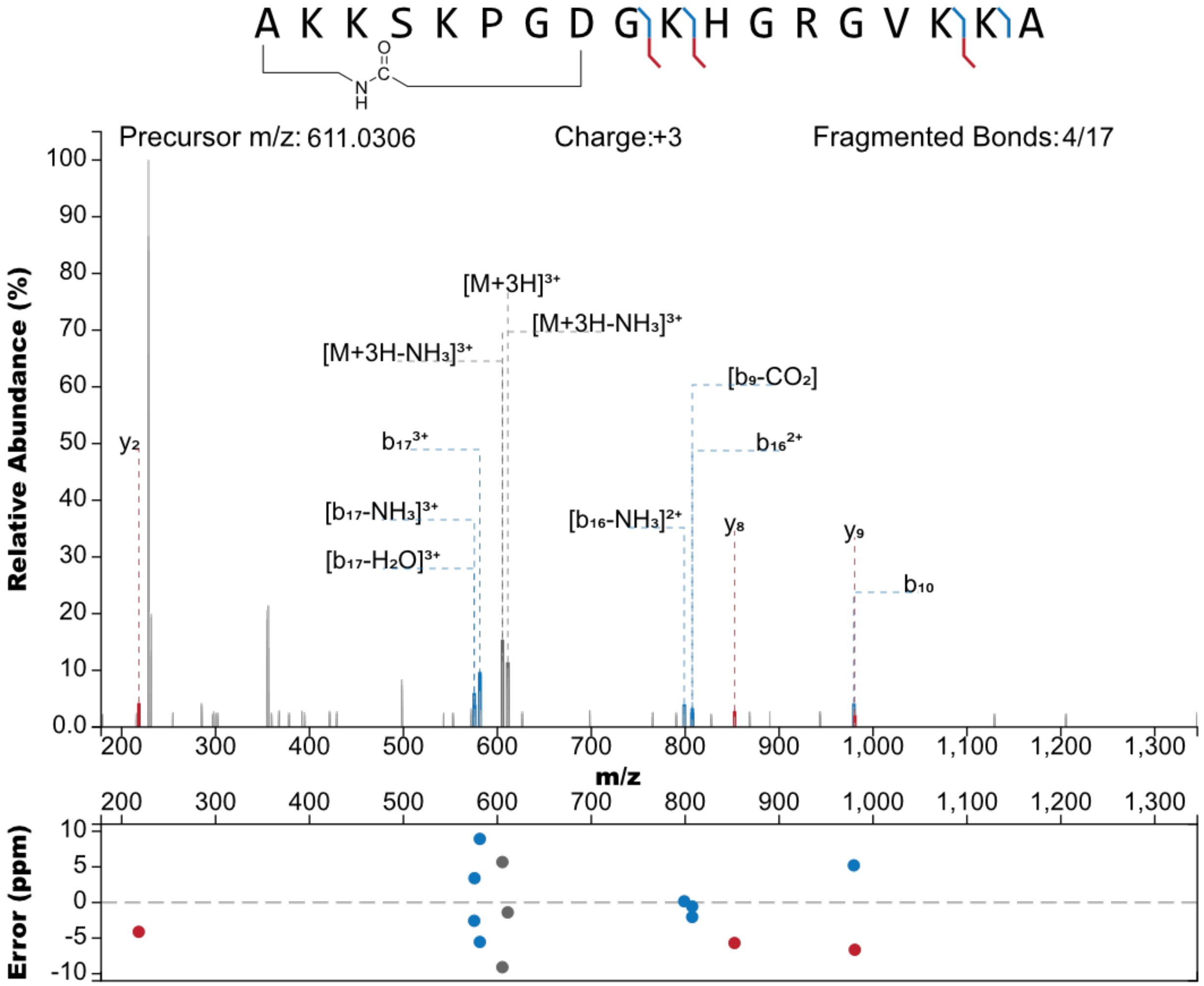


**Figure S9.** MS/MS spectra of gelatinamin_A ($[M+3H]^{3+}$) obtained from gelatinamin A transpeptidation with alanine catalyzed by GelP.

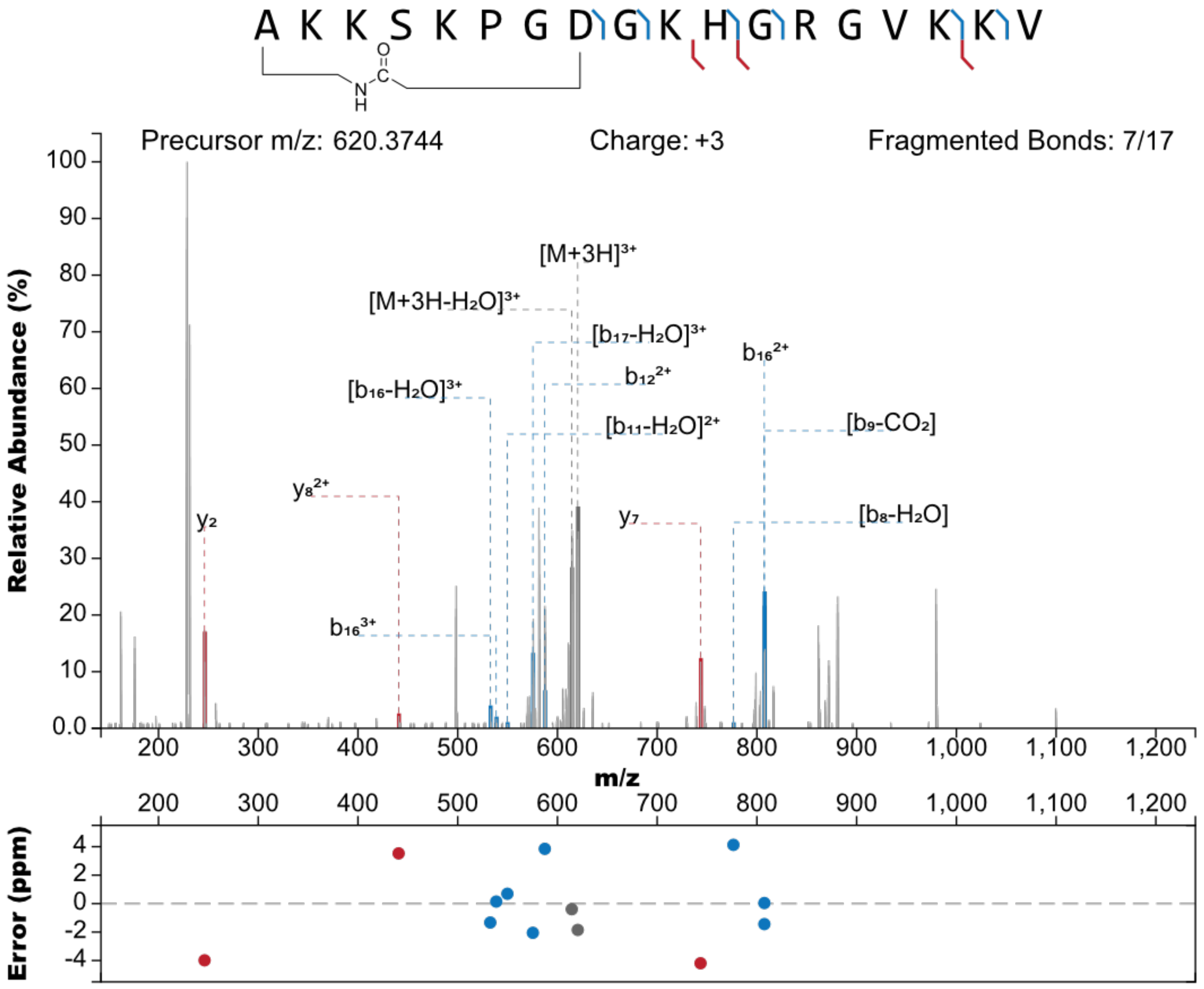


**Figure S10.** MS/MS spectra of gelatinamin_V ($[M+3H]^{3+}$) obtained from gelatinamin A transpeptidation with valine catalyzed by GelP.

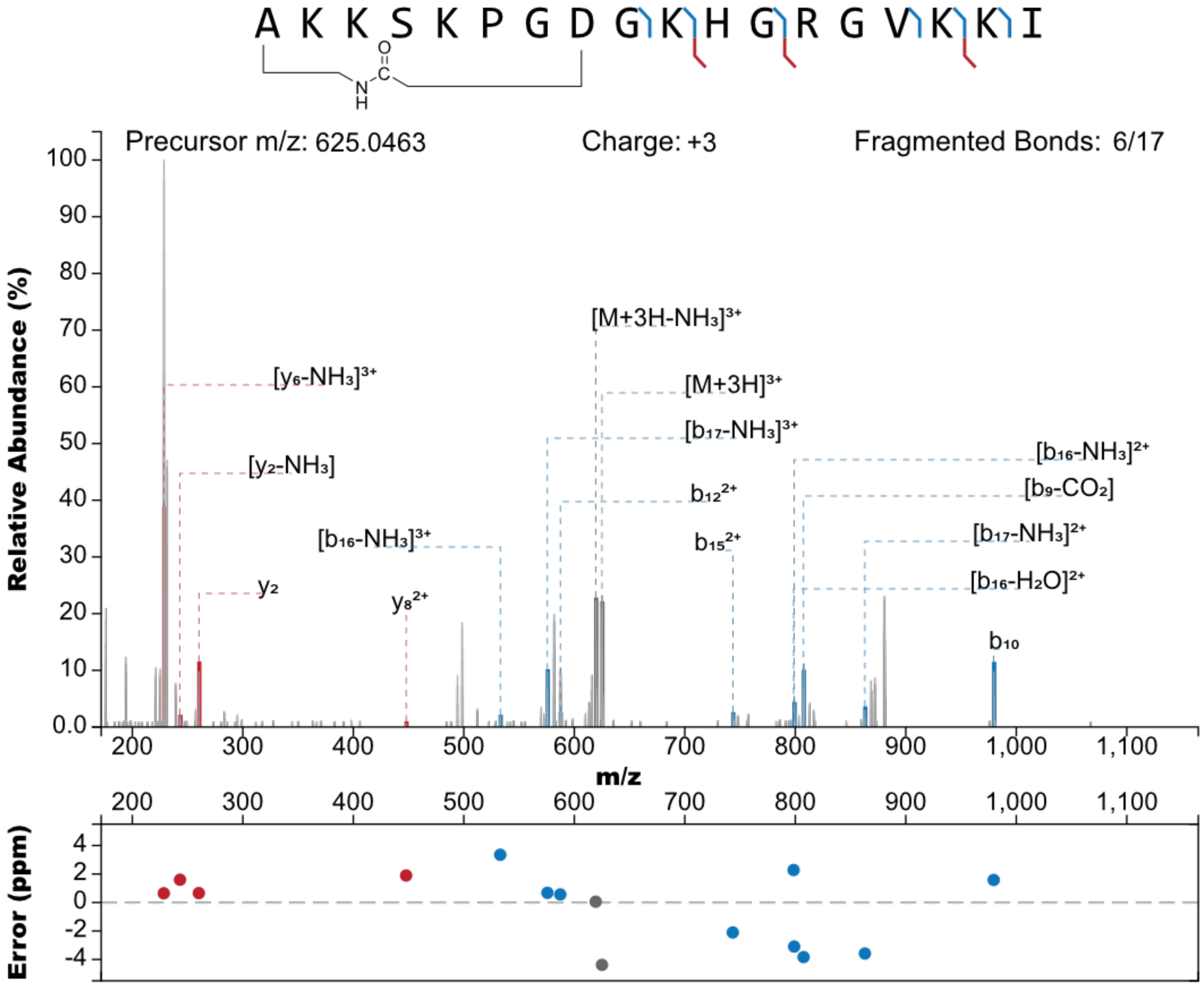


**Figure S11.** MS/MS spectra of gelatinamin_I ($[M+3H]^{3+}$) obtained from gelatinamin A transpeptidation with isoleusine catalyzed by GelP.

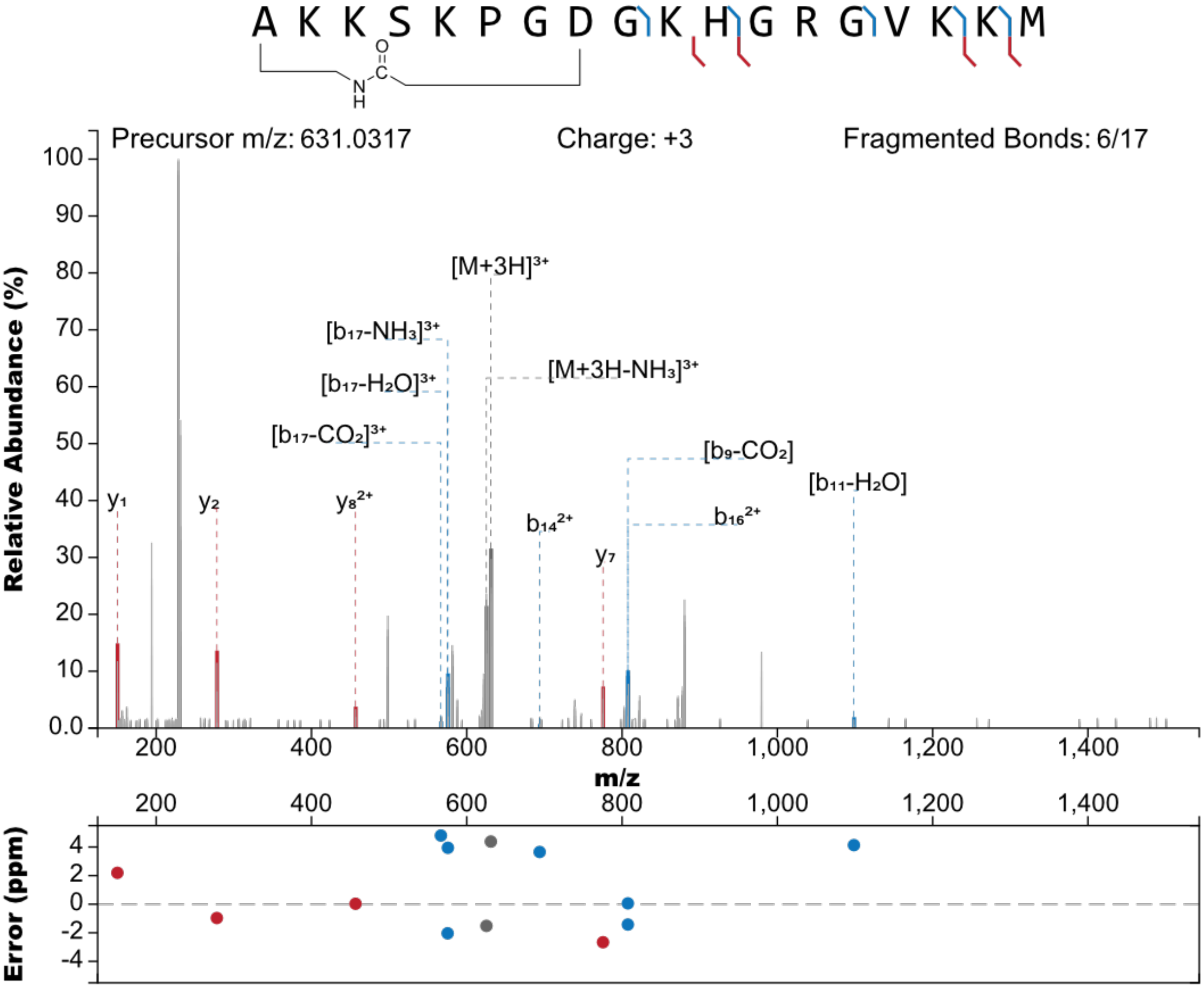



**Figure S12.** MS/MS spectra of gelatinamin_M ($[M+3H]^{3+}$) obtained from gelatinamin A transpeptidation with methionine catalyzed by GelP.

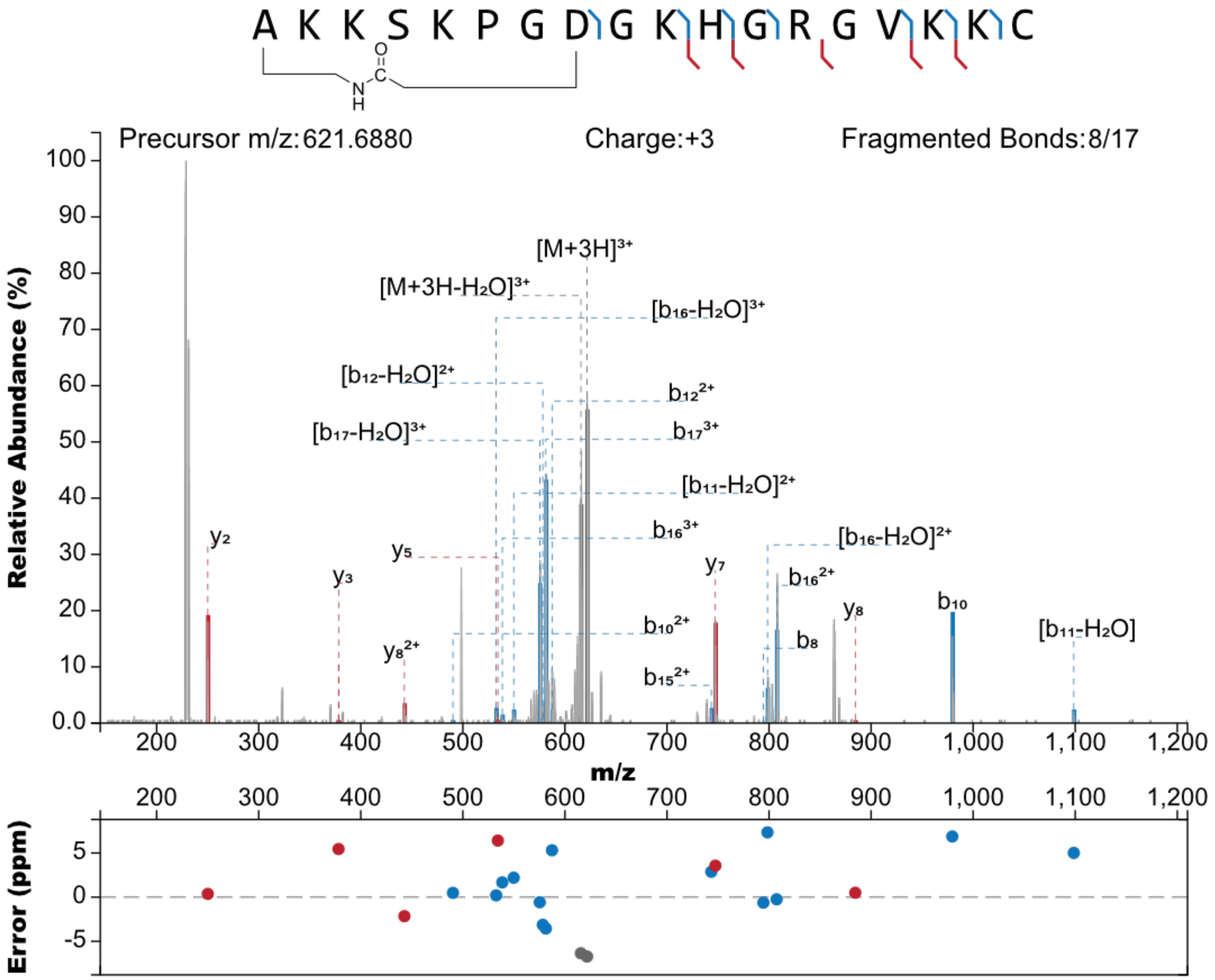


**Figure S13.** MS/MS spectra of gelatinamin_C ($[M+3H]^{3+}$) obtained from gelatinamin A transpeptidation with cysteine catalyzed by GelP.

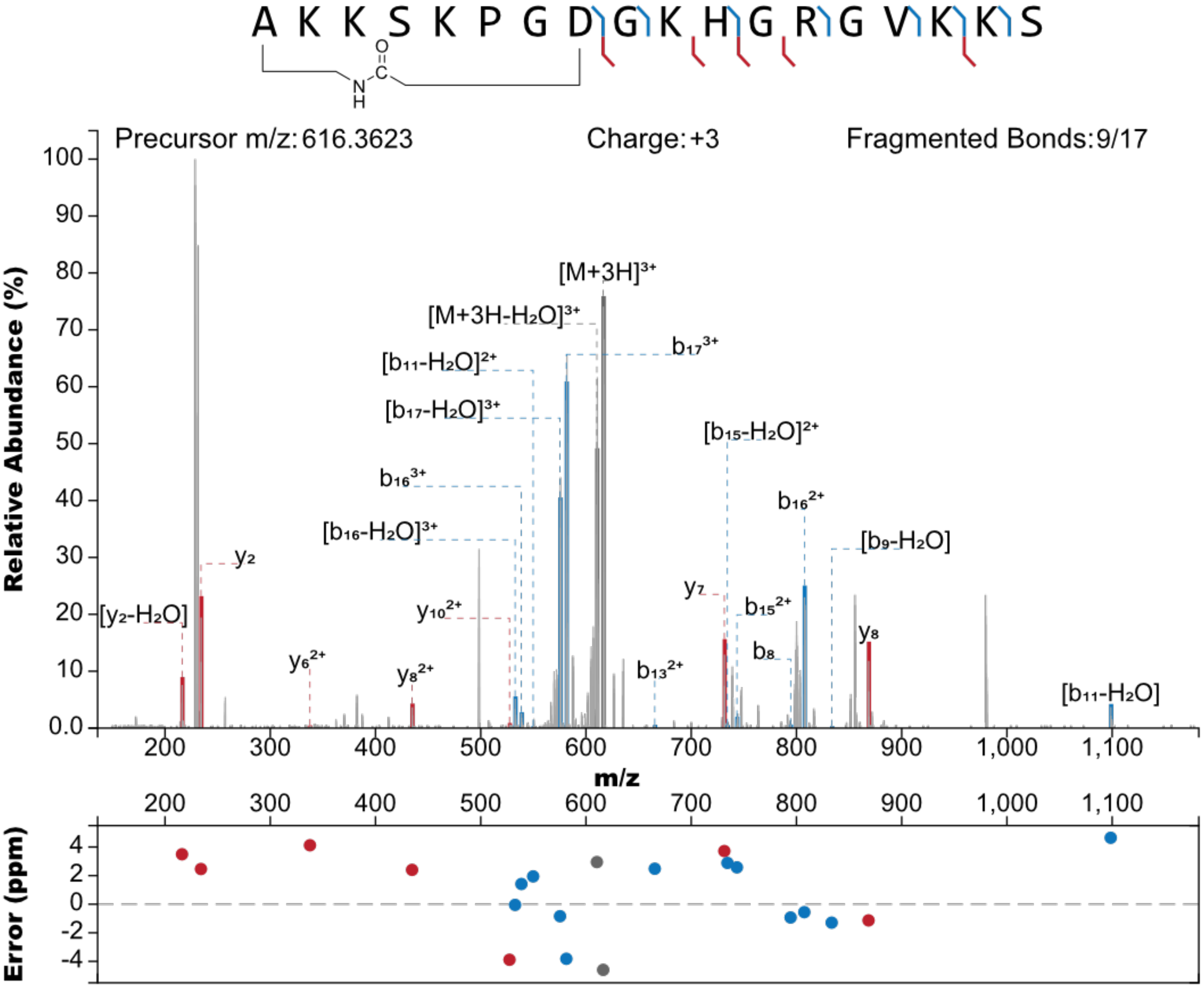


**Figure S14.** MS/MS spectra of gelatinamin_S ($[M+3H]^{3+}$) obtained from gelatinamin A transpeptidation with serine catalyzed by GelP.

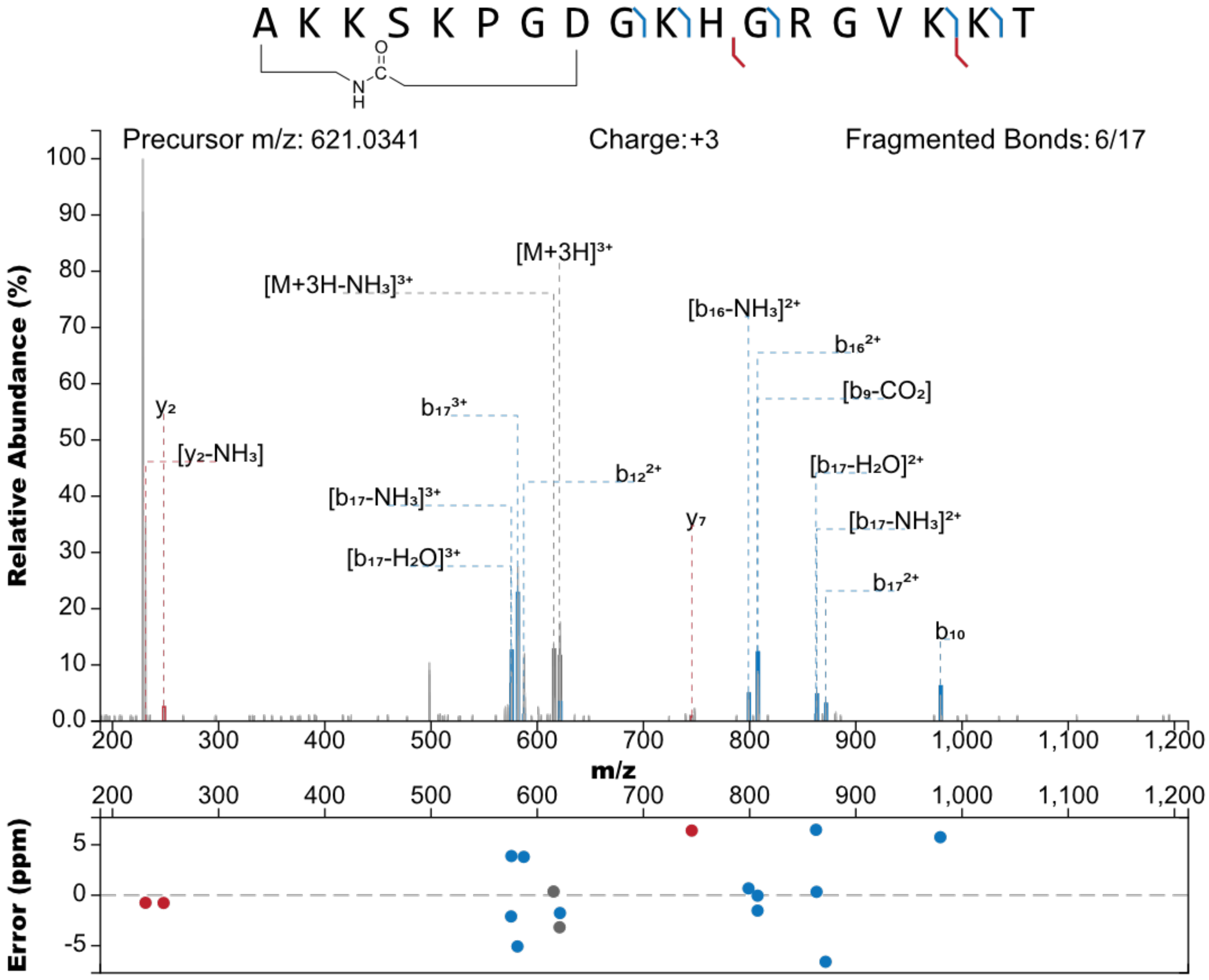


**Figure S15.** MS/MS spectra of gelatinamin_T ($[M+3H]^{3+}$) obtained from gelatinamin A transpeptidation with threonine catalyzed by GelP.

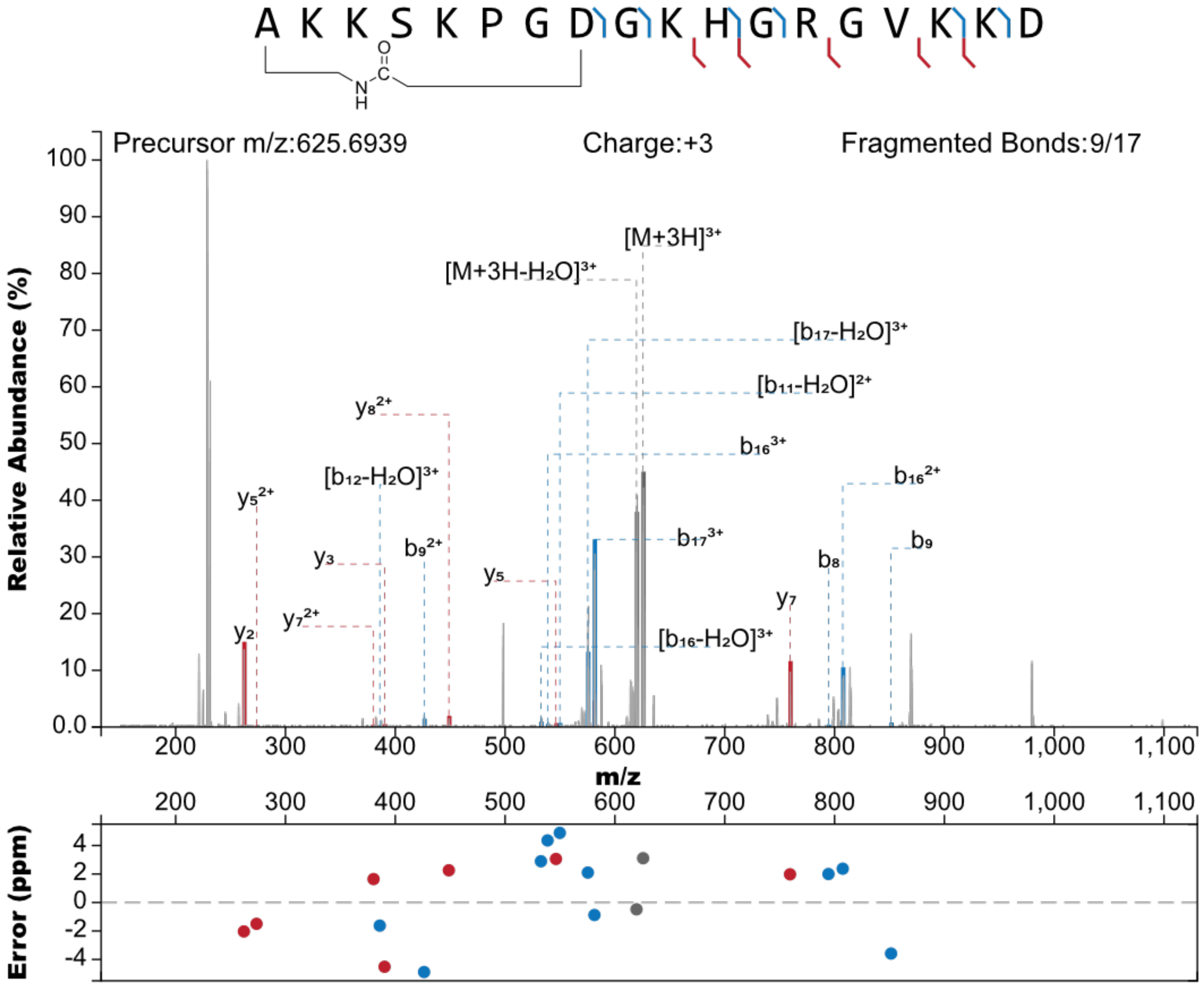


**Figure S16.** MS/MS spectra of gelatinamin_D ($[M+3H]^{3+}$) obtained from gelatinamin A transpeptidation with aspartic acid catalyzed by GelP.

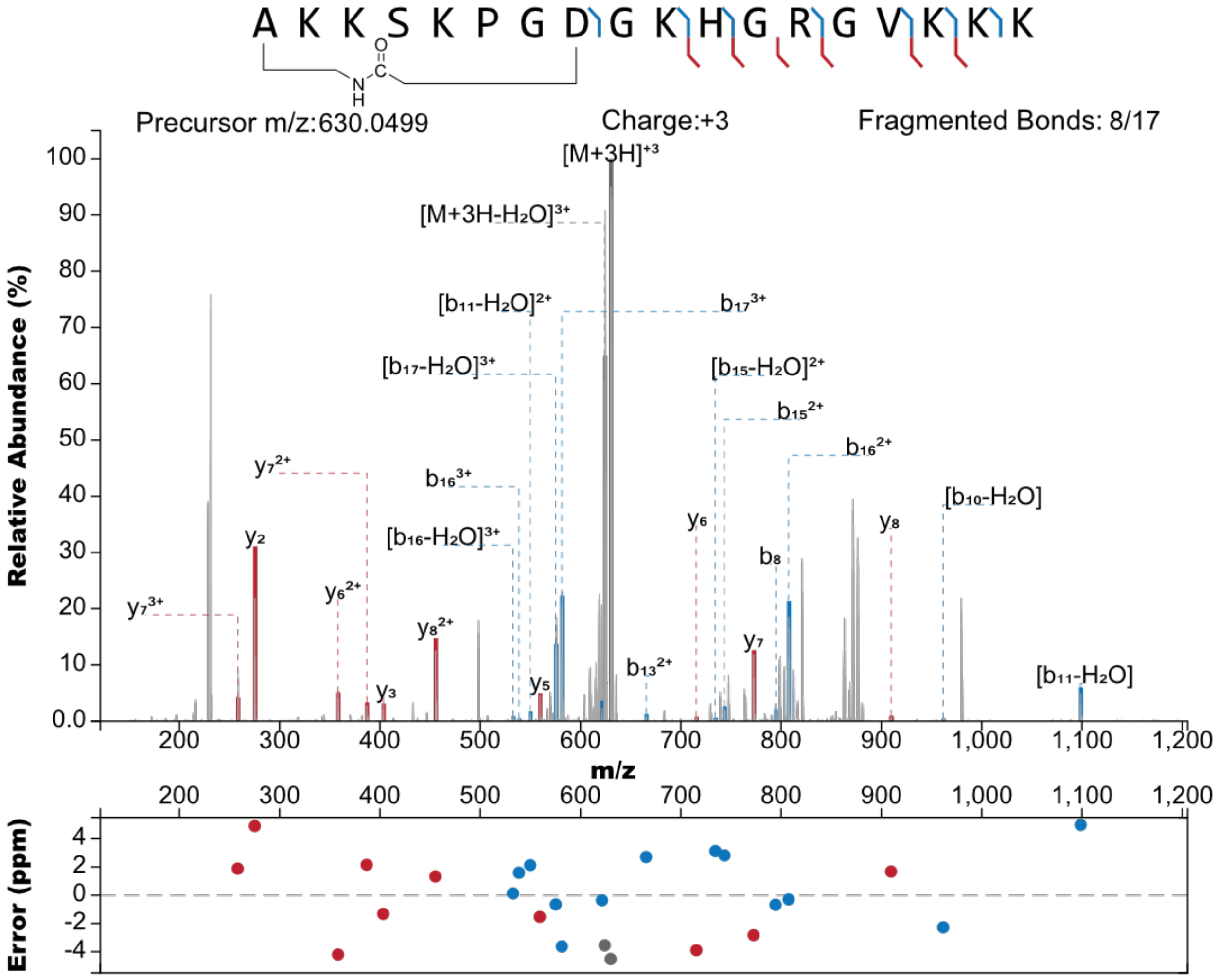


**Figure S17.** MS/MS spectra of gelatinamin_K ($[M+3H]^{3+}$) obtained from gelatinamin A transpeptidation with lysine catalyzed by GelP.

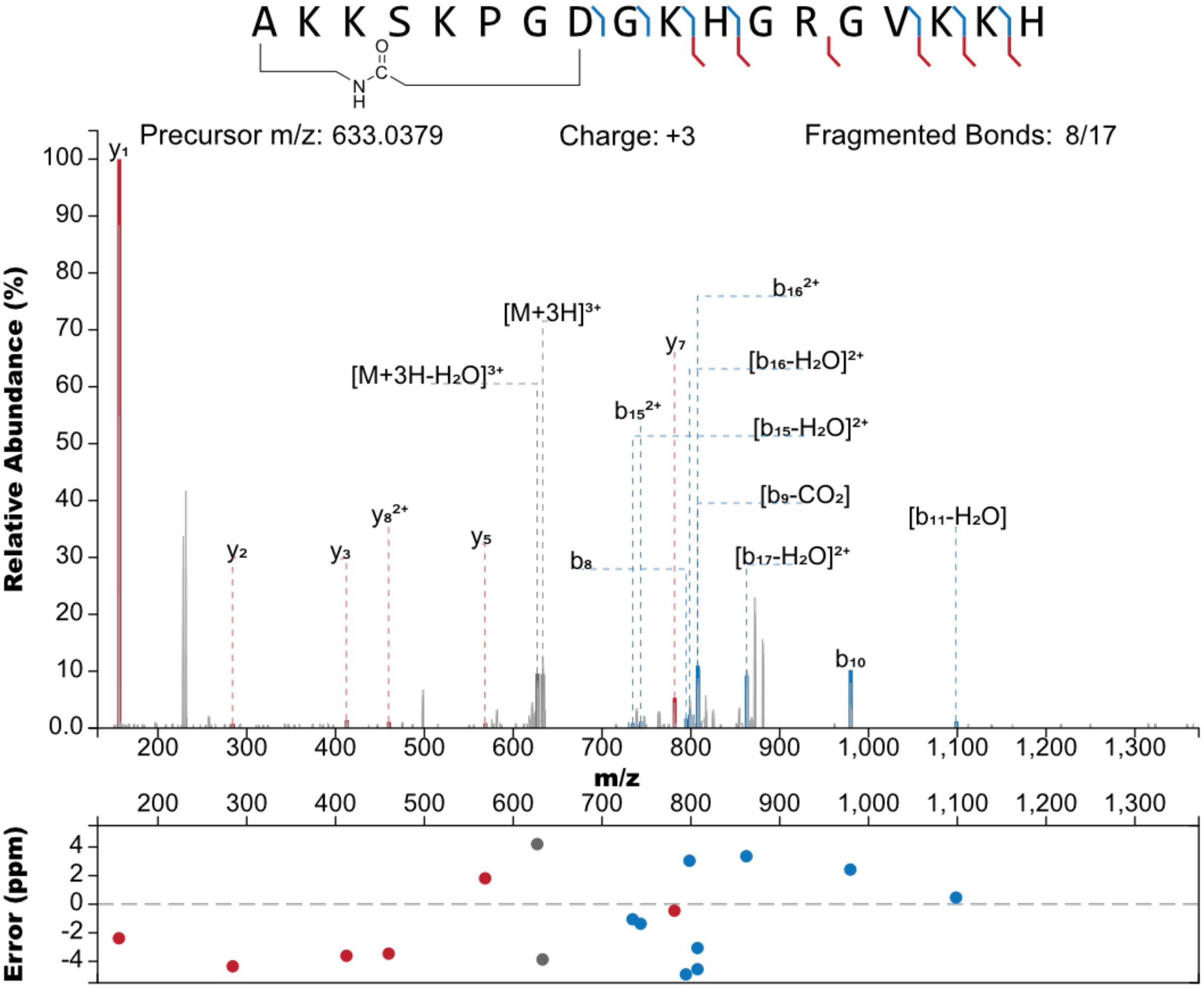


**Figure S18.** MS/MS spectra of gelatinamin_H ($[M+3H]^{3+}$) obtained from gelatinamin A transpeptidation with histidine catalyzed by GelP.

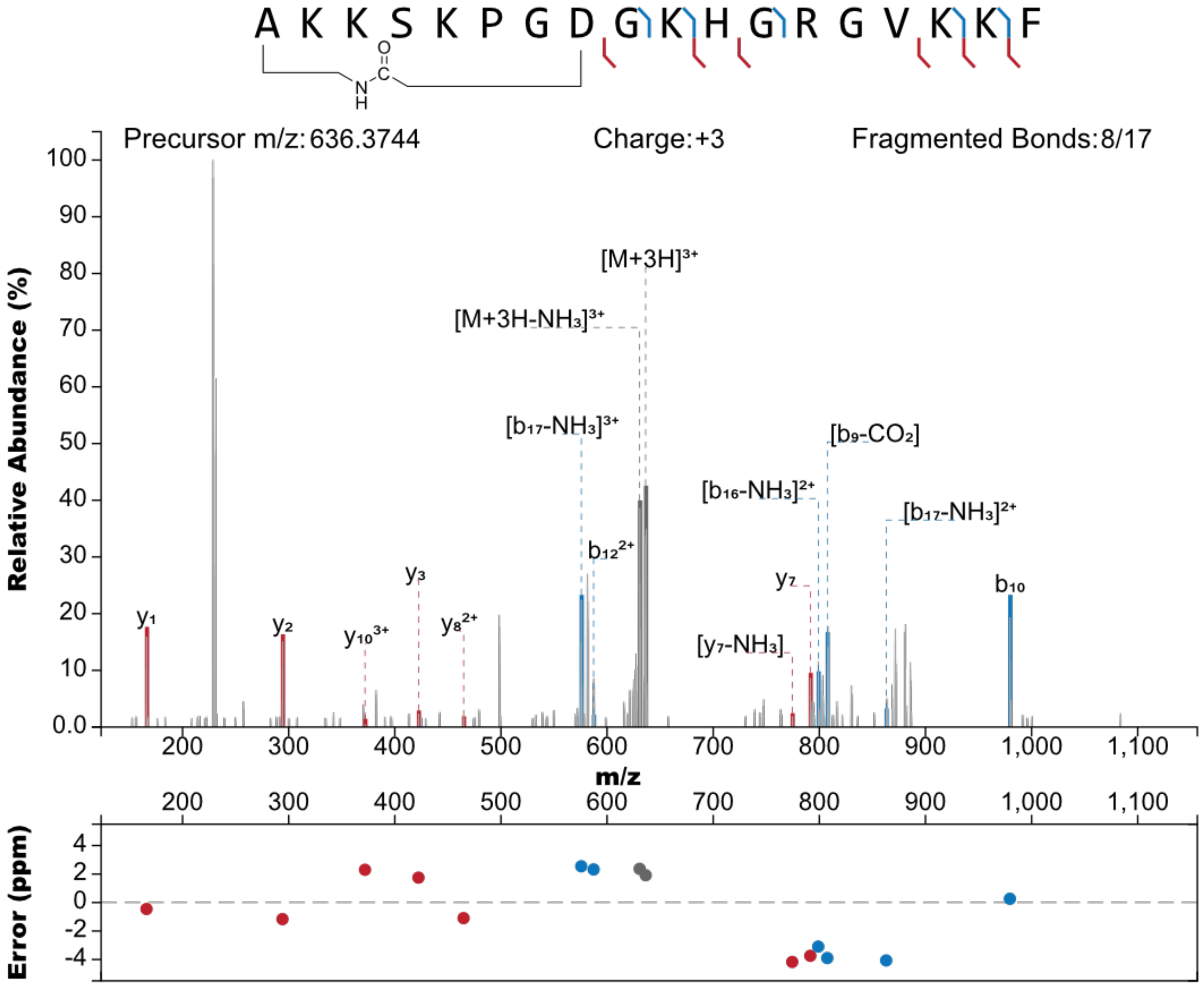


**Figure S19.** MS/MS spectra of gelatinamin_F ($[M+3H]^{3+}$) obtained from gelatinamin A transpeptidation with phenylalanine catalyzed by GelP.

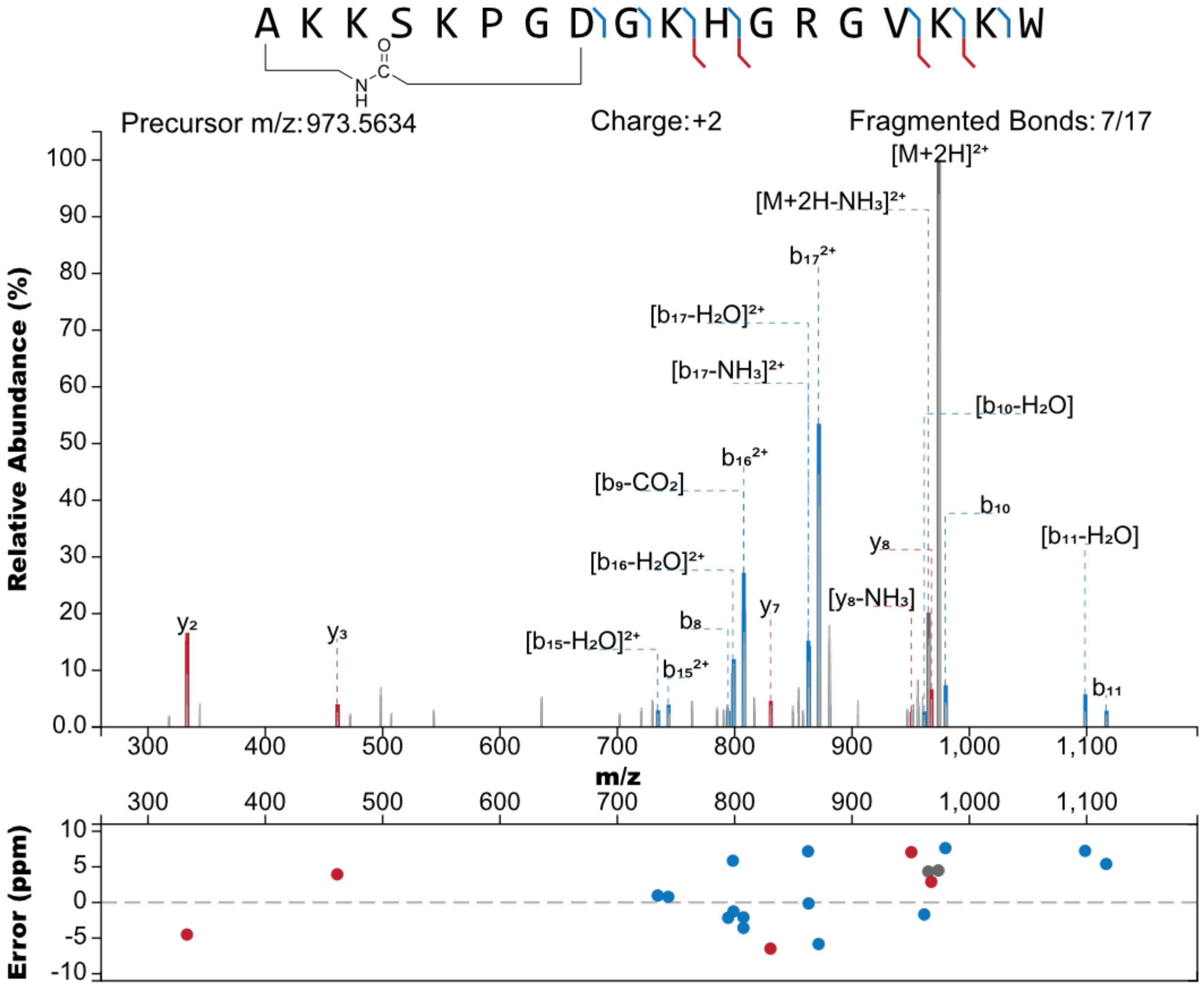


**Figure S20.** MS/MS spectra of gelatinamin_W ($[M+2H]^{2+}$) obtained from gelatinamin A transpeptidation with tryptophan catalyzed by GelP.

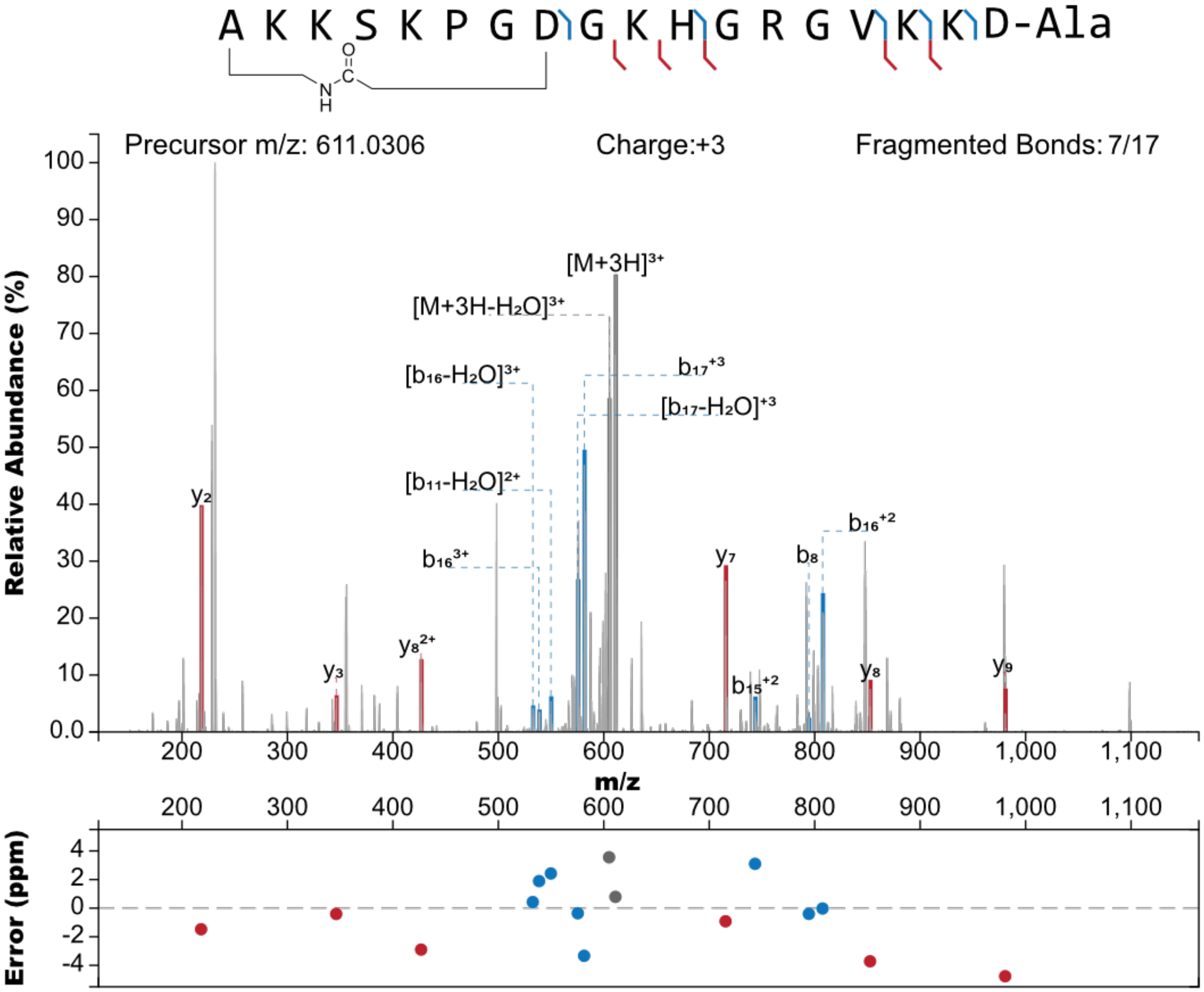


**Figure S21.** MS/MS spectra of gelatinamin_A ($[M+3H]^{3+}$) obtained from gelatinamin A transpeptidation with D-alanine catalyzed by GelP.

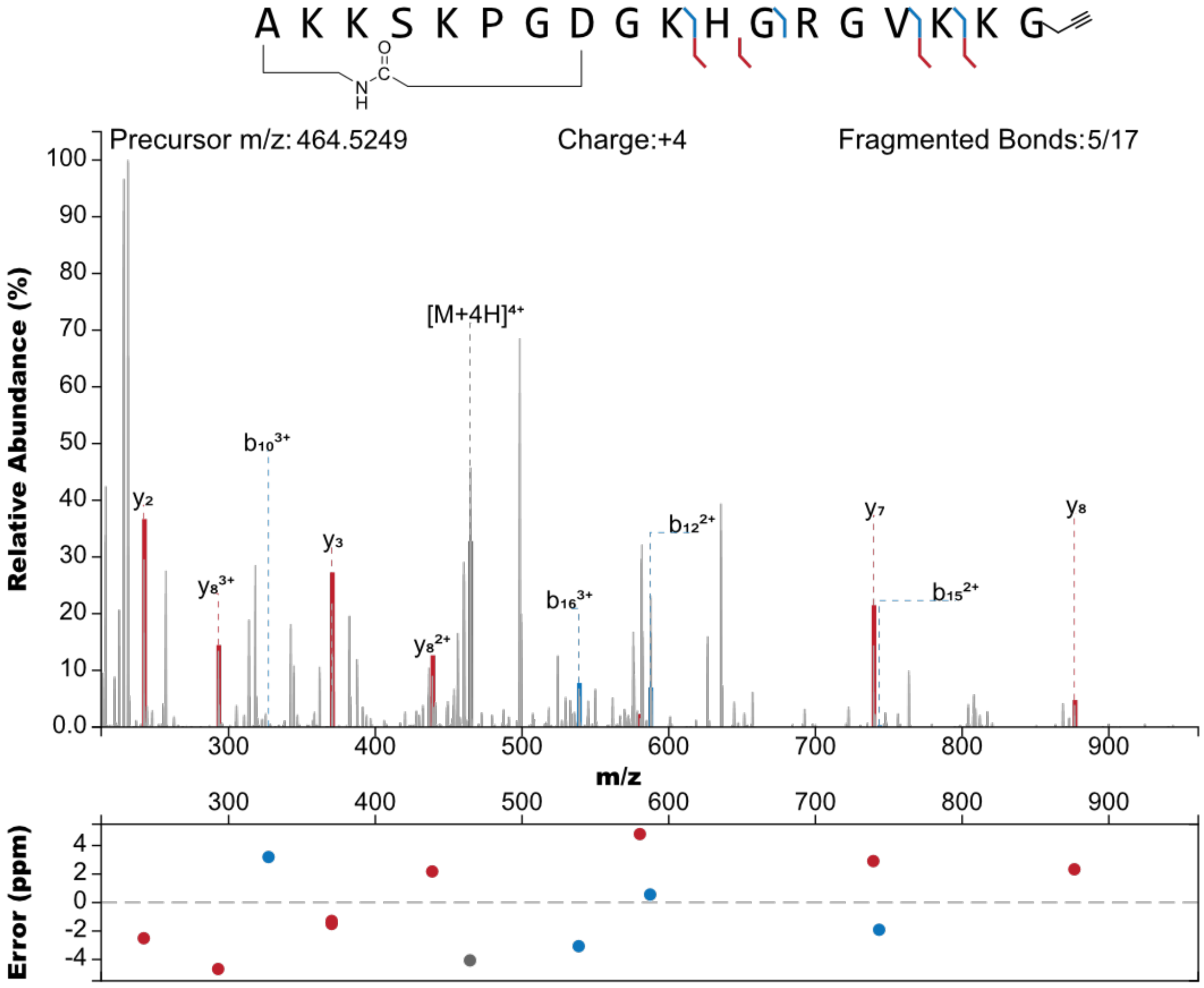


**Figure S22.** MS/MS spectra of gelatinamin_Propargyl_G ($[M+4H]^{4+}$) obtained from gelatinamin A transpeptidation with 2-propargylglycine catalyzed by GelP.

#### 2.7 MS/MS of products from GelP-catalyzed peptide macrocyclization

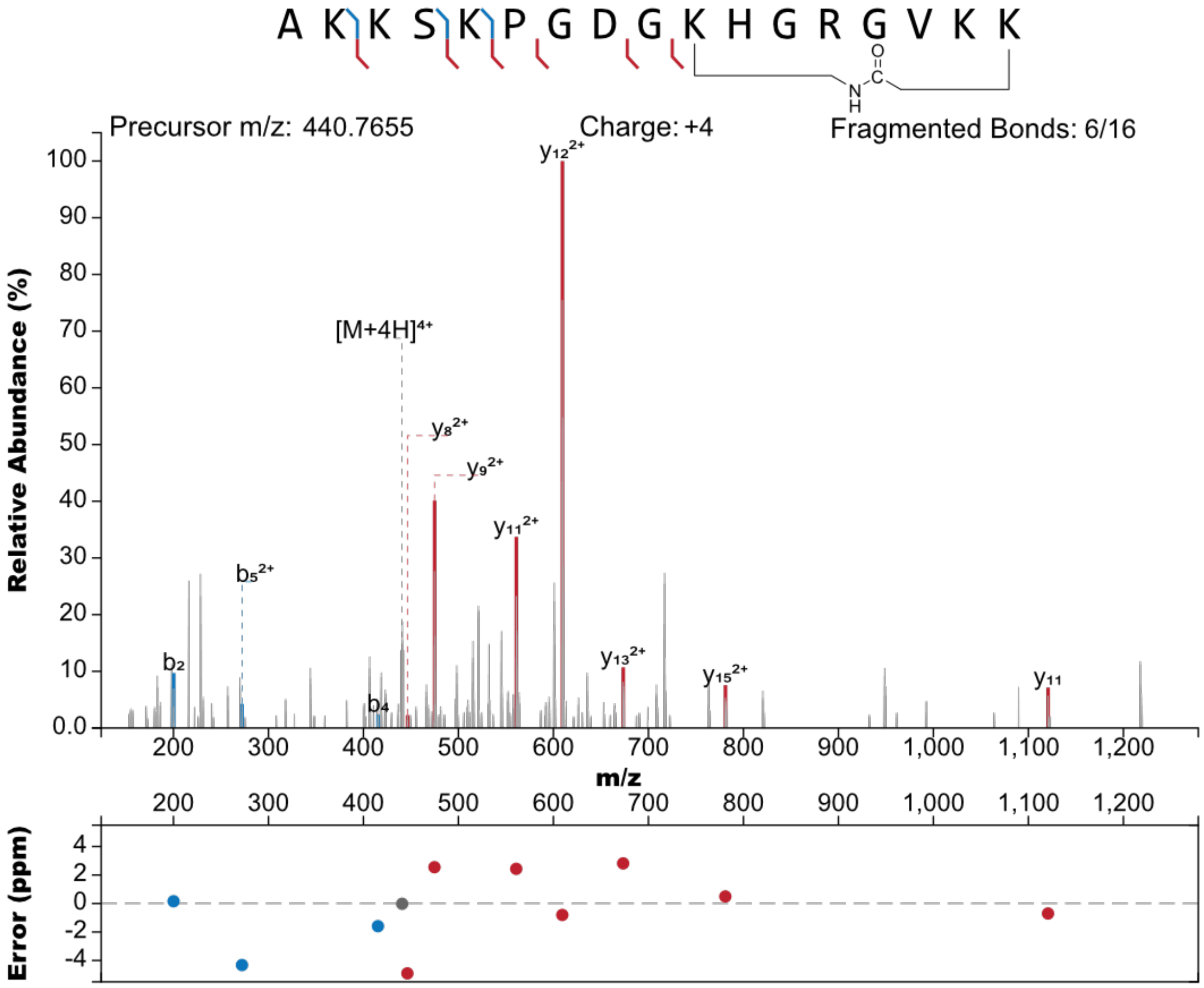



**Figure S23.** MS/MS spectra of Product A ($[M+3H]^{3+}$) produced from core peptide macrocyclization reaction catalyzed by GelP.

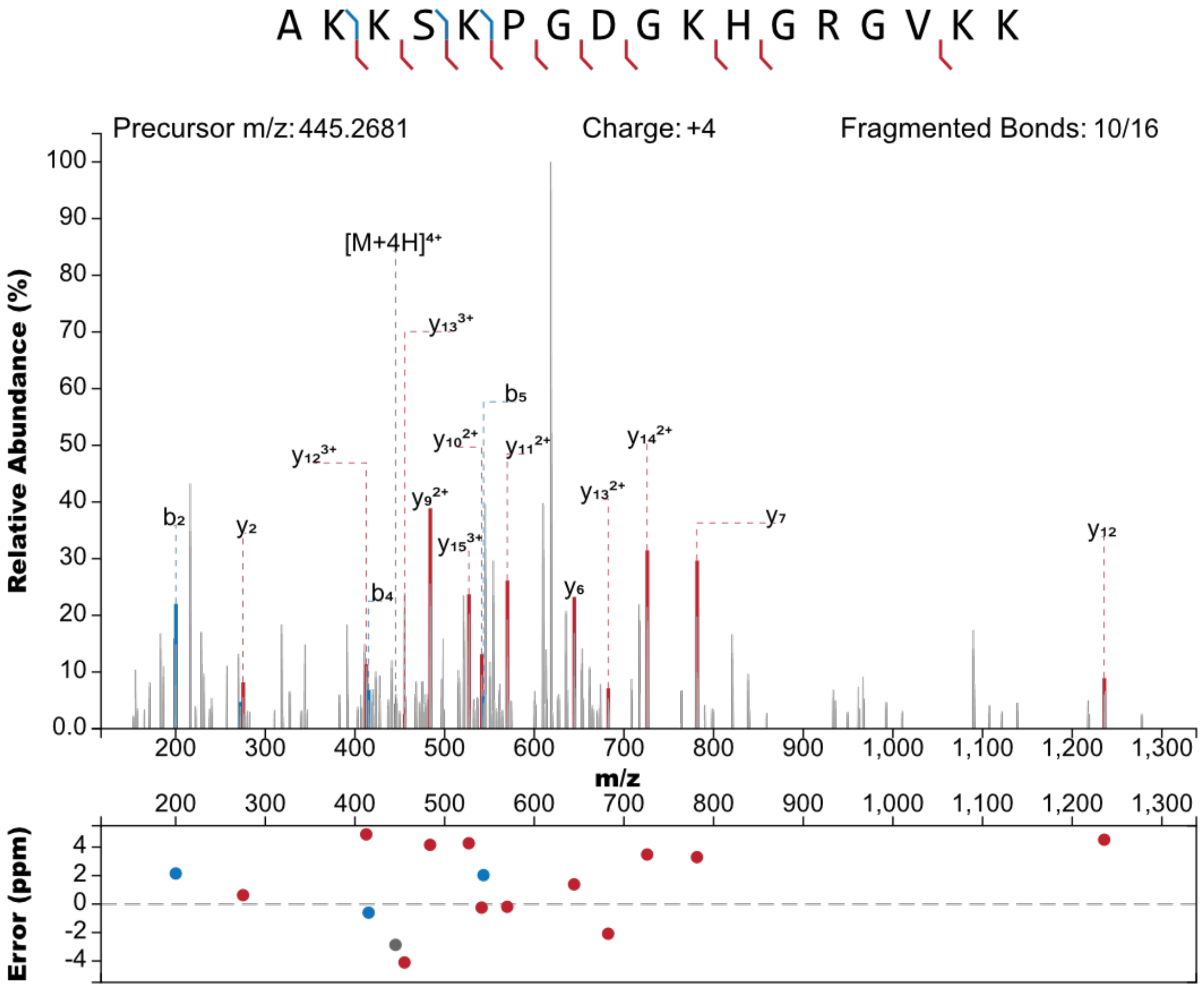


**Figure S24.** MS/MS spectra of byproduct B ($[M+4H]^{4+}$) produced from core peptide macrocyclization reaction catalyzed by GelP.

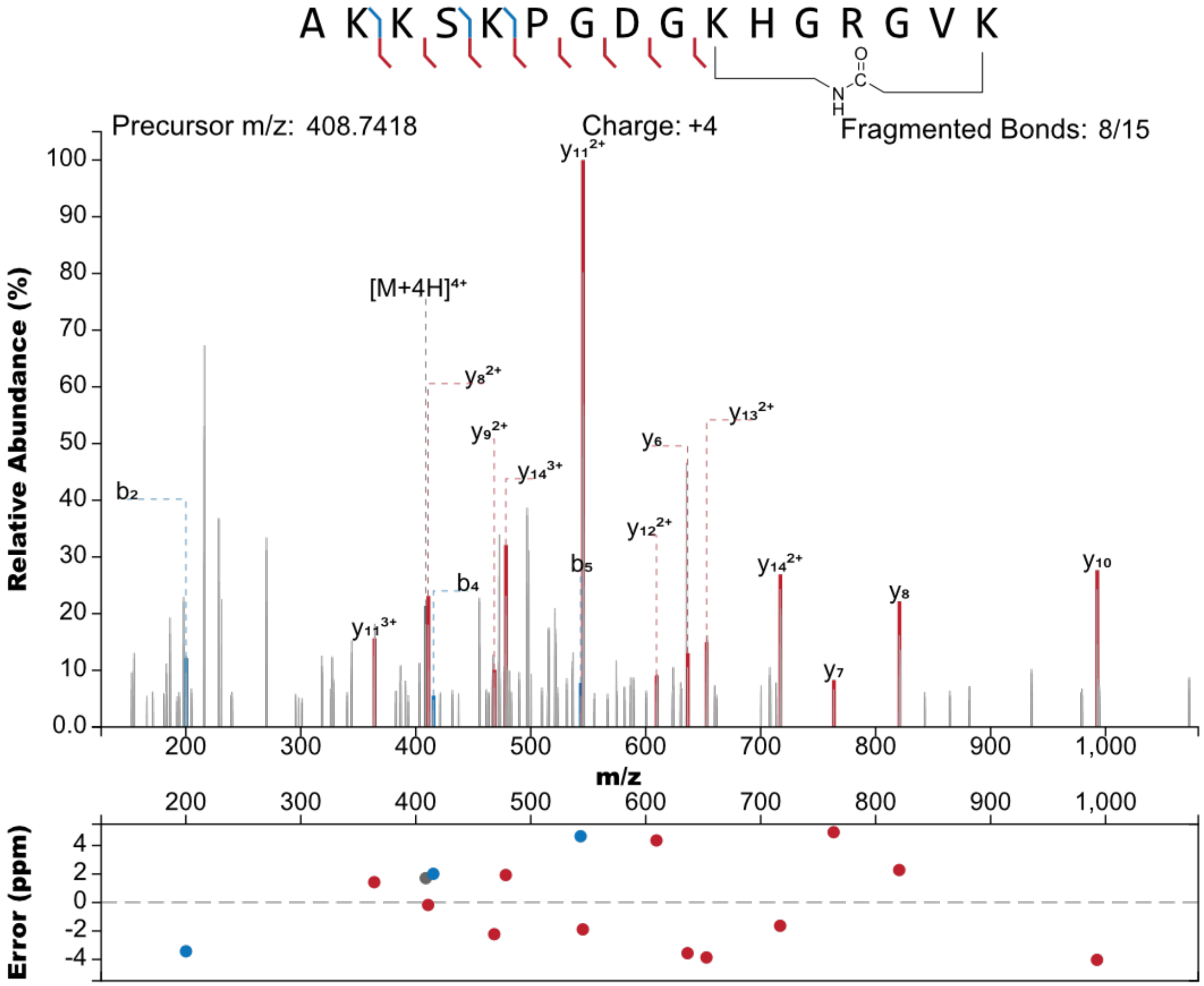


**Figure S25.** MS/MS spectra of byproduct C ($[M+4H]^{4+}$) produced from core peptide macrocyclization reaction catalyzed by GelP.

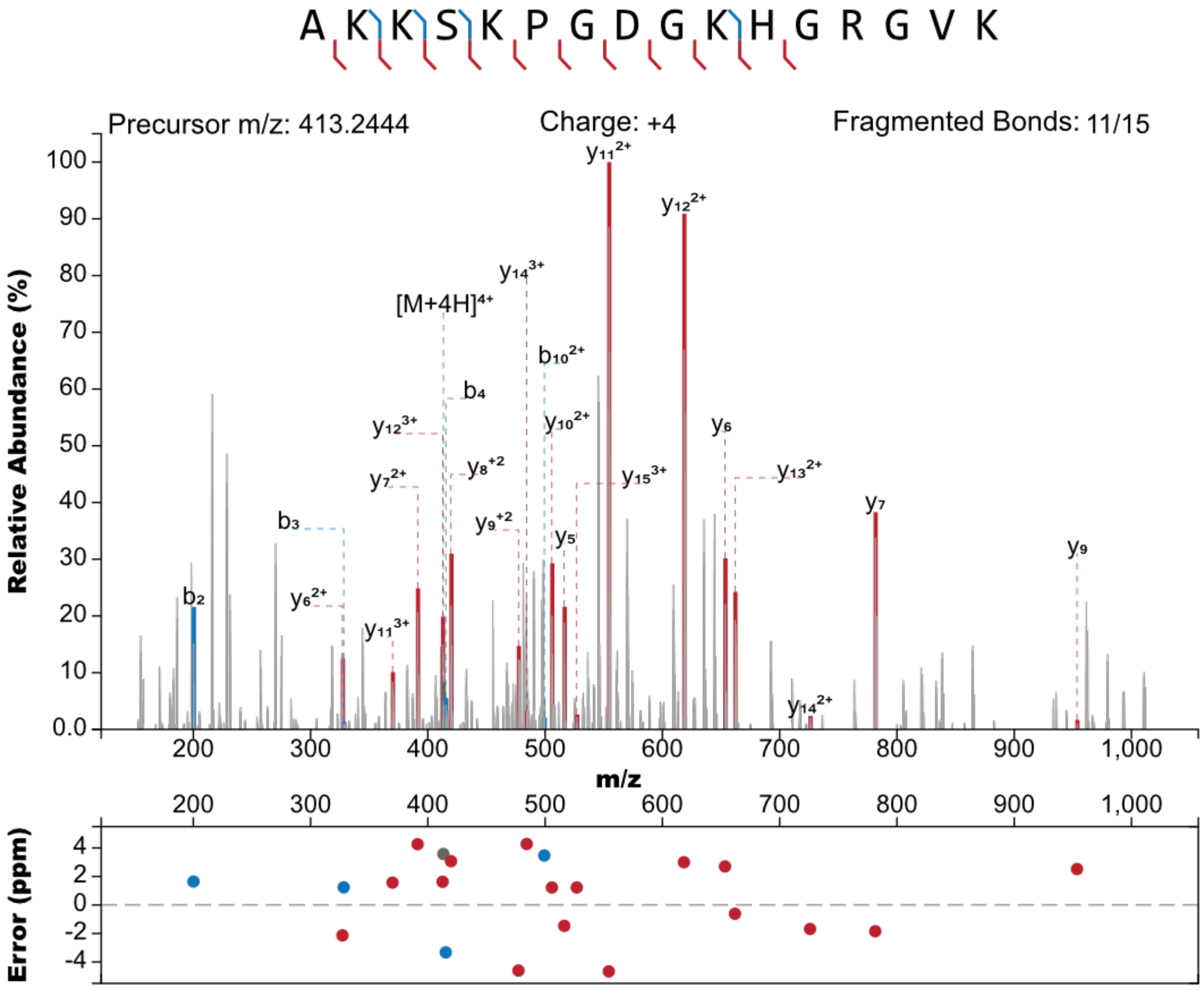


**Figure S26.** MS/MS spectra of byproduct D ($[M+4H]^{4+}$) produced from core peptide macrocyclization reaction catalyzed by GelP.

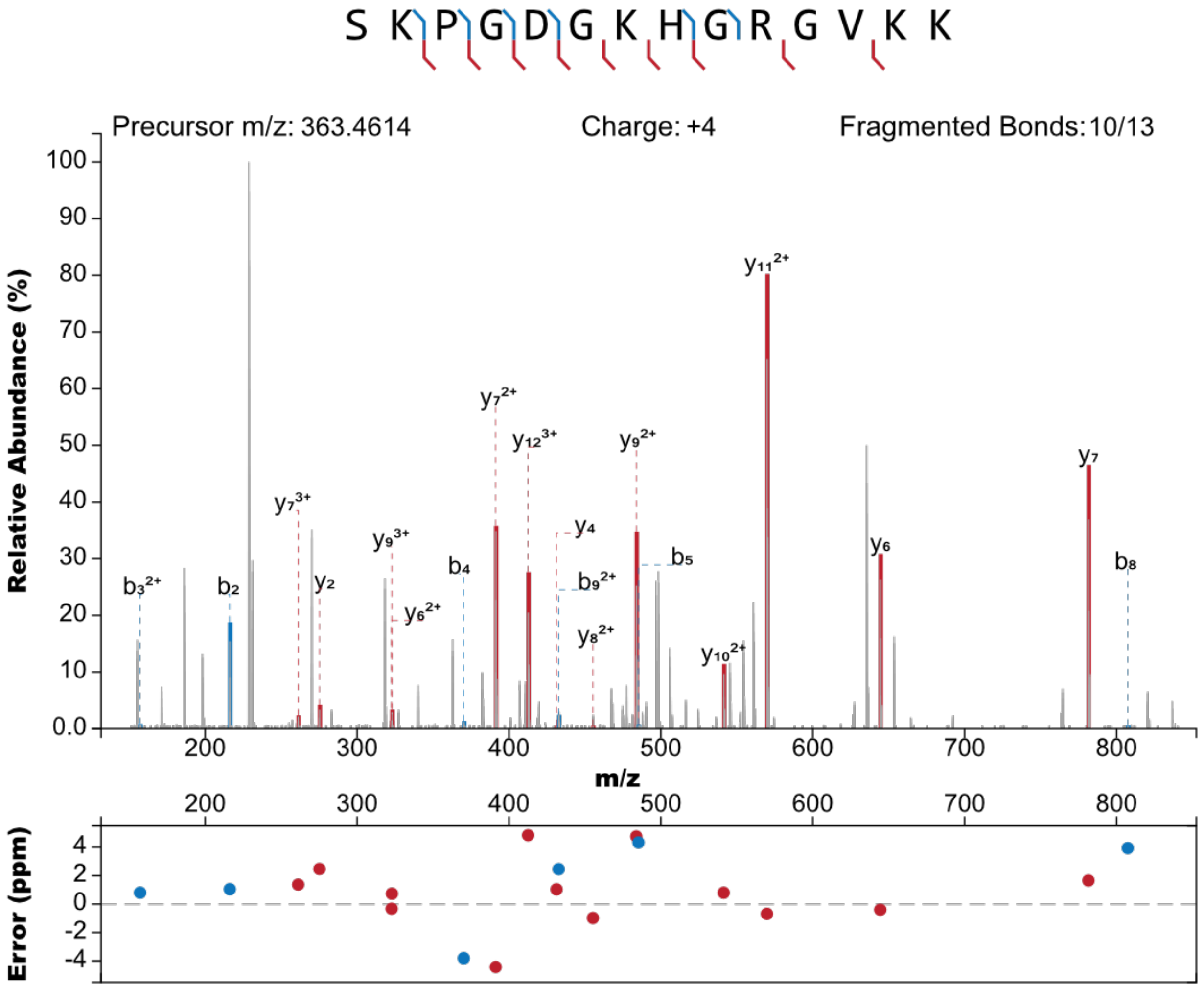


**Figure S27.** MS/MS spectra of byproduct E ($[M+4H]^{4+}$) produced from core peptide macrocyclization reaction catalyzed by GelP.

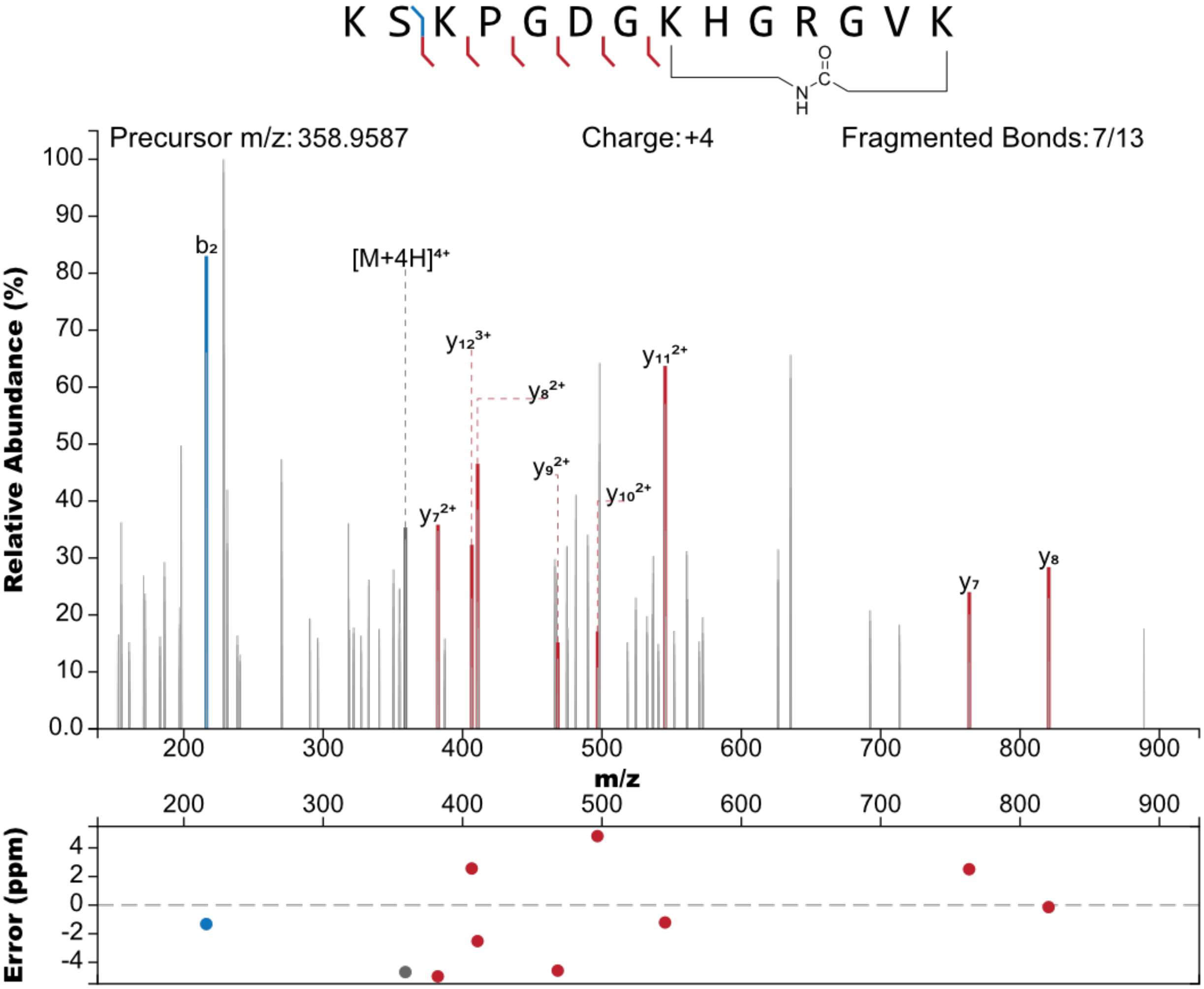


**Figure S28.** MS/MS spectra of byproduct F ($[M+4H]^{4+}$) produced from core peptide macrocyclization reaction catalyzed by GelP.

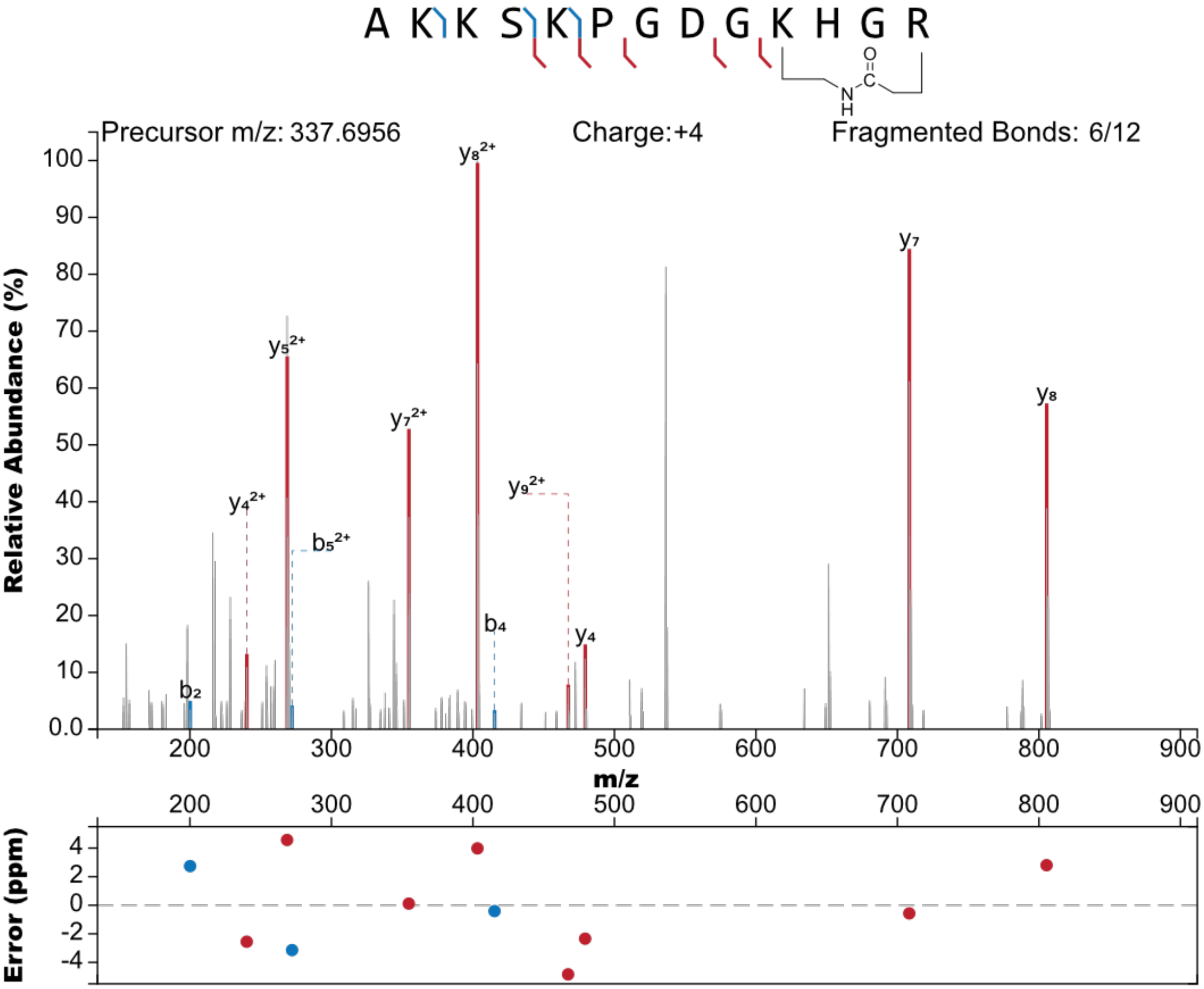



**Figure S29.** MS/MS spectra of byproduct G ($[M+4H]^{4+}$) produced from core peptide macrocyclization reaction catalyzed by GelP.

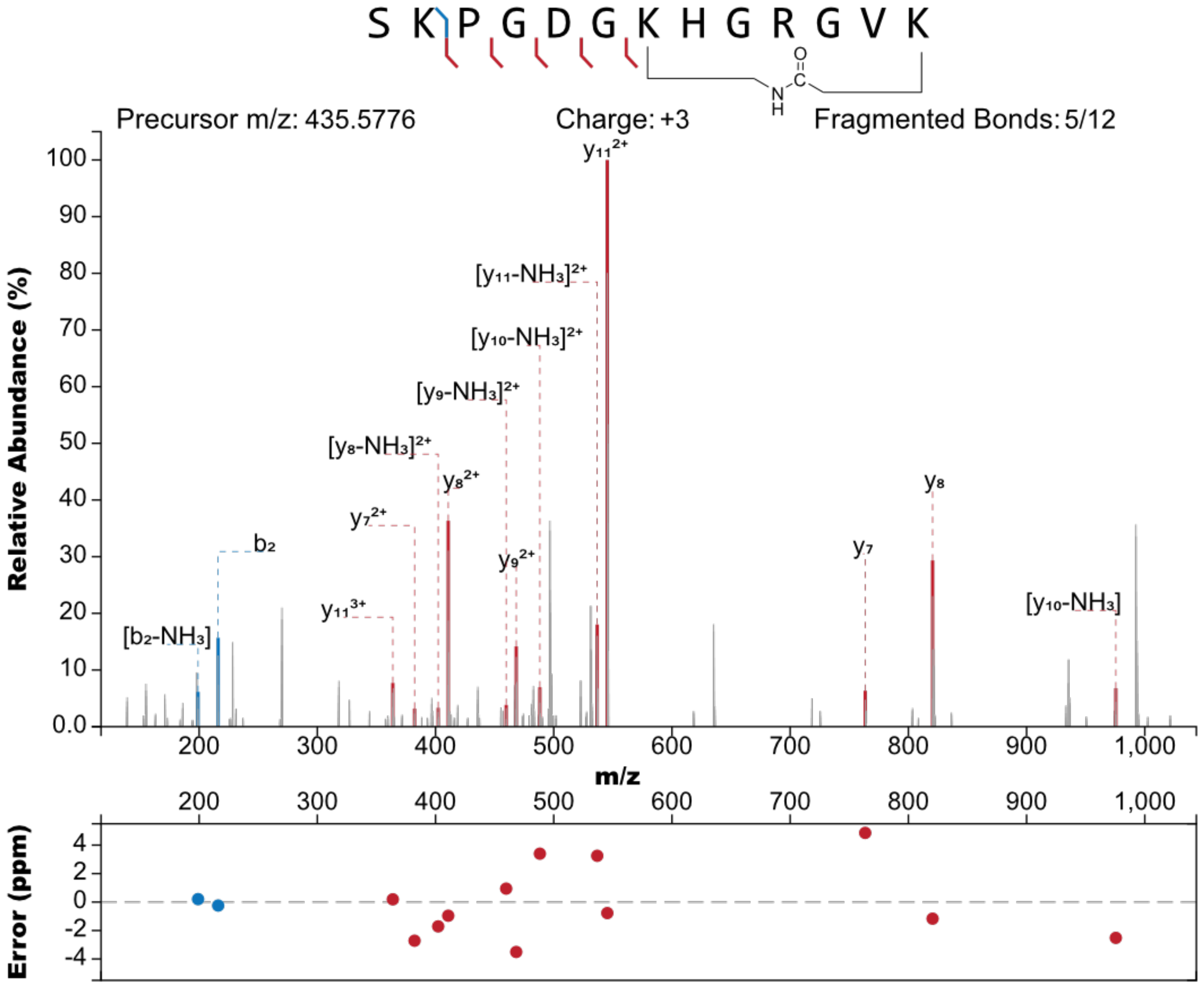



**Figure S30.** MS/MS spectra of byproduct H ($[M+3H]^{3+}$) produced from core peptide macrocyclization reaction catalyzed by GelP.

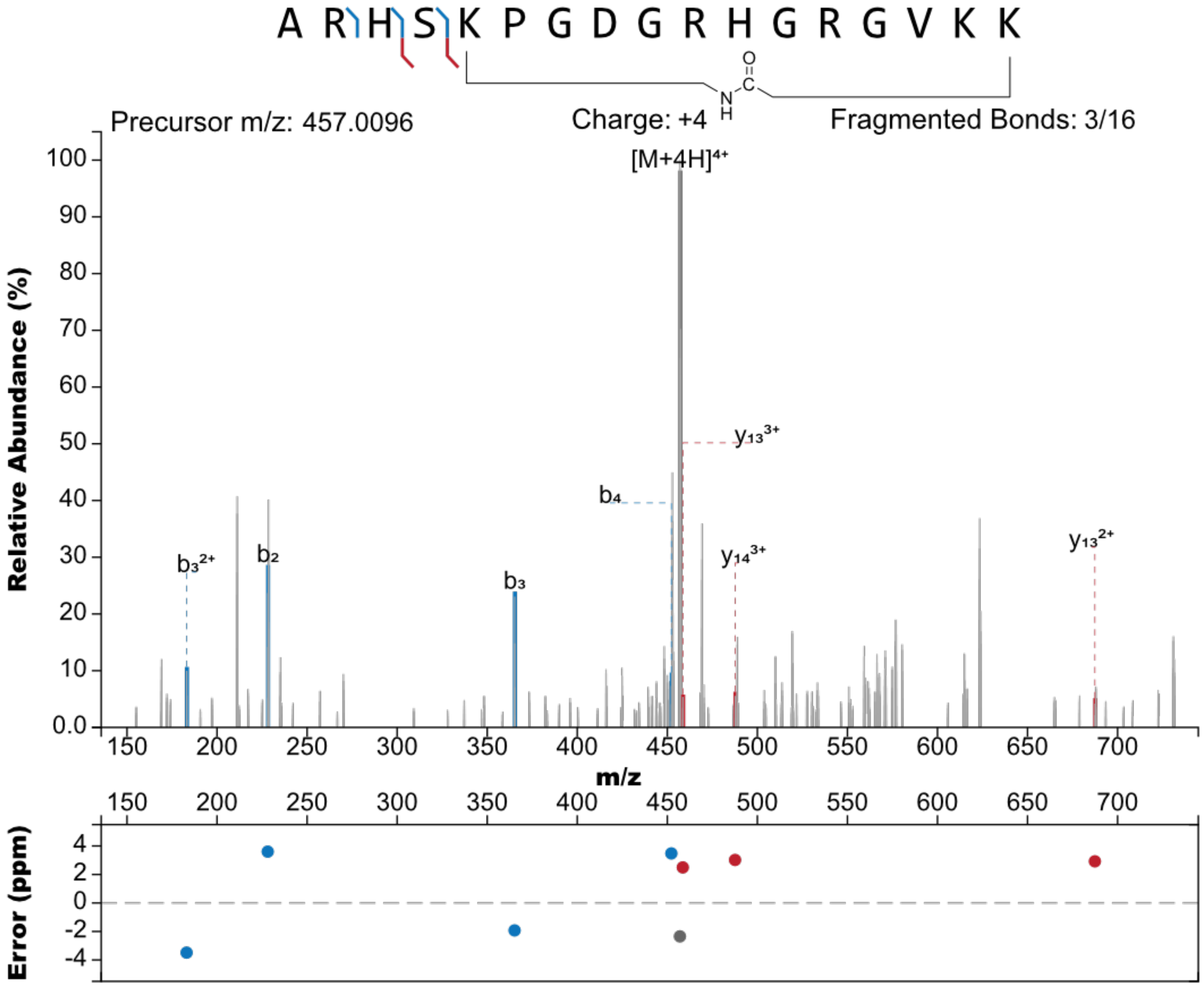


**Figure S31.** MS/MS spectra of product 1a ($[M+4H]^{4+}$) produced from peptide 1a macrocyclization reaction catalyzed by GelP.

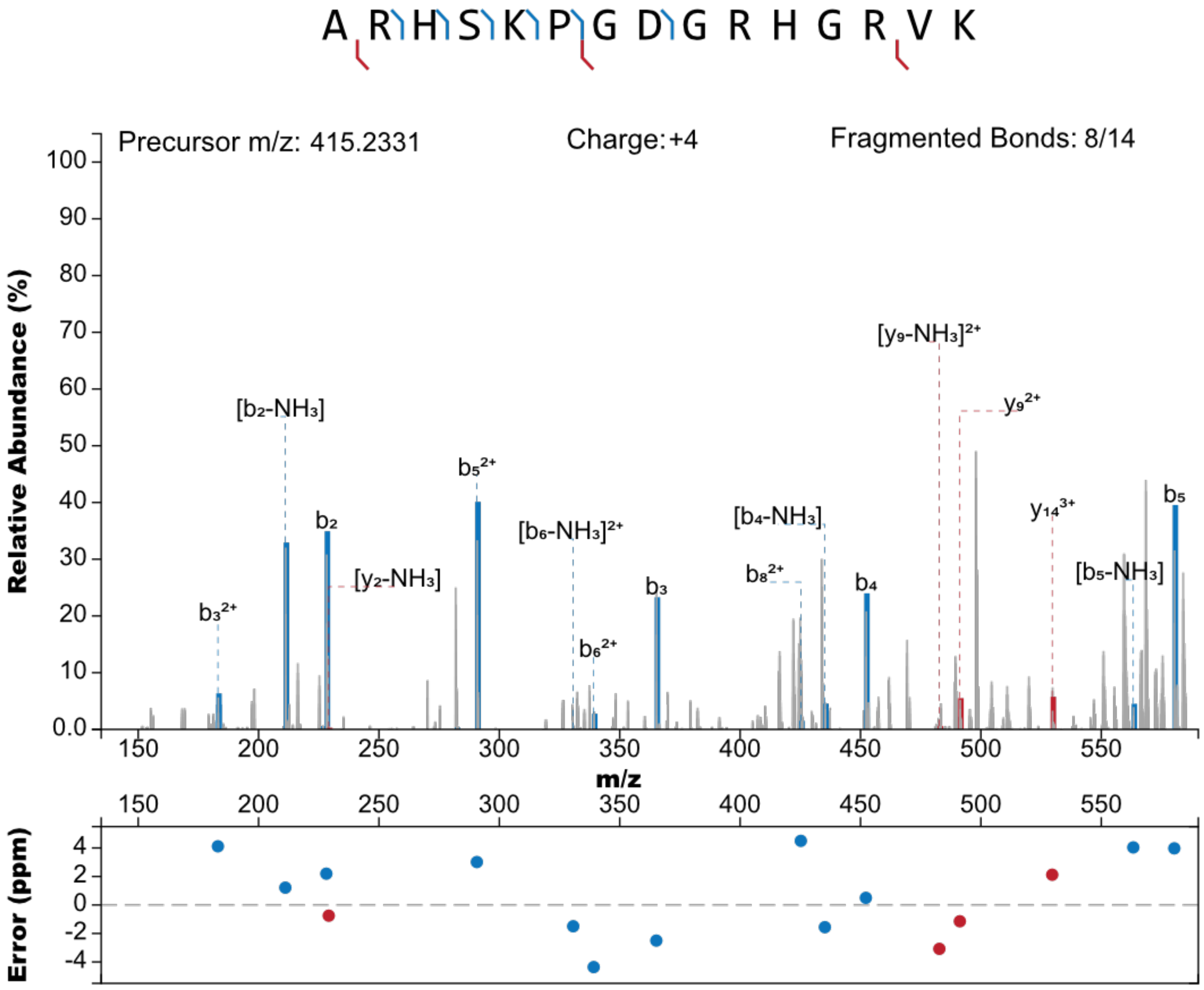


**Figure S32.** MS/MS spectra of byproduct ($[M+4H]^{4+}$) produced from peptide 1 macrocyclization reaction catalyzed by GelP.

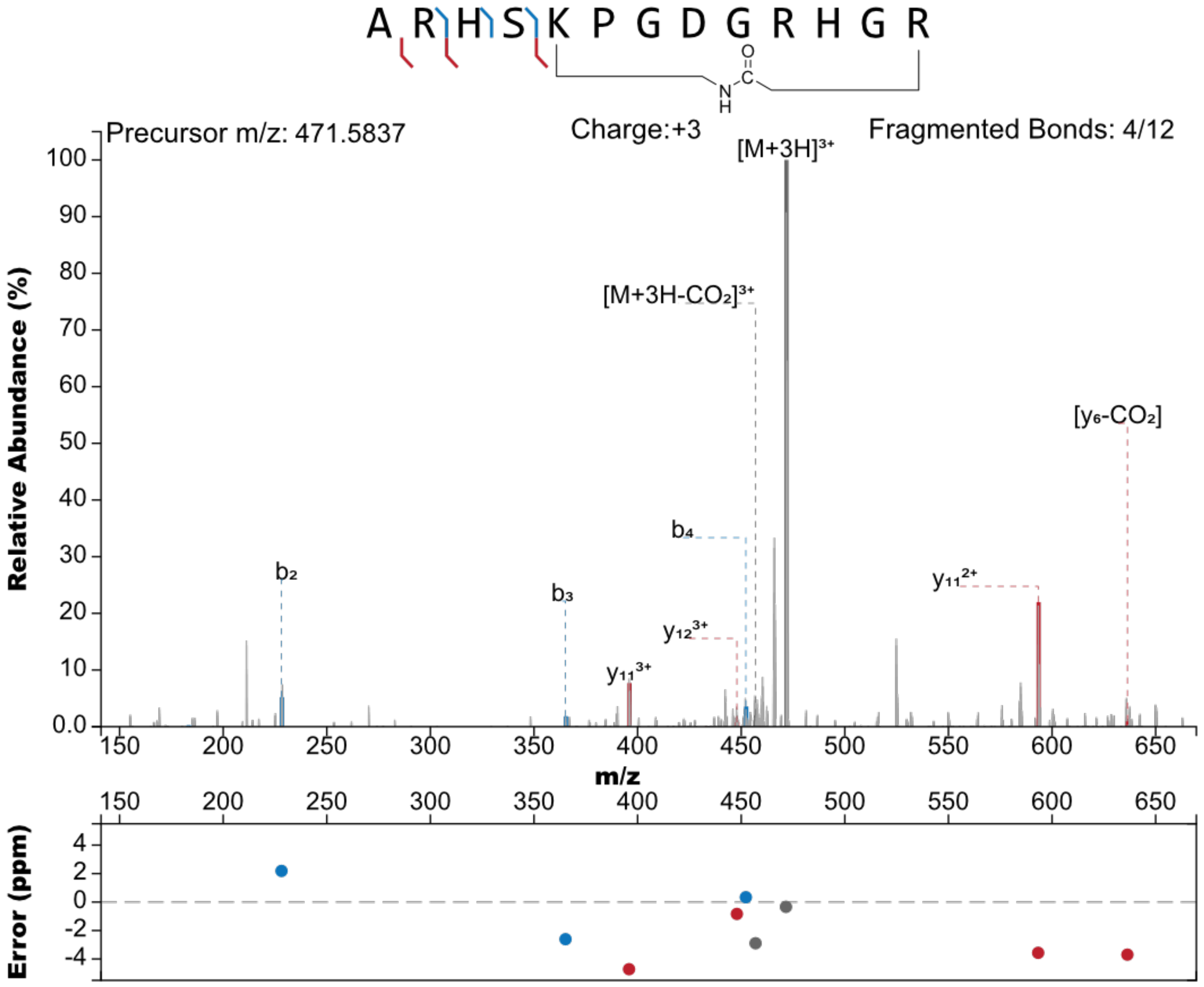


**Figure S33.** MS/MS spectra of byproduct ($[M+3H]^{3+}$) produced from peptide 1a macrocyclization reaction catalyzed by GelP.

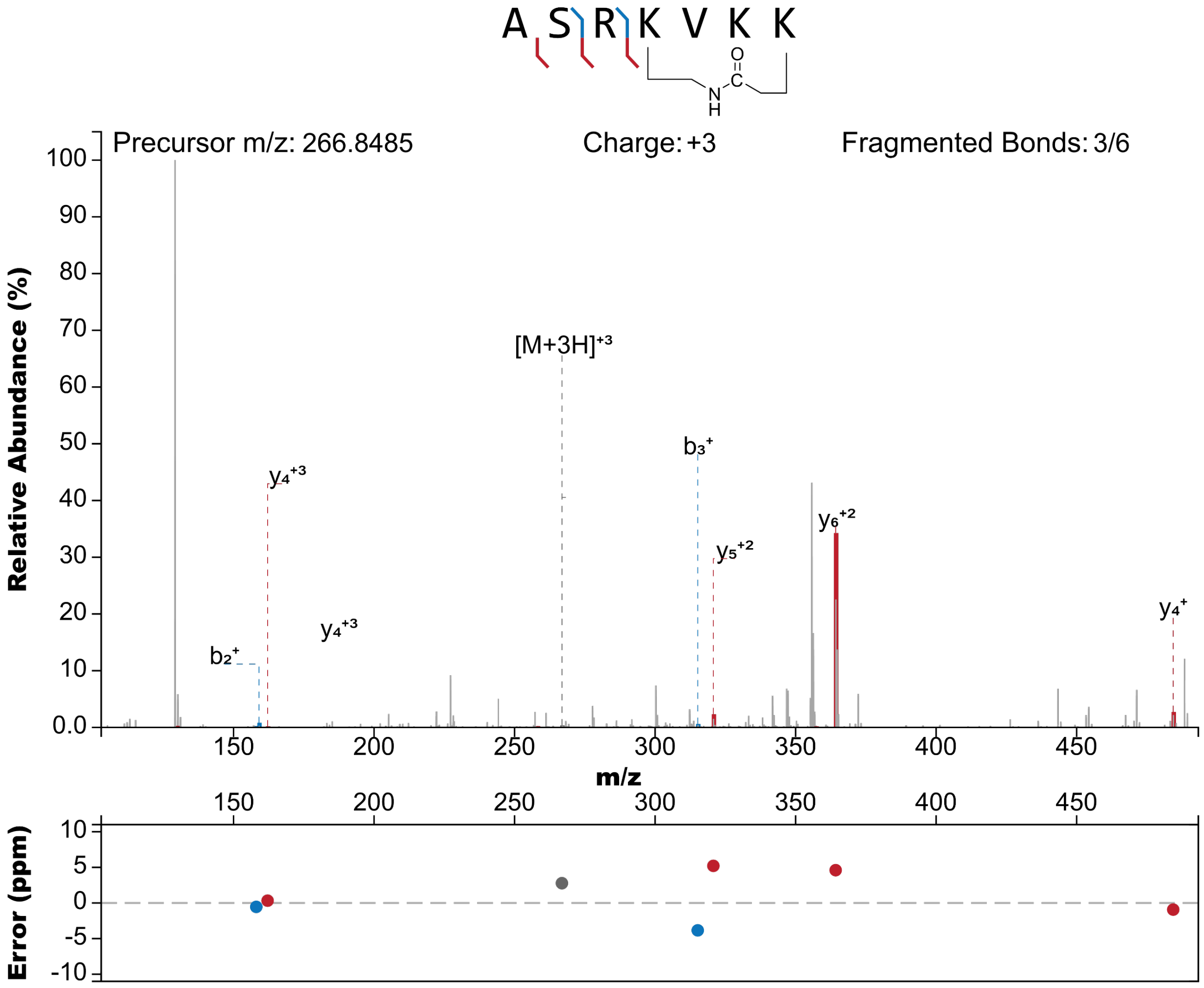


**Figure S34.** MS/MS spectra of product 1b ($[M+3H]^{3+}$) produced from peptide 1b macrocyclization reaction catalyzed by GelP.

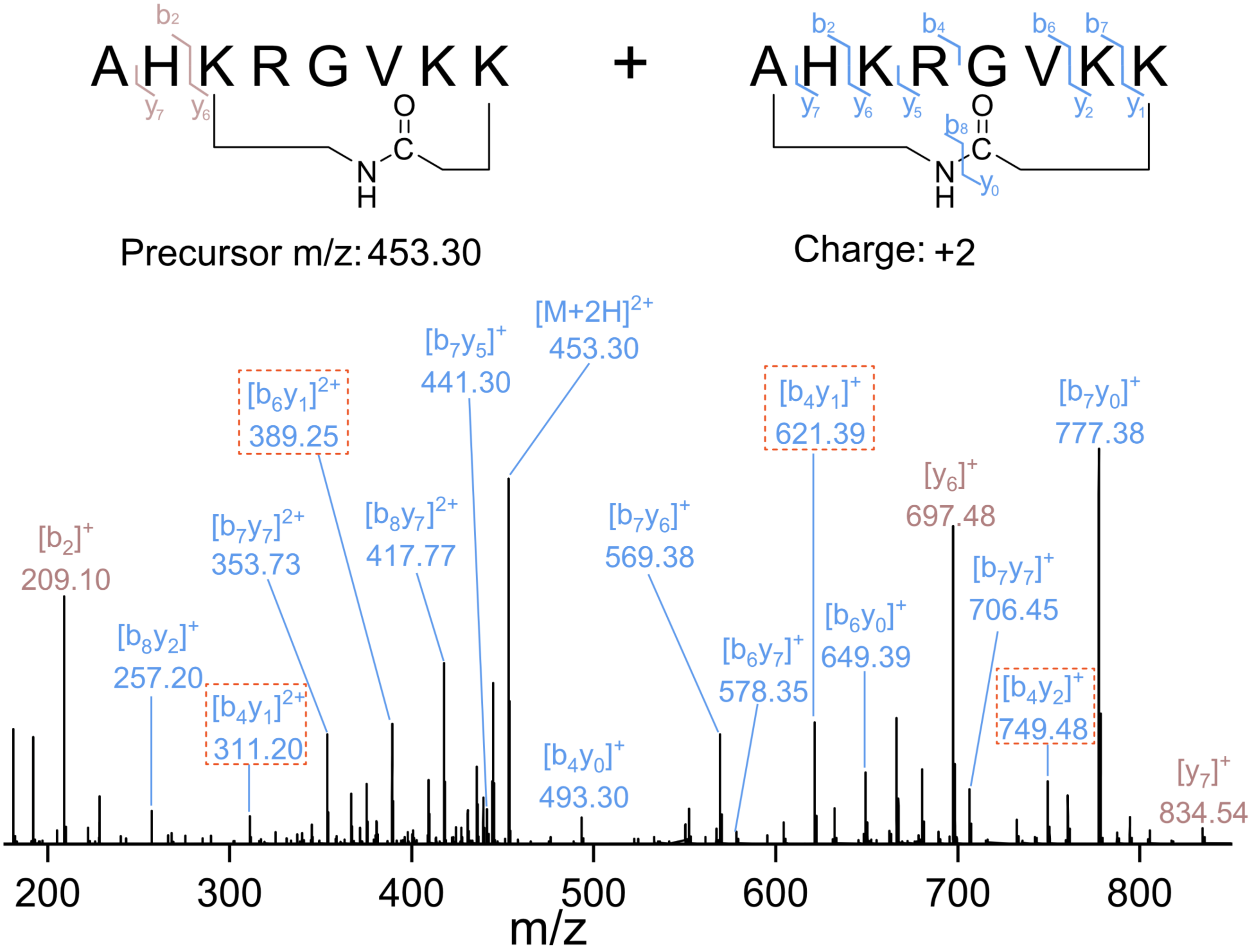


**Figure S35.** MS/MS spectra of product 1c ($[M+2H]^{2+}$) produced from peptide 1c macrocyclization reaction catalyzed by GelP. The fragment ions highlighted in rose red correspond to the side chain-to-tail cyclized product, whereas those highlighted in blue correspond to the head-to-tail cyclized product. The fragment ions highlighted by red dashed boxes represent characteristic double-cleavage products that provide evidence for the head-to-tail cyclized structure.

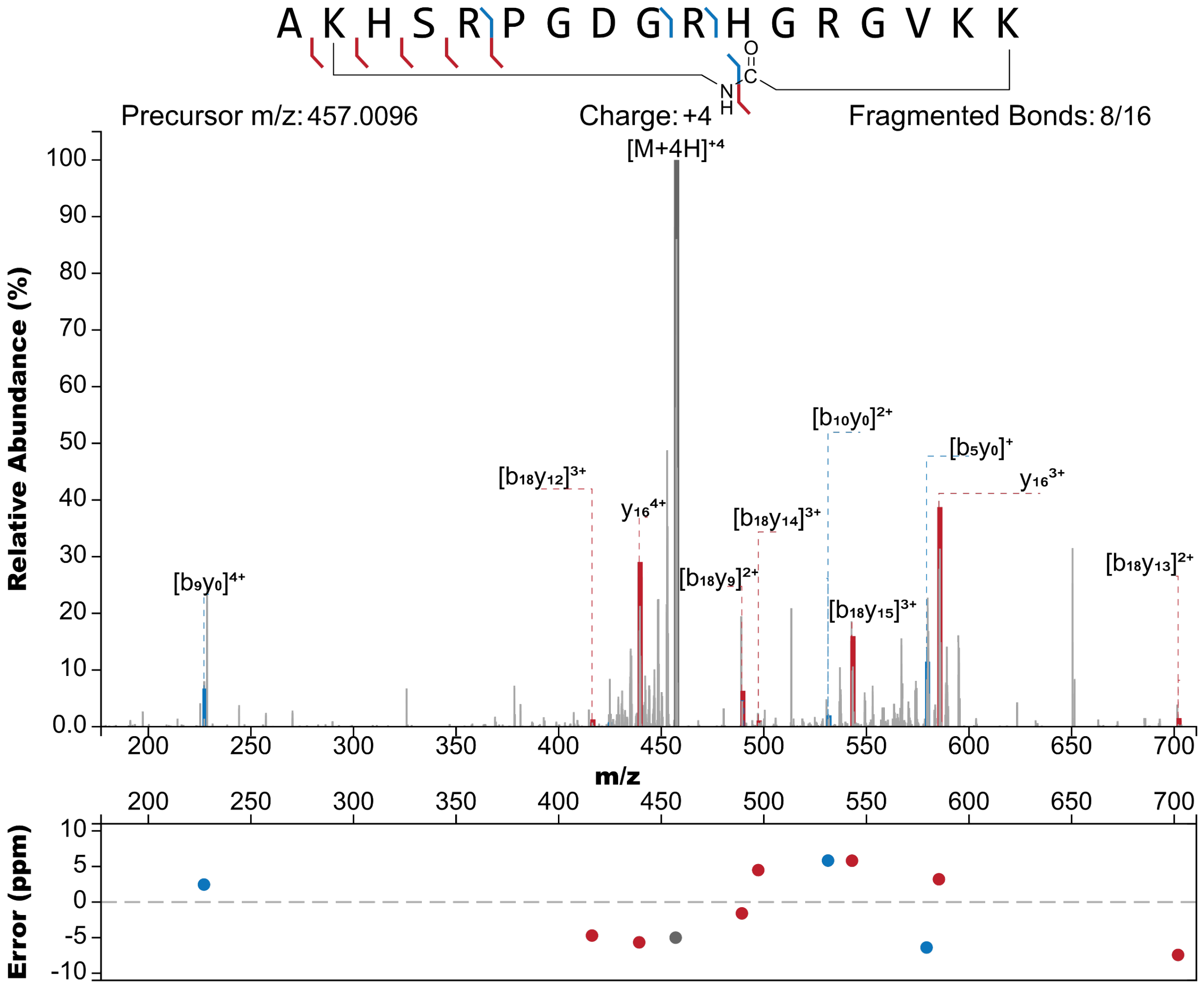


**Figure S36.** MS/MS spectra of product 1d ($[M+4H]^{4+}$) produced from peptide 1d macrocyclization reaction catalyzed by GelP.

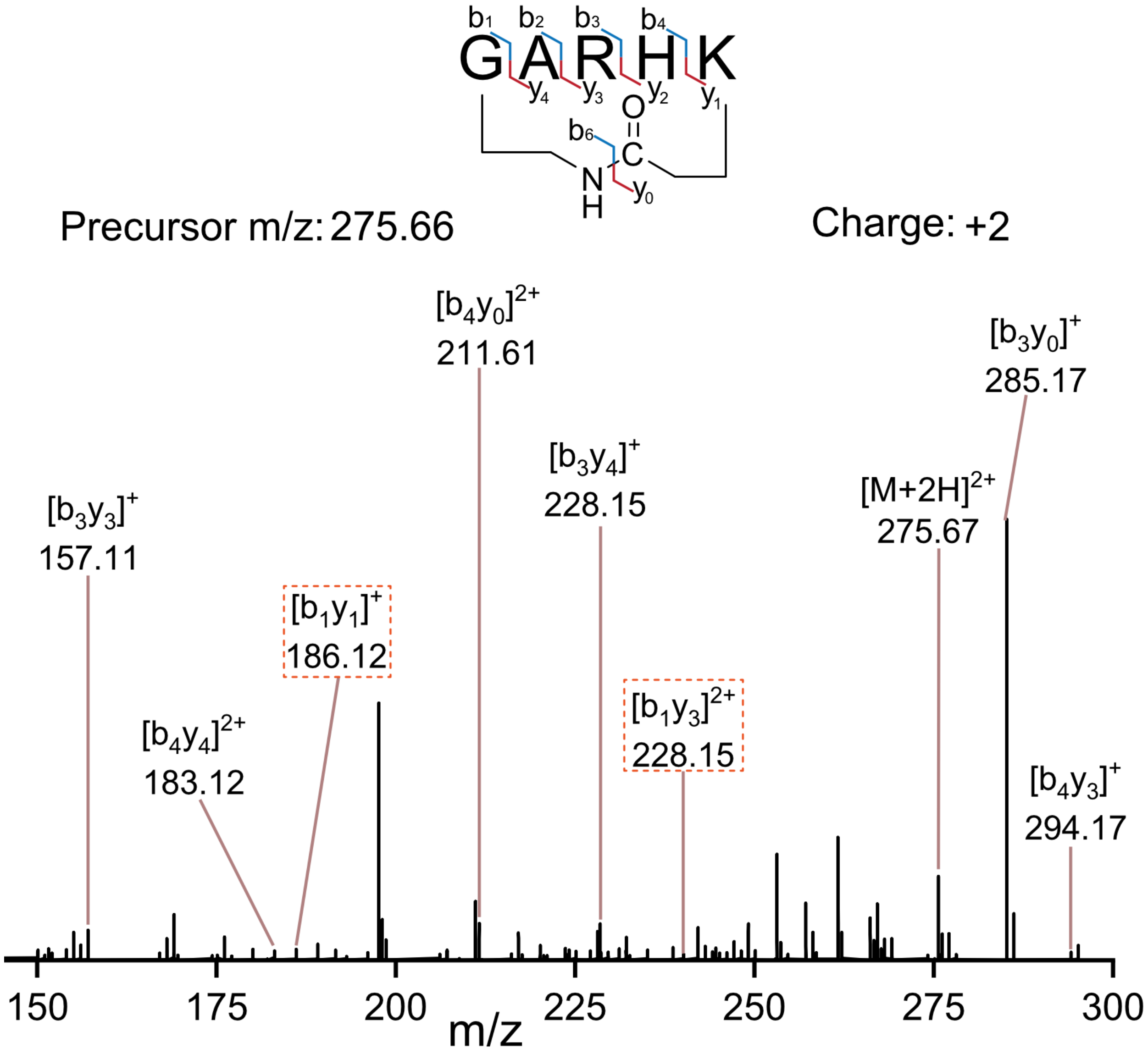



**Figure S37.** MS/MS spectra of product 2a ($[M+2H]^{2+}$) produced from peptide 2a macrocyclization reaction catalyzed by GelP. The fragment ions highlighted by red dashed boxes represent characteristic double-cleavage products that provide evidence for the head-to-tail cyclized structure.

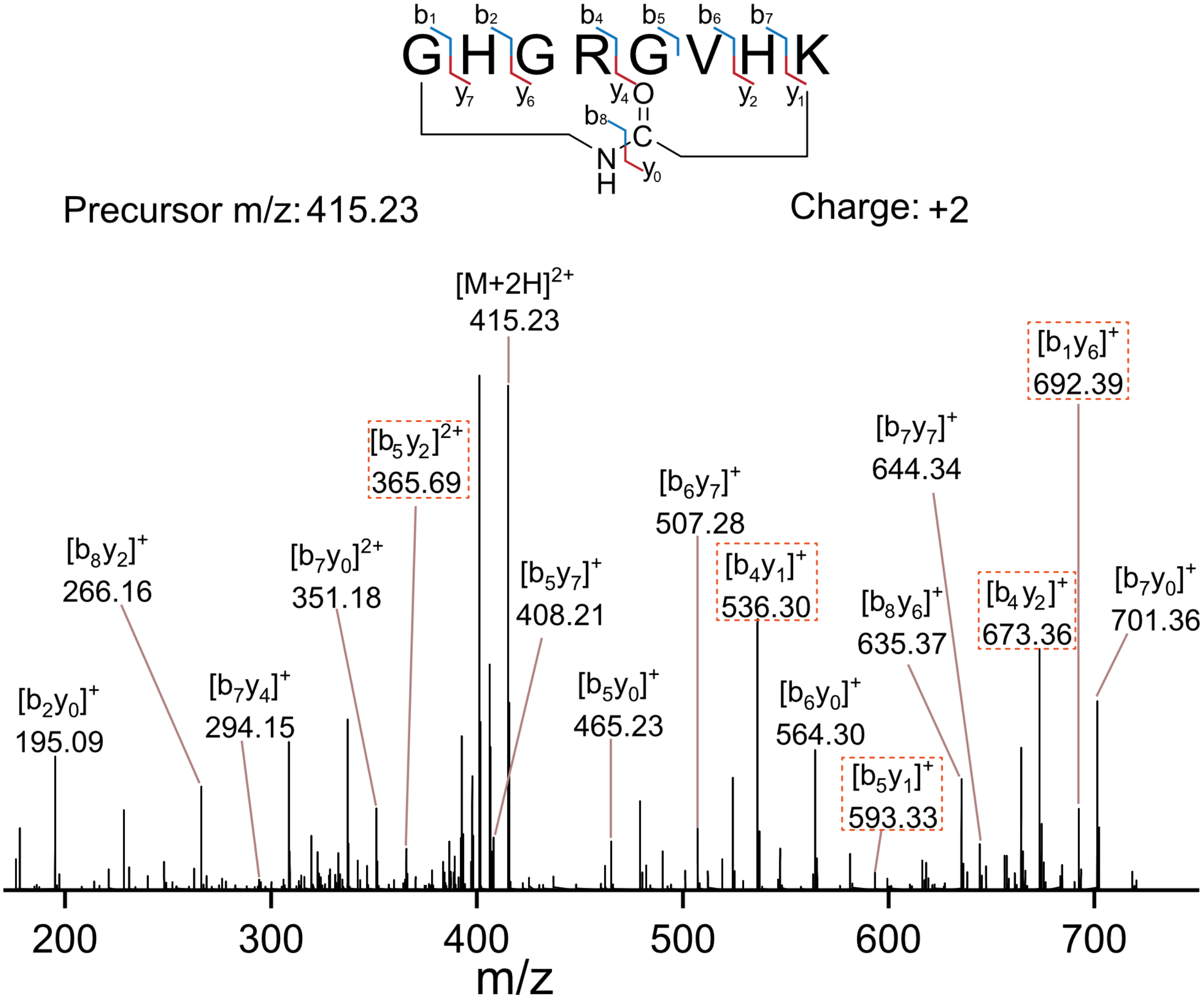



**Figure S38.** MS/MS spectra of product 2b ($[M+2H]^{2+}$) produced from peptide 2b macrocyclization reaction catalyzed by GelP. The fragment ions highlighted by red dashed boxes represent characteristic double-cleavage products that provide evidence for the head-to-tail cyclized structure.

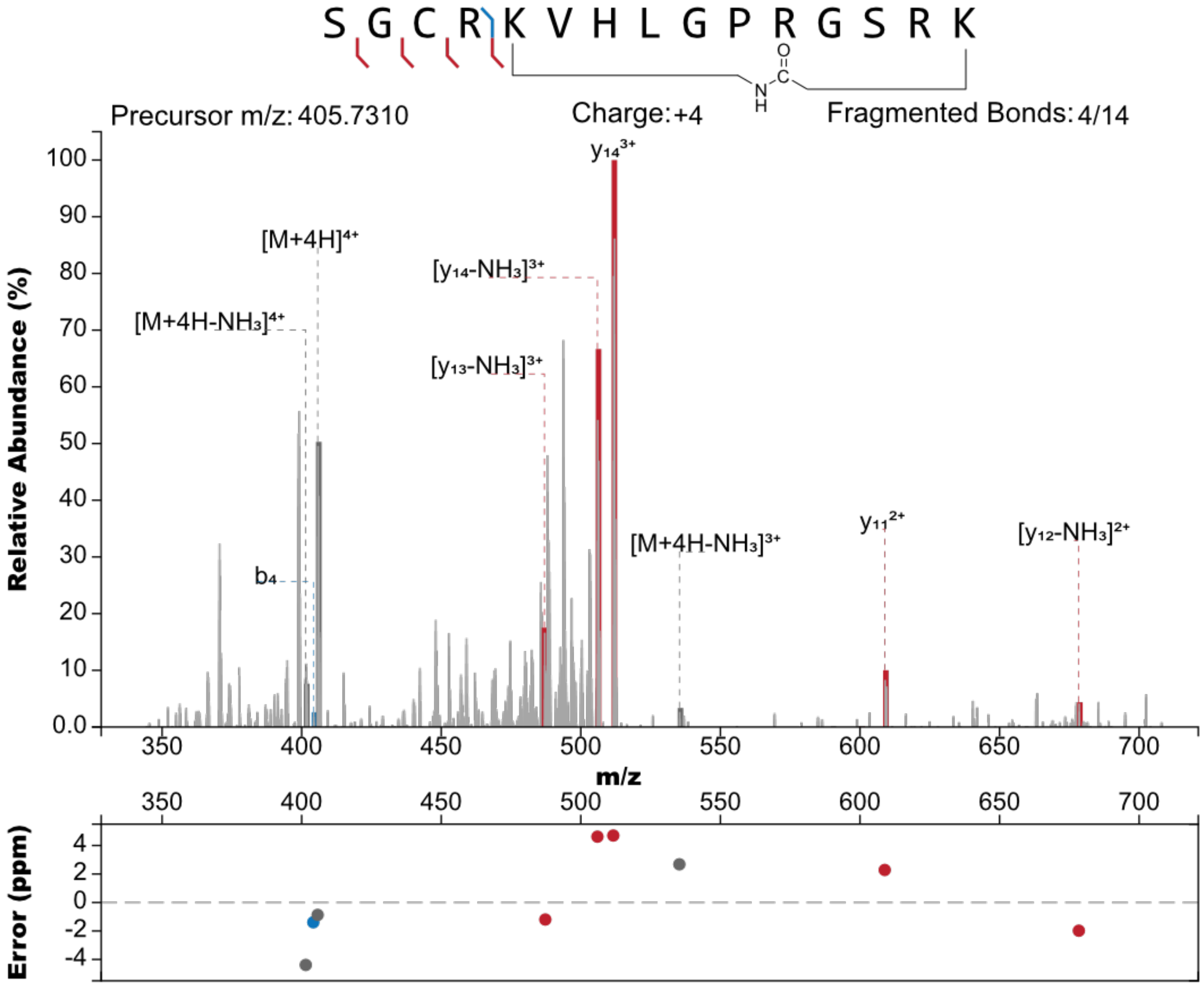



**Figure S39.** MS/MS spectra of product 3a ($[M+4H]^{4+}$) produced from peptide 3a macrocyclization reaction catalyzed by GelP.

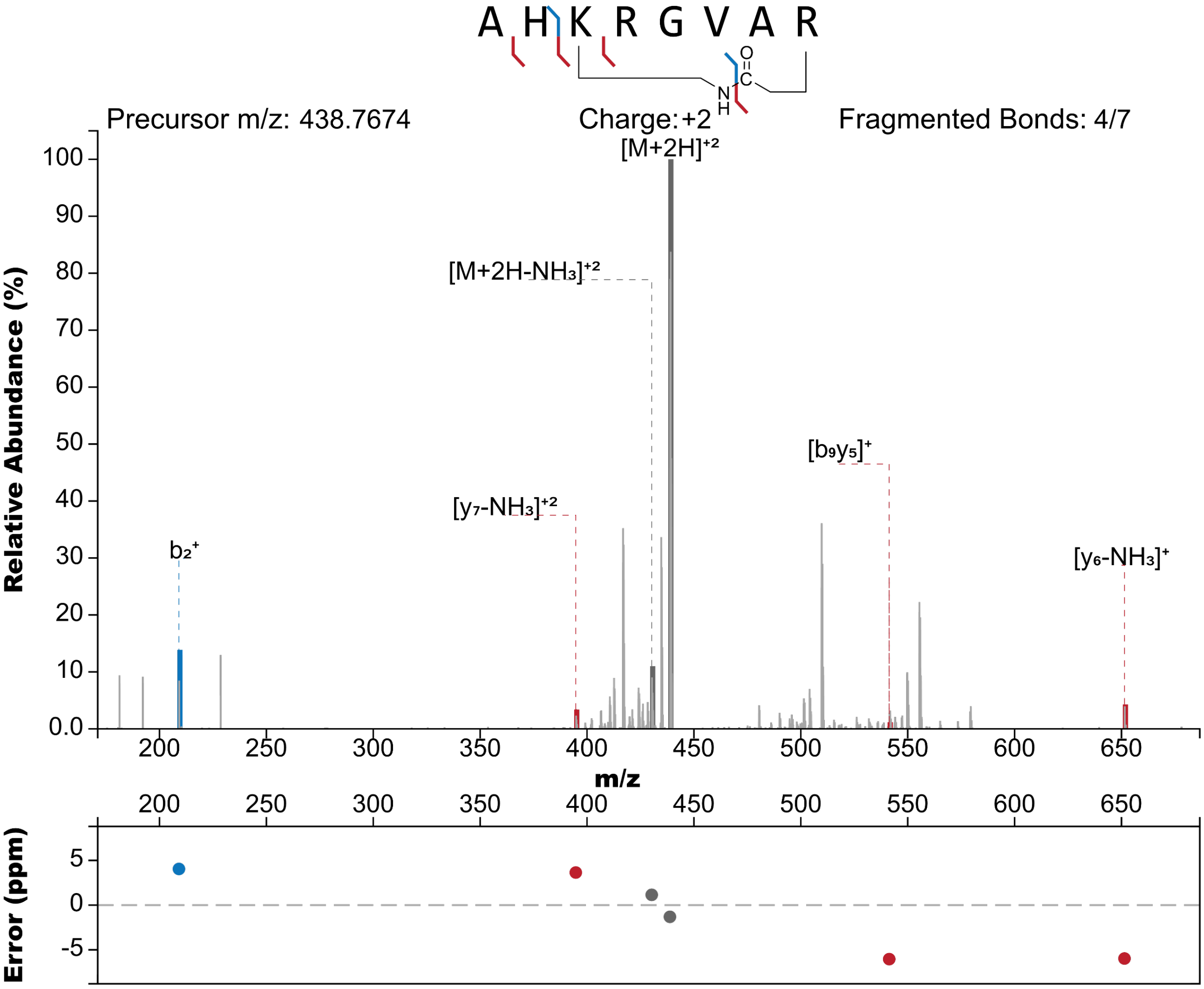


**Figure S40.** MS/MS spectra of product 3b ($[M+2H]^{2+}$) produced from peptide 3b macrocyclization reaction catalyzed by GelP.

**Table S6.** Observed and theoretical masses of m/z of substrate peptides and macrocyclic peptides. Masses and errors from mass spectra of Figure 7 in main text.

| Molecular ion | Theoretical Mass (Da) | Observed Mass (Da) | Mass error (ppm) |
| --- | --- | --- | --- |
| Core peptide | | | |
| $[M+2H]^{2+}$ | 918.03979 | 918.03851 | -1.4 |
| $[M+3H]^{3+}$ | 612.36230 | 612.36121 | -1.8 |
| $[M+4H]^{4+}$ | 459.52356 | 459.52286 | -1.5 |
| $[M+5H]^{5+}$ | 367.82027 | 367.81982 | -1.2 |
| Product A | | | |
| $[M+2H]^{2+}$ | 880.52374 | 880.52301 | -0.8 |
| $[M+3H]^{3+}$ | 587.35158 | 587.35095 | -1.1 |
| $[M+4H]^{4+}$ | 440.76551 | 440.76511 | -0.9 |
| $[M+5H]^{5+}$ | 352.81386 | 352.81366 | -0.6 |
| Peptide 1a | | | |
| $[M+2H]^{2+}$ | 950.52787 | 950.53162 | 3.9 |
| $[M+3H]^{3+}$ | 634.02101 | 634.02344 | 3.8 |
| $[M+4H]^{4+}$ | 475.76758 | 475.76941 | 3.8 |
| $[M+5H]^{5+}$ | 380.81556 | 380.81717 | 4.2 |
| $[M+6H]^{6+}$ | 317.51414 | 317.51550 | 4.3 |
| Product 1a | | | |
| $[M+2H]^{2+}$ | 913.01186 | 913.01556 | 4.1 |
| $[M+3H]^{3+}$ | 609.01033 | 609.01282 | 4.1 |
| $[M+4H]^{4+}$ | 457.00957 | 457.01151 | 4.2 |
| $[M+5H]^{5+}$ | 365.80911 | 365.81073 | 4.4 |
| Peptide 3a | | | |
| $[M+2H]^{2+}$ | 847.97081 | 847.97070 | -0.1 |
| $[M+3H]^{3+}$ | 565.64963 | 565.64948 | -0.3 |
| $[M+4H]^{4+}$ | 424.48905 | 424.48907 | 0.04 |
| $[M+5H]^{5+}$ | 339.79269 | 339.79282 | 0.4 |
| Product 3a | | | |
| $[M+2H]^{2+}$ | 810.45480 | 810.45551 | 0.9 |
| $[M+3H]^{3+}$ | 540.63896 | 540.63947 | 0.9 |
| $[M+4H]^{4+}$ | 405.73104 | 405.73148 | 1.1 |
| $[M+5H]^{5+}$ | 324.78629 | 324.78674 | 1.4 |

**Table S7.** MS2 of product 1c from peptide 1c macrocyclization

| Fragment | Theoretical Mass (Da) | Observed Mass (Da) | Mass error (ppm) |
| --- | --- | --- | --- |
| $[M+2H]^{2+}$ | 453.29327 | 453.29247 | -1.8 |
| $b_2$ | 209.10335 | 209.10280 | -2.6 |
| $y_6$ | 697.48320 | 697.48216 | -1.5 |
| $y_7$ | 834.54211 | 834.53872 | -4.1 |
| $[b_6y_0]^{+}$ | 649.38930 | 649.38818 | -1.7 |
| $[b_7y_0]^{+}$ | 777.48426 | 777.48236 | -2.4 |
| $[b_4y_0]^{+}$ | 493.29942 | 493.29822 | -2.4 |
| $[b_6y_7]^{+}$ | 578.35218 | 578.35104 | -2.0 |
| $[b_7y_7]^{+}$ | 706.44715 | 706.44540 | -2.5 |
| $[b_7y_6]^{+}$ | 569.38823 | 569.38656 | -2.9 |
| $[b_7y_5]^{+}$ | 441.29327 | 441.29269 | -1.3 |
| $[b_8y_2]^{+}$ | 257.19725 | 257.19697 | -1.1 |
| $[b_4y_2]^{+}$ | 749.48935 | 749.48725 | -2.8 |
| $[b_4y_1]^{+}$ | 621.39438 | 621.39319 | -1.9 |
| $[b_4y_1]^{2+}$ | 311.20085 | 311.20022 | -2.0 |
| $[b_4y_2]^{2+}$ | 339.71158 | 339.71053 | -3.1 |
| $[b_6y_1]^{2+}$ | 389.24579 | 389.24487 | -2.4 |
| $[b_7y_7]^{2+}$ | 353.72723 | 353.72639 | -2.4 |
| $[b_8y_7]^{2+}$ | 417.77472 | 417.77372 | -2.4 |

**Table S8.** MS2 of product 2a from peptide 2a macrocyclization

| Fragment | Theoretical Mass (Da) | Observed Mass (Da) | Mass error (ppm) |
| --- | --- | --- | --- |
| $[M+2H]^{2+}$ | 275.66410 | 275.66385 | -0.9 |
| $[b_3y_0]^{+}$ | 285.16701 | 285.16655 | -1.6 |
| $[b_1y_1]^{+}$ | 186.12375 | 186.12326 | -2.6 |
| $[b_3y_3]^{+}$ | 157.10843 | 157.10821 | -1.4 |
| $[b_4y_3]^{+}$ | 294.16734 | 294.16621 | -3.8 |
| $[b_3y_4]^{+}$ | 228.14555 | 228.14500 | -2.4 |
| $[b_4y_0]^{2+}$ | 211.61662 | 211.61618 | -2.1 |
| $[b_1y_3]^{2+}$ | 240.14555 | 240.14635 | 3.3 |
| $[b_4y_4]^{2+}$ | 183.10589 | 183.10550 | -2.1 |

**Table S9.** MS2 of product 2b from peptide 2b macrocyclization

| Fragment | Theoretical Mass (Da) | Observed Mass (Da) | Mass error (ppm) |
| --- | --- | --- | --- |
| $[M+2H]^{2+}$ | 415.23067 | 415.23043 | -0.6 |
| $[b_2y_0]^+$ | 195.08770 | 195.08762 | -0.4 |
| $[b_5y_0]^+$ | 465.23173 | 465.23151 | -0.5 |
| $[b_6y_0]^+$ | 564.30015 | 564.29932 | -1.5 |
| $[b_7y_0]^+$ | 701.35906 | 701.35822 | -1.2 |
| $[b_6y_7]^+$ | 408.21027 | 408.21037 | 0.2 |
| $[b_7y_6]^+$ | 507.27868 | 507.27842 | -0.5 |
| $[b_7y_7]^+$ | 644.33760 | 644.33647 | -1.8 |
| $[b_8y_6]^+$ | 635.37365 | 635.37348 | -0.3 |
| $[b_1y_6]^+$ | 692.39511 | 692.39319 | -2.8 |
| $[b_7y_4]^+$ | 294.15611 | 294.15487 | -4.2 |
| $[b_8y_2]^+$ | 266.16120 | 266.16123 | 0.1 |
| $[b_4y_2]^+$ | 673.36415 | 673.36316 | -1.5 |
| $[b_4y_1]^+$ | 536.30523 | 536.30480 | -0.8 |
| $[b_5y_1]^+$ | 593.32670 | 593.32756 | 1.4 |
| $[b_7y_0]^{2+}$ | 351.18319 | 351.18286 | -0.9 |
| $[b_5y_2]^{2+}$ | 365.69647 | 365.69635 | -0.3 |

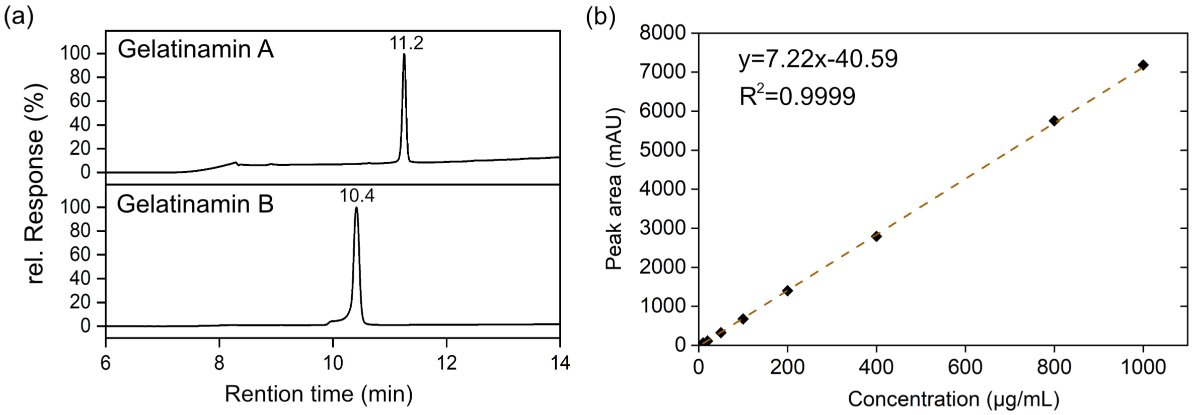



**Figure S41.** (a) UHPLC-DAD (210 nm) chromatograms of standard compounds of gelatinamin A, gelatinamin B. (b) Standard curve of gelatinamin A obtained by UHPLC-DAD (210 nm).
